# Cell knowledge curation via agent swarms

**DOI:** 10.64898/2026.12.11.773372

**Authors:** Matteo Silvestri, Luigi Sigillo, Francesco Tabaro, Vittorio Perera, Gabriele Tolomei, Julio Saez-Rodriguez, Aurelien Dugourd, Fabio Petroni

## Abstract

Knowledge of how molecules interact within cells is scattered across the scientific literature. Molecular interaction networks aggregate this knowledge into coherent maps of how cells work. Analyses of omics data use them as prior knowledge, for example to infer which signal a cell received or the activity of transcription factors. Expert curators build these networks offline, which leads to three limitations: the networks draw on a small part of the literature, about 2% of the papers that mention at least two human proteins; new findings reach them about three years after publication; and their schema is fixed in advance and may not suit a given analysis. Here we introduce RAGNO (Retrieval Augmented Generation of Networks On-demand), a long-horizon AI agent that builds bespoke networks from literature, and show that a swarm of RAGNOs guided by fine-grained instructions can collectively curate molecular interaction networks on demand. Such a network takes the form that its instruction specifies and is built by searching the literature as it stands on the day of the request. On three established benchmarks, in which only the network changes, networks generated by RAGNO equal or outperform the resources they replace. With its signaling pathways, the ligand that stimulated a cell is identified from gene expression significantly more accurately than with a meta-database of curated resources. RAGNO regulons, the target genes of each transcription factor, perform on par with the best existing collection at identifying which factor was perturbed. The RAGNO network of kinase interactions in EGF signaling recovers up to three times as many experimentally supported interactions as existing resources. On expert-curated pathways, RAGNO recovers more of the curated interactions than any other system that we tested. Nothing in RAGNO is specific to these benchmarks, and a different task needs only a different instruction. This paper opens the way toward the generation of any on-demand literature-curated resource.

## 1 Introduction

Molecular interaction networks (MINs) record which molecule acts on which, how, and on what published evidence. Used as prior knowledge, they turn omics measurements, which report what changed, into hypotheses about the mechanism behind the change [1]. MINs come in several kinds, each suited to a different analysis. Signaling pathways trace how a stimulus propagates from receptors to transcription factors (TFs) [2–4], and link a transcriptional response to the signal behind it [5–7]. Regulons list the genes that each TF controls [8], and turn gene expression into TF activities [8–10]. Kinase–substrate networks assign phosphorylation sites to the kinases that modify them [11], and turn phosphoproteomic data into kinase activities [12]. Each of these analyses can find only what its network contains, and in tasks of TF activity and of signaling inference the choice of network affects the result more than the method or the data do [13, 14]. Yet kinase–substrate networks, for example, assign a kinase to fewer than 5% of known phosphorylation sites [15].

Most MINs come from expert curation. Curators read papers, weigh the evidence and record each interaction in a predefined schema [16]. Their annotations form primary resources such as SIGNOR [2], Reactome [4] and KEGG [3]. Integrative resources such as OmniPath [17] and Pathway Commons [18] then combine many of them into a single network. Expert curation gives biology a reliable reference, but it is done offline, before any analysis is known, and this imposes three limits. First, curation reaches only a small part of the literature (Section 2.1). The literature grows by about 4% a year [19], while curation teams remain small [20]. Second, new findings reach these resources late. For OmniPath and Pathway Commons, the median delay is about three years (Section 2.1). This delay matters, because outdated annotations change the conclusions drawn from data [21]. Third, the form of the network is fixed in advance. An analysis that needs a network among kinases, rather than a pathway from receptors to TFs, must wait for a resource in that form [14]. Automation has made curation faster without removing these limits. Machine-reading systems assemble mechanisms from text at corpus scale [22–24], and language models now extract structured facts and assist curators [2, 25–27]. Yet these tools still precompute a resource in a fixed schema, and curated resources still pass each annotation through an expert [28].

All three limits arise because a network is built before anyone knows which analysis it will serve. Retrieval-augmented generation (RAG) makes the reverse order possible, in which the analysis is defined first and the literature is then read for it. In RAG, a large language model (LLM) conditions its output on documents retrieved for a given request [29]. A single retrieval reaches only a few papers, but when the model decides over several rounds what to retrieve next, RAG reaches deep into the scientific literature and sustains long tasks [30–33]. Retrieval is necessary for building MINs, because LLMs that write signaling networks from memory recover only part of the curated reactions [34]. LLMs already assist omics interpretation, but they return functional descriptions rather than networks that an analysis can use [35, 36], and no existing system turns a scientist’s instruction into the network that an analysis needs. We propose on-demand curation, in which the network is generated from the literature when an analysis needs it, in the form that the analysis requires.

Here we introduce RAGNO (Retrieval Augmented Generation of Networks On-demand; Fig. 1), an AI agent that implements on-demand curation. From an instruction that specifies the biology, the form of the network and the attributes to record, RAGNO searches Europe PMC [37] through the EMBL AI Librarian [38] over several rounds, and links each extracted interaction to the sentence and the paper that support it. The literature on a biological process is larger than one agent can read. Language models are also known to give different outputs for the same input [39], so agents given the same instruction retrieve different parts of the literature. We turn this variability into an advantage. We run a swarm of independent agents and merge their networks, so that together they read more of the literature than any one agent. The number of agents that report an interaction then sets the balance between coverage and consensus. The network has the form that tools for omics analysis take as input, such as decoupleR [10], CARNIVAL [5], COSMOS [6] and LIANA [40], so it can replace their prior when the method does not require a genome-scale network.

**Figure 1:**
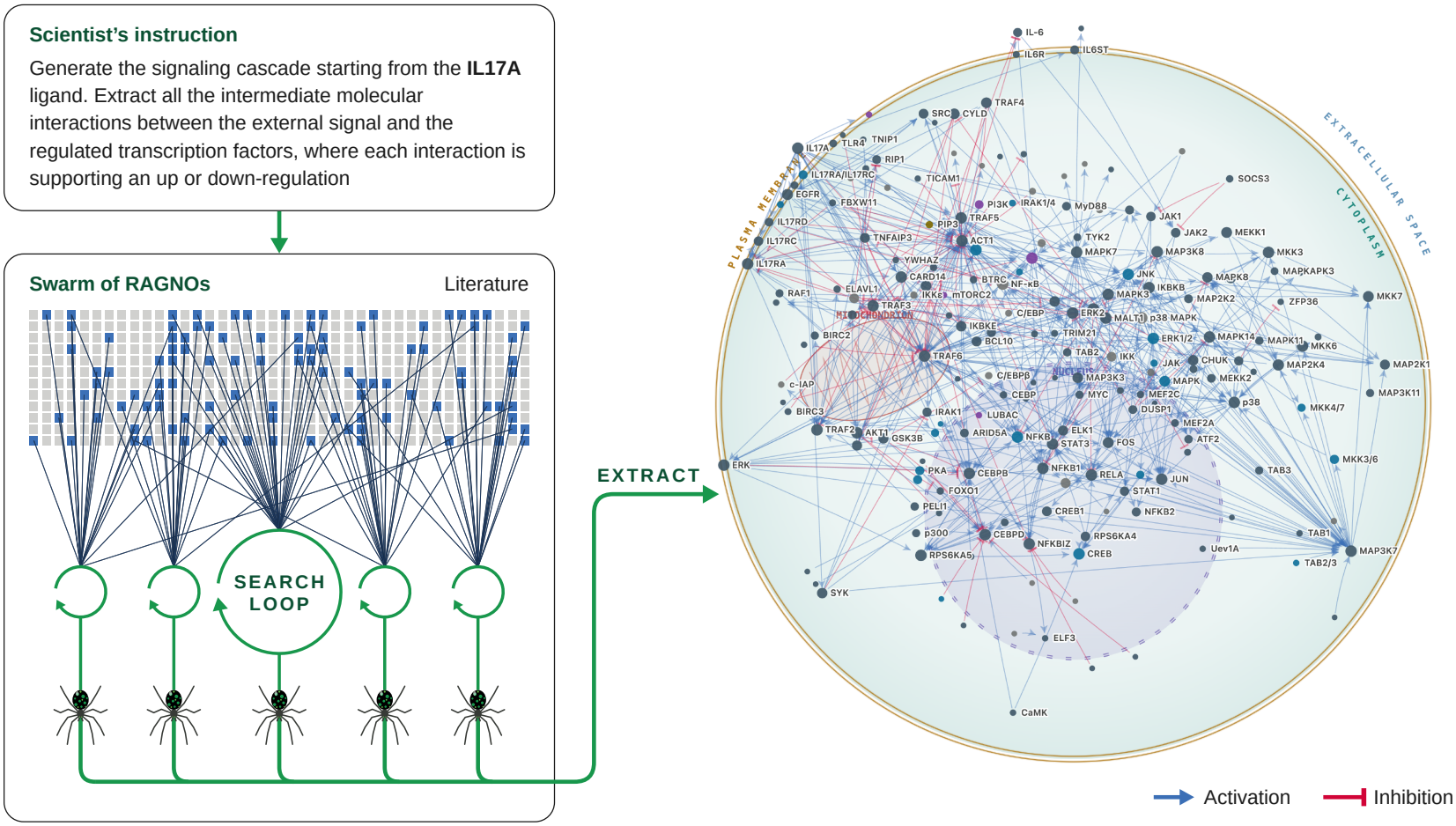
On-demand curation with a swarm of RAGNOs. A scientist’s instruction specifies the details of the network needed; here, the signaling cascade of the ligand IL17A, with signed interactions (top left). *k* RAGNOs receive the same instruction and work independently. Over successive rounds, each queries the literature available at the date of the request; the agents read different, overlapping parts of the literature (bottom left). Each agent extracts the requested interactions, linked to the sentence and the paper that support them, and the *k* networks are merged into one that keeps the interactions found by at least *t* agents. The pathway shown was generated with *k* = 5 and *t* = 2, the consensus used throughout (right).

We ask three questions about the networks that RAGNO generates: (*i*) whether they support inference at least as well as the resources that they replace, (*ii*) whether they contain more of the interactions that independent experiments support, and (*iii*) whether they retain what experts have curated. We answer the first two on three established benchmarks, in which only the prior network changes: identifying the ligand behind a transcriptional response, identifying the perturbed TF, and inferring epidermal growth factor (EGF) signaling from phosphoproteomics. We answer the third on signaling pathways curated in SIGNOR.

## 2 Results

### 2.1 Curated resources cover a small and delayed fraction of the literature

We measured how much of the literature two integrative resources cite, and how recent the cited papers are: OmniPath [17] and Pathway Commons [18]. For both, we counted only the expert-curated content (Appendix A). A paper can support an interaction between human molecules only if it names them. As the candidate literature we therefore took the PubMed papers in which the text-mining corpus of STRING [41] finds at least two human proteins, 6.1 million papers. The two resources together cite 125,757 of these papers (2.1%). This is a share of papers and not of knowledge, as two proteins named in the same paper need not interact, and one paper is enough to record an interaction that many papers report. The cited papers are also older than the candidate literature, with a median publication year of 2008 for both resources, against 2018 (Fig. 2a). New papers also enter these resources late. For papers published since 2018, the median time from publication to inclusion was 2.9 years in Pathway Commons, and 3.5 years in OmniPath (Fig. 2b). These are the delays that a user of the resource sees. Besides the work of the curators, they include the time to import the primary databases and to release a public version. For comparison, the papers cited by the networks that RAGNO generated in this study (Section 2.2) have a median publication year of 2023. They are more recent than the candidate literature itself. This is a consequence of using a search engine, as the relevance ranking of Europe PMC, which RAGNO searches, places recent papers higher [42].

**Figure 2:**
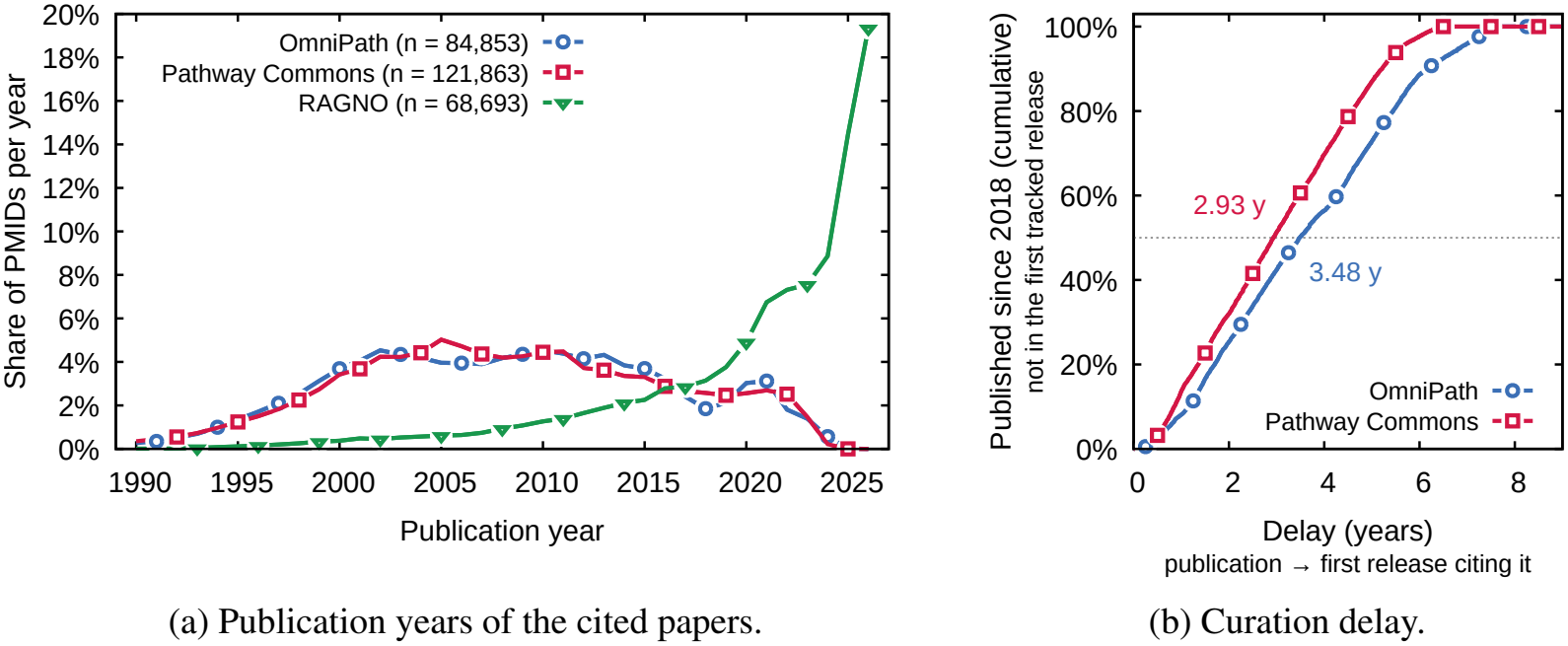
Publication years and curation delay of the papers cited by curated resources. (a) Share of the cited papers published in each year, for OmniPath, Pathway Commons and the networks that RAGNO generated in this study (*n*, number of papers with a known publication year). (b) Cumulative distribution of the curation delay, the time between the publication of a paper and the first public version of the resource that cites it, for papers published since 2018. Labels give the medians. For the two resources, only expert-curated evidence on human molecules is counted (details in Appendix A).

### 2.2 Independent agents explore complementary parts of the literature

For a bioinformatician who needs a prior for a specific analysis, the limited coverage, the delay and the fixed form of curated resources leave two options. One is to take a genome-scale resource and accept what it contains. The other is to build the network by hand, which takes a long time even for one pathway [34]. RAGNO automates the second option. The bioinformatician writes only the instruction, and the agent searches, reads, and records (Fig. 1). Over successive rounds it retrieves papers from Europe PMC through the EMBL AI Librarian [38] and keeps those that bear on the instruction; it then extracts the requested interactions from the passages of the kept papers, each linked to the sentence and the paper that support it. The molecule names are then mapped to the identifiers that the analysis requires, by deterministic code that is specific to each analysis and not part of the agent (Appendix B).

Agents given the same instruction return different MINs. Language models give different outputs for the same input [39], and each round of the search builds on the passages retrieved so far, so an early difference between two agents can carry over to the rest of their search. We use this variability to explore more of the literature, by giving the same instruction to a **swarm** of *k* agents and merging their networks. Here the agents work independently, with *k* = 5 throughout. A merged network keeps the interactions found by at least *t* agents. The *union* (*t* = 1) keeps every interaction, and the *consensus* (*t >* 1, with *t* = 2 in our experiments) those found by more than one agent. Two agents find the same interaction when they report the same pair of molecules, in the same direction and, where the benchmark uses it, with the same sign. Over the 291 swarms of this study, 50% of the interactions of a union were on average found by a single agent (Fig. 6a); *t* = 2 is the lowest threshold that removes them. To see why the other four agents missed such an interaction, we traced its supporting paper and sentence in their logs. In 66% of cases the agent had not kept the paper, and in only 14% had it read the supporting sentence without extracting the interaction (Fig. 6b). The agents therefore differ mainly in the papers that they read, not in what they extract from the same text.

The next sections address the three questions posed in the Introduction. Two predictive tasks address the first: ligand identification (Section 2.3) and TF identification (Section 2.4) recover from gene expression the applied ligand and the perturbed TF. EGF network inference (Section 2.5) addresses the second: EGF signaling is inferred from phosphoproteomic data, and the benchmark counts the inferred interactions that experiments under EGF stimulation support. In these three benchmarks, the omics data are as published and the only input that changes is the prior MIN, from the resources in use today to a RAGNO network. The inference method and the score are also as published, except for ligand identification, where the scoring is adapted to pathways generated per ligand and applied to every network. Pathway reconstruction (Section 2.6) addresses the third, by comparing RAGNO networks with the pathways of SIGNOR.

### 2.3 Pathways generated on demand identify the applied ligand more accurately than a genome-scale network

The first predictive task is to identify, from a transcriptional response, the signal that caused it, for instance which cytokines are active in a tissue [43] or which ligands from neighboring cells drive the response of a receiver cell [44]. A ligand changes gene expression through a signaling pathway from its receptors, through intracellular proteins, to the TFs that control the responding genes (Fig. 3a). Since only mRNA levels are measured, the ligand can be identified only by going backwards along this pathway, i.e., the prior MIN of the analysis. The benchmark comprises 1,359 experiments from 585 studies, in each of which cells were treated with one known ligand [43]. MOON [7] scores every candidate ligand by propagating TF activities, estimated from the transcriptional response, upstream through the prior MIN. A network is scored by its mean *ligand gap*, which measures how much higher a ligand ranks in the experiments where it was applied compared to those where it was not. A higher gap means a more accurate identification: the gap is zero at chance and about 0.5 for a ligand that always ranks first where it was applied. With 80 candidate ligands, a gap of 0.1 corresponds to 8 rank positions. The baseline is the genome-scale network of the original benchmark, derived from OmniPath [6]. For RAGNO we report, for each ligand, the consensus and the union of a swarm of *k* = 5 agents. MOON was designed for a genome-scale network that contains all ligands, whereas RAGNO returns one pathway for each ligand. Therefore, we adapted MOON so that the score of a ligand depends only on the interactions downstream of it, changing the statistic that scores a node, the part of the network that a score reads and the pool in which a ligand is ranked, and applied the same variant to every network (Appendix C).

**Figure 3:**
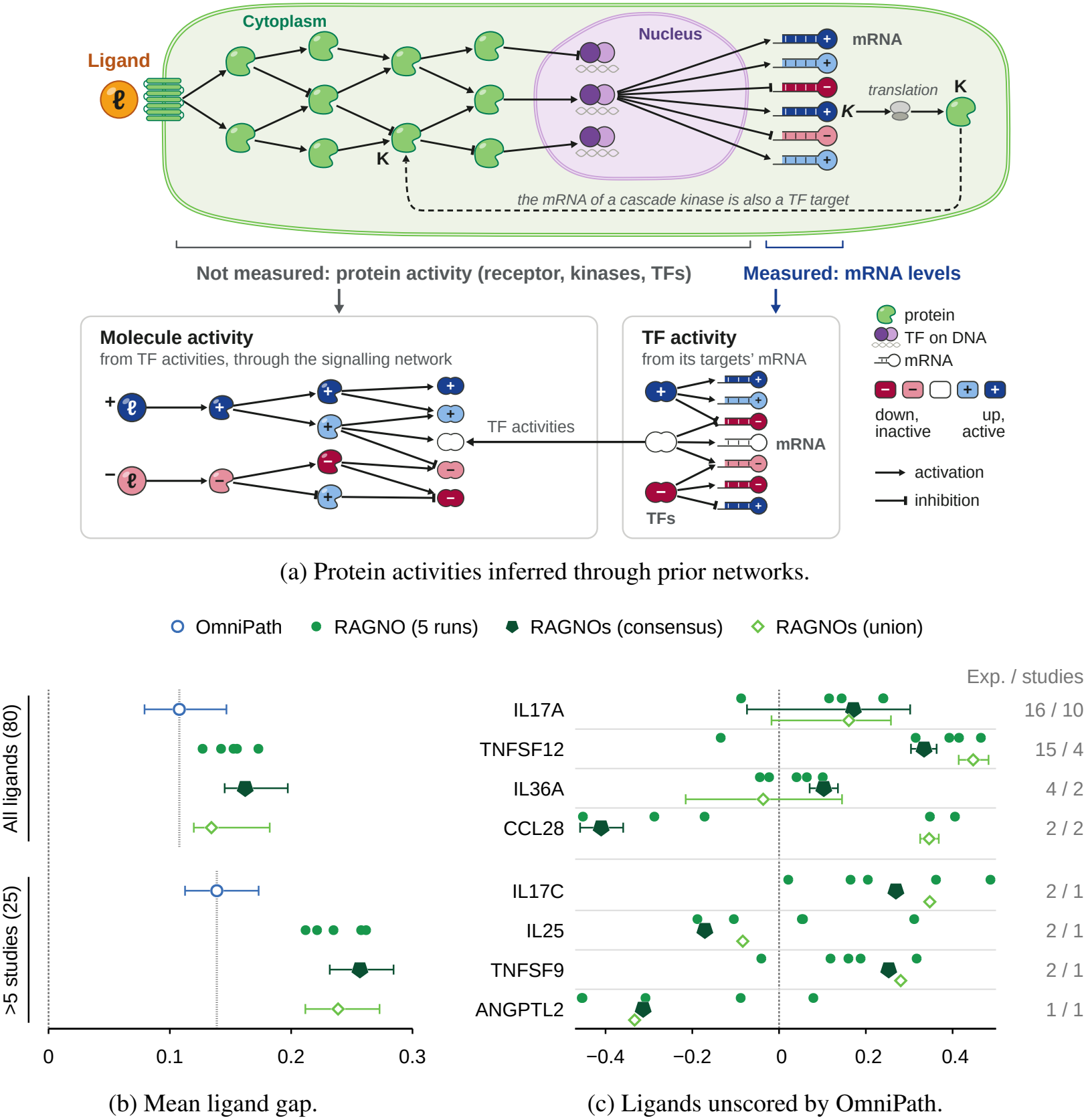
Protein activities inferred from a transcriptome depend on the prior network. (a) Only mRNA levels are measured. Protein activities are inferred through prior MINs: those of TFs from their regulons (right), and those of upstream proteins by propagating TF activities through the signaling network (left). (b, c) Identifying the applied ligand with MOON [7] adapted to per-ligand pathways (Appendix C), with only the MIN changed: the OmniPath network, or one RAGNO pathway per ligand from five agents, shown singly (5 runs), as consensus (interactions found by ≥2) or as union (≥1). (b) Mean ligand gap (normalized rank of a ligand where applied minus elsewhere; zero at chance) over the 80 ligands every network scores (top) and the 25 with *>*5 studies (bottom); error bars, 95% bootstrap intervals over studies. (c) Ligand gap of the eight ligands OmniPath cannot score.

The RAGNO consensus MINs identified the applied ligand more accurately than OmniPath. Over the 80 ligands that every network can score, the consensus reached a mean ligand gap of 0.162 and OmniPath of 0.108 (*p* = 0.001; Fig. 3b). The margin was larger on the 25 ligands with more than five studies, for which the gap is estimated more precisely, 0.257 against 0.139 (*p <* 0.001). The two priors differ in content and in size. Of the interactions of the consensus MINs, 65% are absent from OmniPath as signed interactions (Fig. 9c): RAGNO does not extract the part of the genome-scale network that concerns a ligand, but assembles a pathway from the literature. With the consensus a ligand is scored on a median of 269 interactions, and with OmniPath on 4,776, about 18 times more, because a graph query on a genome-scale network does not isolate a pathway. The benchmark shows higher accuracy from a smaller and largely different prior, but not that one causes the other.

The five single agents scored between 0.127 and 0.173, all above OmniPath, and the consensus scored above four of them at the size of a single agent. The RAGNO union MINs are almost three times larger than the consensus MINs (a median of 771 scored interactions per ligand, against 269) but not more accurate: their mean ligand gap was 0.134, against 0.162, and the paired difference was not significant (*p* = 0.12). The case of EGF illustrates how agreement can help. In the union, EGF acts on 29 nodes, 25 of them found by a single agent, and those that lower its score most lead to STAT1, NF-*κ*B and STAT5A, none of which is more active under EGF. The consensus keeps four, EGFR, ERBB2, MAPK3 and AKT1 (the last two summarize indirect routes; Appendix C.5), which place five of the TFs more active under EGF (ELK1, ETS1, FOS, JUN and CREB1) within two interactions of the ligand, and the ligand gap of EGF rises from 0.171 to 0.267.

On-demand curation also recovers ligands that OmniPath cannot analyze. Eight ligands of the benchmark cannot be scored with it, among them IL17A, the example of Fig. 1. For seven, the ligand and its receptors are in the network but no receptor has an outgoing interaction, so no TF is reached. The eighth is absent from the network. RAGNO returned a scorable MIN for each of them, which brings the evaluable ligands from 80 to 88 (Fig. 3c). Whether these MINs are also predictive depends on the swarm network. Over the eight ligands, the mean ligand gap of the union was 0.141 (*p* = 0.048), whereas that of the consensus was 0.030 (*p* = 0.75).

### 2.4 Regulons generated on demand match the best existing collection at identifying the perturbed tf

The second predictive task is to identify, from a transcriptional response, the TF that was knocked down or knocked out. Transcriptomics does not measure TF activities directly. The activity of a TF is estimated from the expression of its target genes [9, 10, 13], and the regulon, which lists these targets and the direction of their regulation, is therefore the prior MIN of the analysis. The benchmark comprises 313 experiments from KnockTF [45], in each of which one of 182 TFs was perturbed; it was introduced with CollecTRI [8] to compare collections of regulons. A univariate linear model (ULM) [10] estimates the activity of each TF by regressing the gene expression changes of an experiment on the signed targets of its regulon (Appendix D). A collection is scored by how well these activities separate the perturbed TF from the others, as the area under the receiver operating characteristic curve (AUROC) and under the precision–recall curve (AUPRC), each taken as the median over 1,000 class-balanced samples that draw as many non-perturbed TFs as perturbed ones. As in the published benchmark, a collection is scored on the experiments for whose perturbed TF it has a regulon with at least five measured target genes, so the number of experiments scored differs between collections. The baselines are the four best collections of the published comparison: CollecTRI, which scored highest, DoRothEA ABC [9], RegNetwork [46] and Pathway Commons [18]. By design, a swarm of five RAGNOs generated a regulon for each of the 182 TFs. The 310 papers identified as reporting the experiments of KnockTF were withheld from the agents, because their results are what the benchmark scores.

The regulons of RAGNO matched the best existing collection. The consensus regulons obtained a median AUROC of 0.733, against 0.723 for CollecTRI, the best prior available for this analysis, and a median AUPRC of 0.758, against 0.761 (Fig. 4a, 4b). The union regulons are 1.8 times larger than the consensus regulons (Appendix Table 11a) and scored the same (0.736 and 0.758), and single agents scored slightly lower (0.719 and 0.745). Both RAGNO swarms scored above the other three collections. The consensus regulons are twice as large as those of CollecTRI, with a median of 92 target genes against 45. Their accuracy, however, does not come from size, since the regulons of Pathway Commons are 3.8 times larger than those of CollecTRI and scored lowest. The two collections hold largely different knowledge, where 80% of the interactions of the consensus are absent from CollecTRI, as are 84% of those of the union (Fig. 13a).

**Figure 4:**
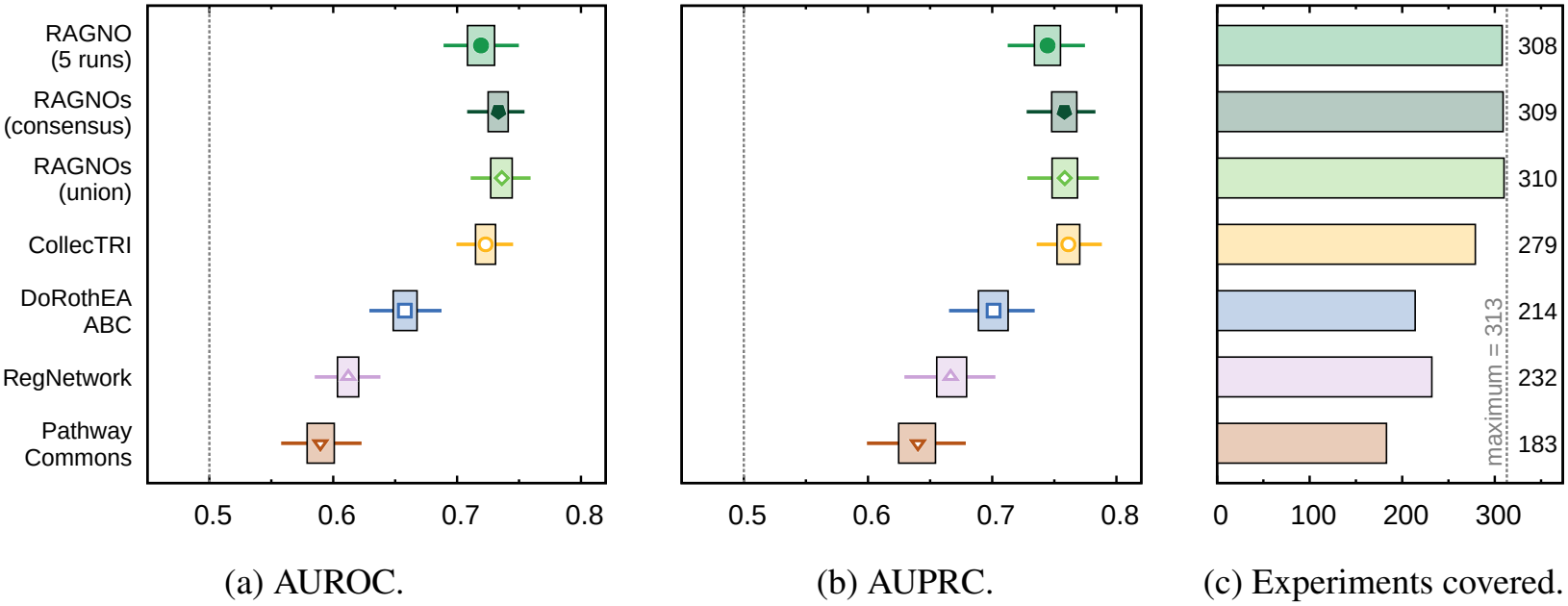
Identifying perturbed TFs from their regulons. (a, b) AUROC and AUPRC for separating the perturbed TF from the other TFs. Each network is scored on the experiments that perturb its own TFs and against its own TFs; boxes summarize 1,000 class-balanced samples (marker, median; box, interquartile range; line, central 95%), and the dashed line marks chance. (c) Experiments that each network can score, those in which the perturbed TF has a regulon with at least five measured targets; the dashed line marks the 313 experiments of the benchmark. RAGNO (5 runs) pools the samples of the five single agents in (a, b) and gives their median in (c); consensus keeps the interactions found by ≥2 agents, and union those found by at least one.

On-demand curation also extends the part of the benchmark that can be analyzed (Fig. 4c). Of the 313 experiments, CollecTRI can score 279 (89%), more than any other baseline. The RAGNO consensus regulons can score 309 (99%), and the union 310. A resource cannot score an experiment if it has no regulon with at least five measured targets for the perturbed TF, whereas RAGNO generates one on demand. The scores reported above therefore describe nearly the whole benchmark for RAGNO, and for the other resources only the part that each covers.

Together, the two predictive tasks answer the first question. Networks generated on demand improved inference over the established prior for the ligands and matched the best existing collection for the TFs. In both tasks, most of their interactions are absent from the resource that they replace, and they extend the analysis to ligands and TFs that the resource cannot score.

### 2.5 Kinase networks generated on demand recover more experimentally supported egf interactions than every prior tested

The two predictive tasks score a network as a whole and validate none of its interactions. The second question is whether networks generated on demand contain more of the interactions that independent experiments support. When EGF signaling is inferred from phosphoproteomic data, the benchmark counts how many of these interactions the inferred network recovers [14]. These experimentally supported interactions form two reference sets, both obtained from cells stimulated with EGF. The Overexpression set contains interactions among kinases observed when single kinases are overexpressed [47]. The Correlation set contains the pairs of kinases whose phosphorylation varies together over time [14]. The benchmark combines several phosphoproteomic studies of the response to EGF with several inference methods. From a prior MIN, each method selects subnetworks of 50 to 250 interactions, and the score of a prior, computed separately for each reference set, is the largest number of reference interactions that these subnetworks recover (Fig. 5a). The priors of the benchmark are general kinase–substrate resources, curated from the literature (OmniPath), predicted from protein sequences (Phosformer) [48] or measured in vitro (Kinase Library) [49, 50], projected onto the interactions between kinases and, for the latter two, pruned to a comparable density. From a swarm of five RAGNOs, we requested a MIN among kinases of EGFR signaling directly, in which a kinase that regulates another through non-kinase proteins is connected to it, as in the reference sets, which are not restricted to direct phosphorylation.

**Figure 5:**
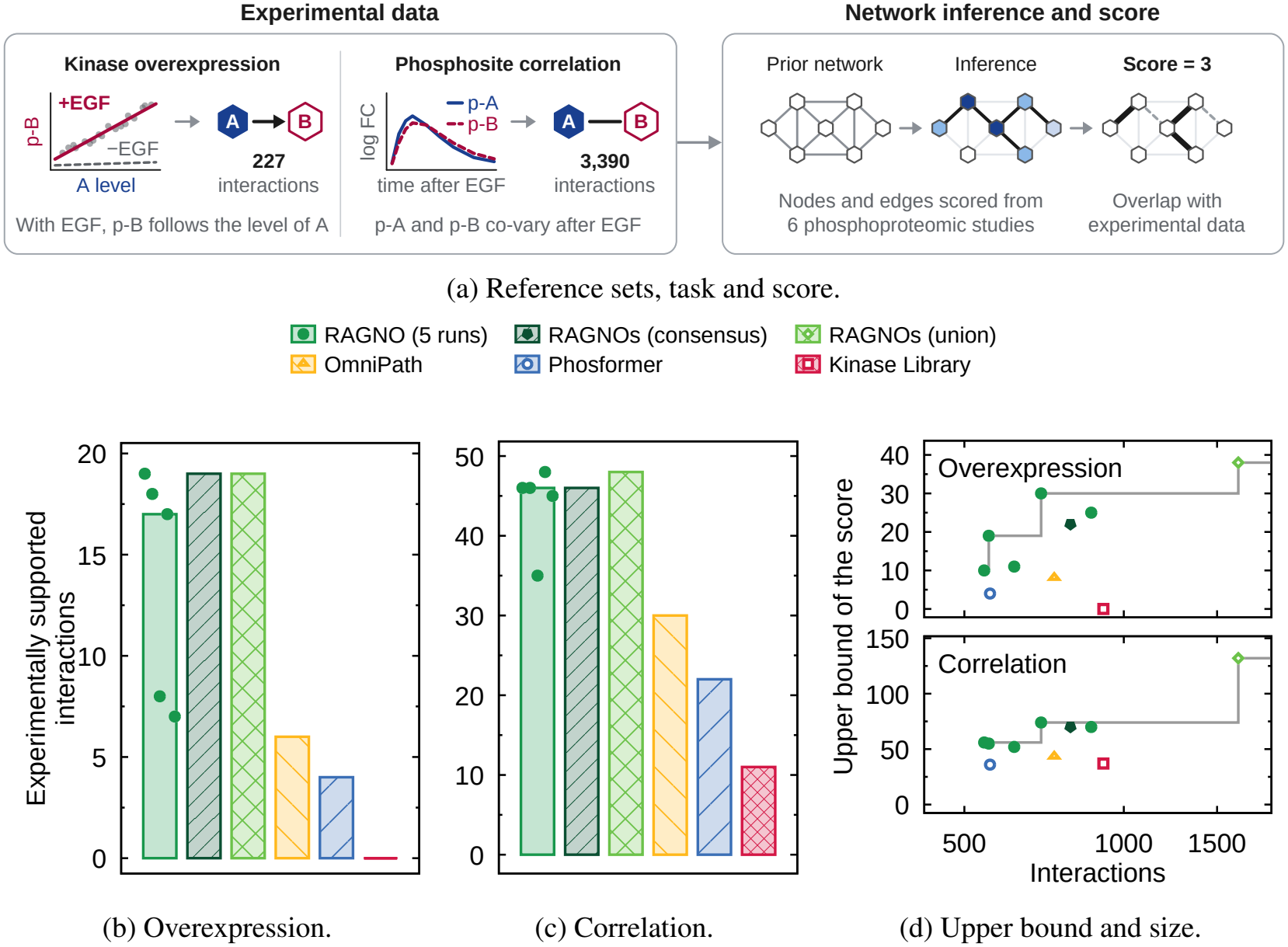
Inferring EGF signaling from phosphoproteomics data. (a) Reference interactions come from kinase overexpression [47] and from phosphosite correlation over time [14]; the score is the largest number of them recovered by inferred subnetworks of 50 to 250 interactions. (b, c) Score with personalized PageRank, as the median over the EGF studies. For RAGNO, markers are the five single agents and the bar is their median; consensus keeps the interactions found by at least two agents, and union those found by at least one. (d) Upper bound of the score, the number of reference interactions that each prior holds downstream of EGFR, against the size of the prior.

Every RAGNO network, whether generated by a single agent or merged across the swarm as the consensus or the union, recovered more experimentally supported interactions than all three priors of the benchmark. Fig. 5b and 5c report the median over the studies with personalized PageRank (PPR), the inference method with which every prior reached its highest score. The consensus, a prior of the size of OmniPath (793 interactions downstream of EGFR, against 739), recovered 3.2 times as many Overexpression interactions as OmniPath, the best of the three priors, and 1.5 times as many Correlation interactions. The union recovered 3.2 and 1.6 times as many, and even the lowest of the five agents exceeded OmniPath on both reference sets. The other two inference methods (mean activity, rooted PCST) confirm the result (Fig. 15). The gain exists before any inference, in the upper bound of the score, which is the number of reference interactions that a prior holds. The consensus holds 2.8 times as many Overexpression interactions as OmniPath and 1.6 times as many Correlation interactions, and the union 4.8 and 3.1 times as many (Fig. 5d). The bound reflects content rather than size, since at a size comparable to that of the resources every RAGNO MIN holds more reference interactions than any of them. For EGF signaling, a network requested on demand thus holds more of the experimentally supported interactions than every resource tested.

### 2.6 ragno finds most interactions of curated pathways, together with many that curators did not select

The third question is whether networks generated on demand retain what experts have curated. We took the pathways of SIGNOR [2], a high-quality resource in which expert curators annotate every interaction with its mechanism and effect, the paper that reports it and the sentence of that paper that supports it. We selected the 20 signaling pathways that run from an entry outside the cell or at its membrane down to TFs, the form of network requested for the ligands in Section 2.3. Each setup that we compare pairs an agent, which extracts the interactions, with a retriever, which supplies the evidence. The agent is a language model or, as a non-generative alternative, the popular machine-reading system INDRA [23, 24]. With the oracle retriever, the agent receives exactly the sentences that the curators recorded, and only has to extract the interactions from them. Otherwise it receives only the name of the pathway and must find the evidence itself, with one of three retrievers: PubMed search [53], OpenScholar [31], or RAGNO. As a control for what the language model already knows, we also let it answer from memory, with no retriever. A language-model judge, which agrees with human annotators in 89% of 100 cases (Cohen’s *κ* = 0.74), decides whether a generated interaction matches a curated one, and each reconstruction is scored by precision and recall (Appendix F). Recall measures coverage; precision is a lower bound, because a curated pathway is a selection among the interactions that the literature supports.

A swarm of five RAGNOs recovered more of the curated pathways than any other setup (Table 1), on average 64% of the interactions of a pathway with a single agent, 62% with the consensus and 70% with the union of five. With the oracle retriever, the same language model (GLM-5.3-Flash) recovered less, 60%, 58% and 63%, although it reads exactly the sentences that the curators selected. We analyzed the 244 curated interactions that all five agents with the oracle retriever missed (Appendix Table 19). These agents rarely miss the molecules. In 87% of the interactions both molecules were extracted, and in about 70% so was their pair, but with a mechanism, an effect or an entity granularity that differs from the SIGNOR record. Only 13% involve a molecule that was never extracted. The gain in recall of RAGNO comes within a far larger network. The swarm returned 55,448 interactions from 17,602 papers, against 677 curated from 529 (Appendix Table 17), because RAGNO records every interaction that it finds in the literature retrieved for a pathway, whereas a SIGNOR pathway is a selection of interactions, assembled to be read by a person rather than used in a computation. Its precision against this selection is correspondingly low (4–7%), and reaches only 37% even on the curators’ own sentences. The alternatives recovered less. From memory, with no retriever, a single Claude Opus 5.5 agent recovered 42% of the interactions and the language model of RAGNO 24%; part of this may be leakage, because these pathways are textbook knowledge and SIGNOR is public. Existing retrievers did not add to this knowledge. Recall was 29% for Opus with PubMed search and 22% for the language model of RAGNO with the OpenScholar loop. The agent also matters. On the curators’ sentences, the language model recovered about three times as many interactions as the machine-reading system INDRA (60% against 21%).

**Table 1:** Agent swarms reconstructing curated SIGNOR pathways. Each setup pairs an agent, which extracts the interactions, with a retriever, which supplies the evidence, and runs as a swarm of five independent agents on each pathway (INDRA with the oracle retriever is deterministic and runs once). Edge-level precision (*P*) and recall (*R*), averaged over the 20 pathways, are given for a single agent (median over the five), for the consensus (keeping the interactions found by at least *t* = 2 agents) and for the union (*t* = 1). PubMed search is the PubMed connector of Claude, OpenScholar searches Semantic Scholar, and RAGNO searches Europe PMC (EPMC). Bold marks the best value of each column and underline the second best.

|  |  | **Single** |  | **Consensus** |  | **Union** |  |
| **Agent** | **Retriever** | *P* | *R* | *P* | *R* | *P* | *R* |
|---|---|---|---|---|---|---|---|
| INDRA [23] | Oracle [2] | 0.19 | 0.21 | – | – | – | – |
| GLM-5.3-Flash [51] | Oracle [2] | **0.37** | 0.60 | **0.37** | 0.58 | **0.32** | 0.63 |
| GLM-5.3-Flash [51] | None | 0.25 | 0.24 | 0.26 | 0.28 | 0.19 | 0.35 |
| Claude-Opus-5.5 [52] | None | 0.19 | 0.42 | 0.17 | 0.44 | 0.15 | 0.50 |
| Claude-Opus-5.5 [52] | PubMed search [53] | 0.27 | 0.29 | 0.27 | 0.32 | 0.22 | 0.37 |
| GLM-5.3-Flash [51] | OpenScholar [31] | 0.13 | 0.22 | 0.19 | 0.26 | 0.10 | 0.37 |
| INDRA [23] | RAGNO [EPMC; 37] | 0.03 | 0.40 | 0.03 | 0.44 | 0.02 | 0.53 |
| GLM-5.3-Flash [51] | RAGNO [EPMC; 37] | 0.06 | **0.64** | 0.07 | **0.62** | 0.04 | **0.70** |

A swarm of RAGNOs thus retains about two thirds of what experts curated for these pathways, more than the same model given the curators’ own evidence, and more than a frontier model recovered from memory or with an existing retriever. This comparison cannot assess the additional interactions, whose value is tested by the benchmarks above.

## 3 Discussion

In this study we proposed on-demand curation, in which a molecular interaction network is generated from the literature when an analysis needs it, and introduced RAGNO, an AI agent that implements it. With swarms of five RAGNOs we generated signaling pathways, regulons and a network among kinases, and compared them with popular resources. The networks supported inference at least as well as the resources that they replaced, recovered up to three times as many experimentally supported interactions of EGF signaling and recovered more of the curated interactions than any other system.

### Comparison with existing resources

In the two predictive tasks, most interactions of a RAGNO MIN are absent from the resource that it replaces (65% and 80%), yet inference is as accurate or more. The signal may lie in the interactions that the two priors do not share, in which case the literature supports far more interactions than any resource records, or in the shared minority. Characterizing how RAGNO networks differ from existing resources is future work. Across the benchmarks the gain grew with the distance between the form of the existing resource and the form that the analysis needs: parity where regulons already existed (CollecTRI), a significant gain where a genome-scale network stood in for a pathway (OmniPath), and the largest gain where kinase–substrate resources had to be projected onto kinases. This trend suggests that on-demand curation matches a resource built for the task and improves on resources built for another purpose, although more benchmarks are needed to confirm it. In both cases it removes the need to wait for a dedicated resource.

### Supporting evidence and expert validation

Language models can hallucinate, that is, generate plausible but wrong information [54]. RAGNO limits this by design. An interaction enters a network only with the sentence and the paper from which it was extracted, so that experts can verify it. This reduces hallucinations but does not remove them, and we did not check the interactions one by one, as expert curation does at the price of scale. For use as a prior, we argue that a network can be judged by the inference that it supports. On established benchmarks, RAGNO networks matched or exceeded the best existing resources, although no expert validated them. Uses that rely on single interactions still need expert validation. The two approaches are complementary, since RAGNO networks can serve as candidates for curators to review. RAGNO also keeps conflicting evidence when it finds it, which might highlight disagreements in the community; investigating these conflicts is future work.

### Swarm, variability and cost

Single agents already exceeded the existing prior for the ligands and for EGF signaling, and came close to the best collection for the TFs. The swarm added a modest gain in accuracy, more coverage as a union and, for each interaction, the number of agents that found it; between the consensus and the union, size changed more than accuracy. Half of the interactions of a swarm were found by a single agent (Fig. 6a), so a network varies between runs and should be archived with the analysis that uses it. We expect larger swarms to cover more of the literature, and scaling the swarm is future work. An agent needs 20 to 30 minutes on average to return a network and, at the list price of its language model, costs less than one US dollar, most of which pays for reading the retrieved literature (Appendix B.5). A swarm of five therefore costs about 3 to 5 dollars per network, and all the networks of this study cost about 1,000 dollars.

**Figure 6:**
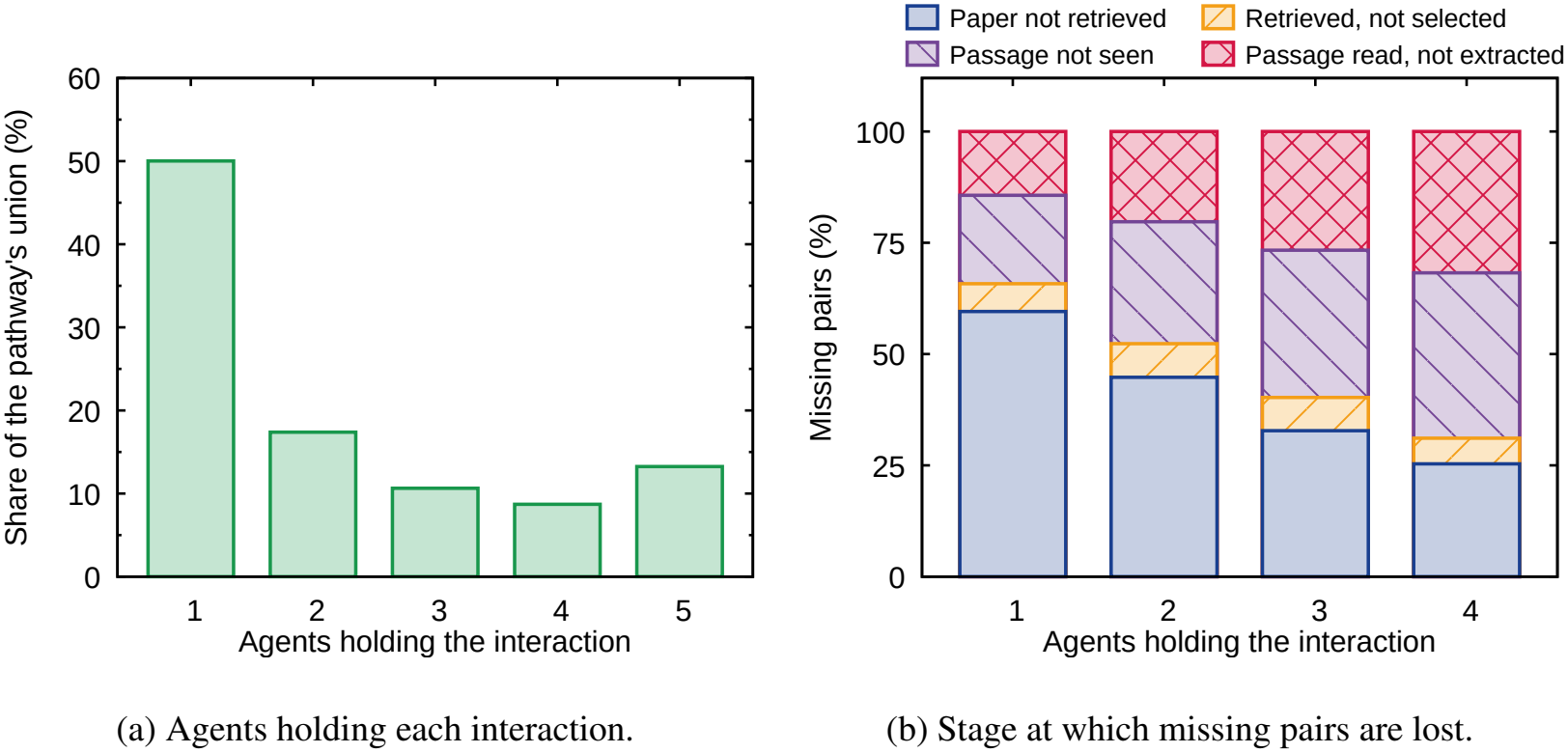
Variation between the five agents of a swarm, over all networks. (a) Share of the union of the five networks of an instruction found by exactly one to five agents. (b) For each interaction and each agent that lacks it (a missing pair), the last stage that the agent reached with the evidence supporting the interaction in the other agents. Bars group the missing pairs by the number of agents that hold the interaction. Both panels are means over the networks, each network weighing the same.

### What the language model already knows

Language models retain part of the literature from their training in their parameters [55]. On the curated pathways, with no retriever, Claude Opus 5.5 recovered 42% of the interactions from memory. In a prediction benchmark this would be leakage, because test labels seen in training inflate the score. Here the task is to gather what is known, and a network is not a prediction of the benchmark outcome, so in operation this knowledge may be an advantage, as a model that already knows part of the biology may search and read the literature better. Memory alone is not enough, however. RAGNO recovered 64%, and each interaction is linked to a retrieved sentence, which an interaction written from memory lacks.

### Toward unstructured knowledge

A molecular interaction network is one representation of the knowledge scattered across the literature. We believe that on-demand curation can open the door to many knowledge-intensive applications throughout biology. Agents built for scientific discovery [56] need knowledge of the system that they study, and our results suggest that they could curate it from the literature when and how they need it, rather than rely on what was structured in advance.

## Reproducibility Statement

RAGNO queries a live search service built on Europe PMC, so the papers that it retrieves depend on the state of the index at query time, and a network cannot be reproduced verbatim at a later date. The agents of a swarm also differ through the sampling of the language model, so two runs of the same instruction return different networks (Section 2.2). We address this by fully specifying the system and its evaluation, and by releasing the networks themselves. The procedure of an agent, the swarm and the consensus are described in Section 2.2 and Appendix B, together with the settings used in every run, the papers withheld for each benchmark and the projection of a network onto the identifiers of each evaluation. The language model of RAGNO has open weights and was served locally; its cost and time are reported in Appendix B.5. The prompts of RAGNO are summarized in Appendix G. Appendices C, D, E and F specify the construction and evaluation protocol of each benchmark, including the validation of the language-model judge against human annotators (Appendix F.4). We will shortly release the source code, the prompts, the networks generated by RAGNO in this study and the evaluation pipelines needed to reproduce the results at https://github.com/petroni-lab/ragno, a repository currently under construction.

## Use OF Large Language Models

Large language models are the subject of this work as well as a tool used in producing it, so we separate the two.

### LLMs as system components

RAGNO is built around calls to a language model, and every model used in the system and in the evaluations is named in the paper. GLM-5.3-Flash [51] plans the search of RAGNO, selects the papers to keep and extracts the interactions from them (Section 2.2, Appendix B). In the reconstruction of curated pathways, GLM-5.3-Flash and Claude Opus 5.5 [52] are the agents of the compared setups, and a GLM-5.3-Flash judge, validated against human annotators, decides whether a generated interaction matches a curated one (Section 2.6, Appendix F.3). The prompts of RAGNO are summarized in Appendix G. These uses are the method under study.

### LLMs in the research process

We used generative AI tools in the following ways.

- Code: AI assistants were used to help write and debug parts of the agent, the evaluation pipelines of the benchmarks and the plotting code. All code was reviewed by the authors, and every reported number was produced by code that at least one author read end to end.
- Writing: AI assistants were used to edit prose for clarity and concision. All text was reviewed, revised and approved by the authors. We did not use generative AI to generate synthetic data, to develop the conceptual framework or the design of the system, to design the benchmarks or the experimental protocol, or to interpret the results; these were carried out by the authors.

We have reviewed all AI-assisted work and take full responsibility for the content of this paper, including all text, claims, code and generated networks.

## Acknowledgments

We thank James Sharpe and his group at EMBL Barcelona, and Victor Paton Gonzalez, for helpful discussions. We thank Livia Perfetto and the SIGNOR team for their valuable feedback. We thank the volunteers at EMBL who annotated the cases used to validate the language-model judge.

## A. Literature cited by curated resources: share, publication years and curation delay

This appendix details the analysis of Section 2.1 and Fig. 2. For OmniPath [17] and Pathway Commons [18], the two integrative resources used as prior knowledge in this study, we collected the papers cited by the expert-curated content on human molecules and measured three quantities: the share of the literature that these papers represent, their publication years (Fig. 2a) and the time between the publication of a paper and its availability in the resource (Fig. 2b). All data were retrieved by 16 November 2026. Section A.1 describes the resources, the papers and the tracked versions. Section A.2 defines the three measures. Section A.3 reports the values behind the figure, the results with all OmniPath datasets and the limits of the analysis.

### A.1 Resources and papers

The unit of analysis is the paper, identified by its PubMed identifier (PMID). A paper counts once per resource, however many interactions cite it. For each resource we considered the interactions between human molecules and the papers that they cite: for OmniPath, the interactions of the web-service interactions table with both endpoints human; for Pathway Commons, the gene-symbol interaction export. The restriction applies to the annotated molecules, not to the organism studied: a paper that reports an experiment in another species counts when it supports an interaction between human molecules.

The analysis concerns expert curation, so evidence produced by text mining was excluded. This affects OmniPath only: no data source of Pathway Commons is built by text mining. Three of the sources that OmniPath integrates include text-mined evidence. CollecTRI [8] aggregates manually curated and text-mined collections of TF–target gene interactions; ProtMapper [57] and iPTMnet [58] collect enzyme–substrate relationships from curated databases and from text-mining systems. OmniPath attributes each citation to the source from which it was imported, not to the upstream evidence, so the curated part of these sources cannot be separated from the text-mined part. We therefore discarded every citation that OmniPath attributes to these three sources, and kept a paper when another source also cites it. The exclusion removes 271,901 of the 356,983 papers cited by the current OmniPath content (76%), most of them cited through CollecTRI. The remaining 85,082 papers are the scope referred to as OmniPath in Fig. 2 and in this appendix; Section A.3 reports the results with all datasets.

Both resources are versioned, which allows the entry of a paper to be dated. We tracked 23 snapshots of the OmniPath web-service interactions table, dated by the start of their service period (14 June 2018 to 13 August 2025), and versions v9, v10, v11, v12 and v14 of Pathway Commons, dated by build (28 June 2017 to 21 May 2024). From every tracked version we extracted the cited papers and the source that contributes each citation. The version histories have one limit: the earliest tracked versions date from June 2018 (OmniPath) and June 2017 (Pathway Commons), so the entry date of a paper that the first tracked version already cites is unknown. The most recent OmniPath snapshot, latest, carries no date of its own; we date it to 13 August 2025, when the last dated snapshot stopped being served.

Two further groups of papers serve as references. The literature background approximates the literature that a resource of human molecular interactions could cite: the 6,069,775 PubMed papers that mention at least two human proteins in the text-mining corpus of STRING [41]. Of the 9,620,389 papers of the corpus that mention at least one human protein, 6,069,775 mention two. The background contains 83% of the papers cited by OmniPath and 79% of those cited by Pathway Commons, so the criterion retains most of the literature that curators use. The RAGNO group contains the 68,859 distinct papers cited by the MINs generated in this study: the signaling pathways of the ligands [43] (30,042 papers), the TF regulons (31,026), the EGF kinase network [14] (1,391) and the pathways compared with SIGNOR [2] (17,602). Every interaction of a generated MIN is linked to at least one PMID, and the group is the union of these PMIDs.

### A.2 Measures

The **share of the literature** cited by a resource is the fraction of the background papers that the resource cites; papers that a resource cites but that are not in the background do not enter the numerator. The background is a proxy: a paper that mentions two human proteins does not necessarily report an interaction between them, and a resource needs to cite one paper for an interaction, not every paper that reports it. The share therefore describes papers, not knowledge.

The **publication year** of each paper comes from the NIH iCite database [59]; fewer than 0.3% of the papers of any group have no year and were omitted. Fig. 2a shows, for the two resources and for RAGNO, the share of their papers published in each year; 2026 is a partial year.

The **curation delay** of a paper is the time between its publication and the first public version of the resource that cites it. It is the delay seen by a user of the resource, and it adds three intervals: the curation of the paper in a primary database, the import of that database by the integrative resource and the wait for the next public version. It does not measure the time that a curator takes to annotate a paper. The publication date is the first publication date recorded by Europe PMC [37], the earliest date at which the paper was public in print or online. The resources do not record when a citation was added, so the entry date of a paper is the date from which the first version that cites it was publicly available, approximated for Pathway Commons by the build date (Section A.1). The entry of a paper can be observed only if the first tracked version does not already cite it, which excludes most older papers. We therefore computed the delay for the papers published since 1 January 2018 that the current version of a resource cites; this cohort is defined by publication date, with the same criterion for both resources. We excluded the papers of the cohort that the first tracked version already cites (fewer than 10 in total), and those without a publication date in Europe PMC or with a recorded date later than the version that cites them (fewer than 700 per resource). Every tracked version of both resources has a date, so each paper has a single delay.

### A.3 Additional results and limitations

Table 2 gives the values behind Fig. 2. OmniPath cites 1.16% of the background and Pathway Commons 1.59%; together they cite 125,757 of its papers (2.07%). These values depend on the exclusion of the text-mined sources of OmniPath. With all its datasets, OmniPath cites 5.33% of the background, and the two resources together 6.02%; the median publication year of its papers is 2013 and its median delay 4.5 years. The text-mined sources cite more recent papers, most of which enter in the latest snapshot, so their exclusion shortens the reported delay and leaves the ordering of the two resources unchanged. The papers cited by the RAGNO MINs have a median publication year of 2023, and 33.8% of them were published in 2025 or 2026. Part of this recency comes from retrieval: the Europe PMC search that RAGNO queries favors recent papers [42]. The delays have three limits. First, release schedules and the import of whole sources weigh heavily on them. Pathway Commons published no version between September 2019 and May 2024, and 72% of the OmniPath cohort first appears in latest, which followed two years without new content. Of these papers, 55% are cited only through HINT and 31% only through miRTarBase. Without HINT the OmniPath median is 2.9 years, as for Pathway Commons. Restricted to the 37 protein-interaction sources that OmniPath has integrated since 2020 (signaling pathways, protein–protein, enzyme–substrate and ligand–receptor interactions), it is 1.8 years, and 1.5 years when only the snapshots up to July 2023 are counted. These last two values are biased downward, because a shorter observation window admits only short delays. The delays therefore describe when a paper becomes available in an integrative resource, and overestimate the time that the primary databases take to curate it. Second, as estimates of how long the literature takes to become available to a user, they are biased downward: each distribution contains only the papers that a resource cites today, so papers published since 2018 that will be curated later, or never, do not contribute, and no paper can show a delay longer than the time elapsed since its publication. Third, the analysis covers only the curated knowledge that is attributed to a specific paper.

**Table 2:**
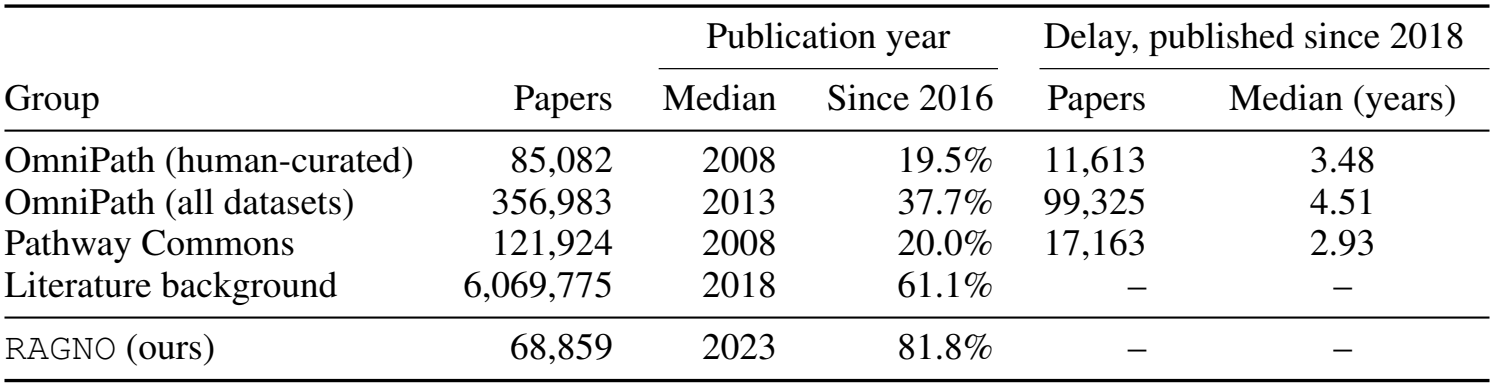
Publication years and curation delay across resources. *Papers* counts the papers cited by the current human content of each group. Delay columns refer to the papers published since 2018. *OmniPath (human-curated)* is the scope shown in Fig. 2; *OmniPath (all datasets)* includes the text-mined sources excluded in Section A.1.

## B Implementation and execution details

This section describes how RAGNO is implemented and how it was run in this study. Section B.1 follows a single agent from the instruction to the network that it returns, through the search loop and the extraction stage. Section B.2 describes the two steps that are specific to a benchmark, namely the exclusion of the papers that report the benchmark data, which acts during the search, and the projection of the network onto the identifiers of the evaluation, which follows the extraction. Section B.3 defines the swarm and the consensus between its agents, Section B.4 analyzes how the networks of these agents differ, and Section B.5 reports the cost and the time of a network.

### B.1 From AN INSTRUCTION TO A NETWORK

An instruction consists of three prompt templates (Appendix G). The *first query* is a question that opens the search, the *loop prompt* states the scope of the network and directs the search, and the *extractor prompt* states the same scope together with the attributes to record for each interaction. The scope defines which entities can be nodes, which regulations count as interactions and which evidence is accepted. A single language model, GLM-5.3-Flash [51], performs every step of the pipeline. Planning and extraction are sampled at temperature 1.0 with no fixed seed.

### Search loop

RAGNO reaches the literature through the EMBL AI Librarian [38], a retrieval system built on Europe PMC [60]. The Librarian receives a question in natural language, rewrites it as several Europe PMC searches and retrieves the matching papers. It returns the papers in which the agent finds sentences that support the question. The relevance judgments of the Librarian are sampled at temperature 0.1. When a network is generated for a benchmark, the papers that report the data of that benchmark are removed from every response of the Librarian before RAGNO reads it (Section B.2). The loop opens with the first query and continues for five rounds. At each round RAGNO receives the loop prompt and the history of the search, that is, the queries issued so far with the passages retrieved for them. It returns the papers to keep among those just retrieved and the queries of the next round, which are of two kinds. A *context query* explores a part of the network that the evidence covers poorly, such as the partners of a molecule, a branch of the pathway or a feedback. A *specific query* asks whether and how one named entity regulates another. The planner can issue up to 16 context queries and 64 specific queries per round, so an agent sends at most 400 queries to the Librarian (plus the first query). Each query is a separate request, and its passages are judged against that question alone. The Librarian rewrites the first query as eight searches and retrieves up to 50 papers for each, a context query as four searches of up to 50 papers, and a specific query as three searches of up to 30 papers. The two kinds of query also differ in how their papers are kept. The papers returned by a context query are shown to RAGNO at the following round, and it keeps those whose passages contain an interaction within the scope of the instruction. A specific query already names the interaction, so the three papers that the Librarian ranks highest are kept without selection. After the fifth round, a last call selects among the papers of the final context queries.

### Extraction stage

Extraction starts when the search is complete. Each kept paper is processed in a separate call of the language model, which receives the extractor prompt and the passages of that paper alone, so that every interaction derives from a single source. For each interaction RAGNO returns the upstream and the downstream entity, the requested attributes (e.g., sign, mechanism) and the provenance, which consists of the PMID of the paper and the supporting sentence that the prompt requires to be copied verbatim from the passages. Interactions with the same entities and attributes are then merged into one, which keeps every supporting paper and sentence, and together they form the network of the agent.

### B.2 Benchmark-SPECIFIC STEPS

Two steps are specific to a benchmark, and they act at different points of the procedure of Section B.1. The first acts during the search loop, where the papers that report the benchmark data are withheld from the agent, and the second acts after the extraction stage, where the entity names written by the agent are mapped to the identifiers of the evaluation.

#### Held-out papers

In each benchmark, some papers report the data on which the networks are scored or the results of the benchmark itself, and an agent that read them could recover the answer directly. We listed these papers before generation and removed them from every response of the Librarian, so that they are never shown to the planner or to the extractor. The lists hold 480 papers for the ligands, 310 for the TFs and 2 for the kinase network, and each benchmark appendix describes how its list was compiled. No paper is held out for the SIGNOR pathways. The lists cannot cover later papers that restate the findings of a held-out paper, and removing papers from the search does not address what the language model retains from its training data.

#### Entity projection

RAGNO names entities as the literature does, by gene symbol, protein name, alias or family, whereas each evaluation recognizes a fixed set of identifiers. Once the network of an agent is complete, a *projection* therefore rewrites it in the terms of the benchmark before it is scored. The projection is deterministic code that uses the identifiers of the evaluation. It is specific to each analysis and is not part of RAGNO. For the kinase network (Appendix E.2), names are mapped to UniProt accessions and an interaction is kept when both of its ends are protein kinases of the benchmark. For the signaling pathways of the ligands (Appendix C.3), names are mapped to HGNC gene symbols. For the regulons (Appendix D.2), target genes are restricted to the genes measured in the KnockTF data. No projection is applied to the SIGNOR pathways, where a language-model judge compares the entities as written (Appendix F.3).

### B.3 Swarm AND CONSENSUS

A swarm is a set of agents that run the procedure of Section B.1 with the same instruction and the same settings. No information passes from one agent to another, so the agents differ only through the sampling of the language model, which leads them to different queries, papers and interactions. Every swarm of this study has five agents, and there is one swarm for each of the 291 instructions. The networks of the five agents of a swarm are merged after projection, and a merged network keeps the interactions found by at least *t* agents. As in the main text, the *union* (*t* = 1) keeps every interaction, and the *consensus* (*t >* 1, with *t* = 2 unless stated otherwise) those found by more than one agent. Where another threshold is reported, we write consensus(*t*). Two agents find the same interaction when they report the same pair of entities, in the same direction and, in the two signed benchmarks (Appendices C and D), with the same sign. A merged interaction keeps the number of agents that found it and the papers of all these agents. Merging is done by code and involves no call to the agent. The benchmark appendices report the results at every threshold. In a signed network, two agents that give the same pair opposite signs therefore do not agree. If a pair still has both signs after the threshold is applied, we keep the sign found by more agents, then the sign supported by more papers and, if the tie persists, we drop the edge.

### B.4 Variation between agents

Agents given the same instruction return different networks. We describe this variation with two analyses, computed on the interactions after projection, where one is applied, from the saved outputs and logs of the agents, over the 291 swarms of this study (Fig. 6).

The first analysis counts, for each interaction of a union, the agents that found it (Fig. 6a). On average, 50% of a union was found by one agent of five and 13% by all five. The threshold *t* = 2 for the swarm in the main was not chosen on the score of a benchmark. The interactions found by a single agent are the largest class of the union (Fig. 6a), and two is the lowest threshold that removes them. The second analysis traces why an agent lacks an interaction that another agent found. We take the paper and the sentence that support the interaction in the agents that found it and follow them through the logs of the agent that lacks it, which gives four possible outcomes (Fig. 6b): (*i*) the paper was not retrieved, (*ii*) it was retrieved by a context query but the planner did not keep it, (*iii*) it was kept but the supporting sentence was not among the passages given to the extractor, or (*iv*) the sentence was read and the interaction was not extracted. For the interactions found by one agent, the other agents had not kept the paper in 66% of cases and had read the supporting sentence without extracting the interaction in only 14%. Most of the variation therefore arises during the search, before extraction. The share lost at extraction grows with the number of agents that found the interaction and reaches 32% for those found by four.

### B.5 Cost and time

The language model is self-hosted on an NVIDIA DGX B200 and served through vLLM [61]. We counted the tokens of every call of the language model, in RAGNO and in the Librarian, and converted them into the amount that the same calls would cost at the list price of its provider (Z.ai [62], December 2026), which is 0.15 US dollars per million input tokens and 0.50 per million output tokens. On average, an agent sent about 100 queries to the Librarian out of the 401 that the search loop allows, read the passages of 120 to 470 papers, depending on the benchmark, and cost between $0.57 and $0.92 (Table 3). A swarm of five therefore cost between $2.84 and $4.62 per network, and the 1,455 agents of this study $989 in total. The Librarian accounts for 71% of this cost and input tokens for 84%, so the cost of a network is mostly that of reading the literature retrieved for it. An agent took 21 to 31 minutes on average, depending on the benchmark. We estimated the time as the sum of the durations of its Librarian queries, search loop calls and extraction. The Librarian takes between half and two thirds of this time. The swarm of five agents ran concurrently. Since the agents of a swarm can run in parallel, a swarm takes as long as its slowest agent.

**Table 3:** Resources used by one agent on one instruction. Values are means over the instructions of a benchmark and over the five agents of each swarm, with the range over single agents in square brackets. Papers are those whose passages reach the extractor. Cost is that of the same calls at the list price of the language model, and time is estimated for an agent that runs alone (see text). For the ligands, queries, cost and time include the resolution of conflicting effects (Appendix C.3).

|  | Ligand cascade | TF regulon | Kinase network | Canonical pathway |
|---|---|---|---|---|
| Instructions | 88 | 182 | 1 | 20 |
| Librarian queries | 115 | 101 | 118 | 95 |
| Papers read | 353 | 124 | 472 | 367 |
|  | [161–774] | [4–487] | [392–586] | [149–880] |
| Cost (USD) | 0.85 | 0.57 | 0.92 | 0.92 |
| Time (min) | 30 | 21 | 31 | 23 |
|  | [15–92] | [6–101] | [22–42] | [8–52] |

## C Identifying the applied ligand from transcriptional responses

This appendix details the benchmark of Section 2.3 and Fig. 3. The data, the TF activities and the baseline network are those of the benchmark published with MOON [7]. The scoring differs. MOON was designed for one genome-scale network that contains every ligand, whereas RAGNO returns one pathway for each ligand. We therefore adapted MOON in three points and applied the same variant, *adapted MOON*, to every network, OmniPath included, with one setting that differs for OmniPath (Section C.2). Section C.1 describes the published benchmark, Section C.2 the three changes, Section C.3 how the RAGNO pathways were generated and projected, Section C.4 the results at every consensus threshold, Section C.5 the case of EGF and Section C.6 the limits of the benchmark.

### C.1 The published benchmark

The benchmark asks whether a network can trace a transcriptional response back to the ligand that caused it (Fig. 7). In each experiment, cells were treated with one known ligand. TF activities are estimated from the measured expression changes and propagated upstream through the network, against the direction of its interactions, which gives a score to every node, the ligands among them. The applied ligand never enters the computation, and the network is the only input that changes.

**Figure 7:**
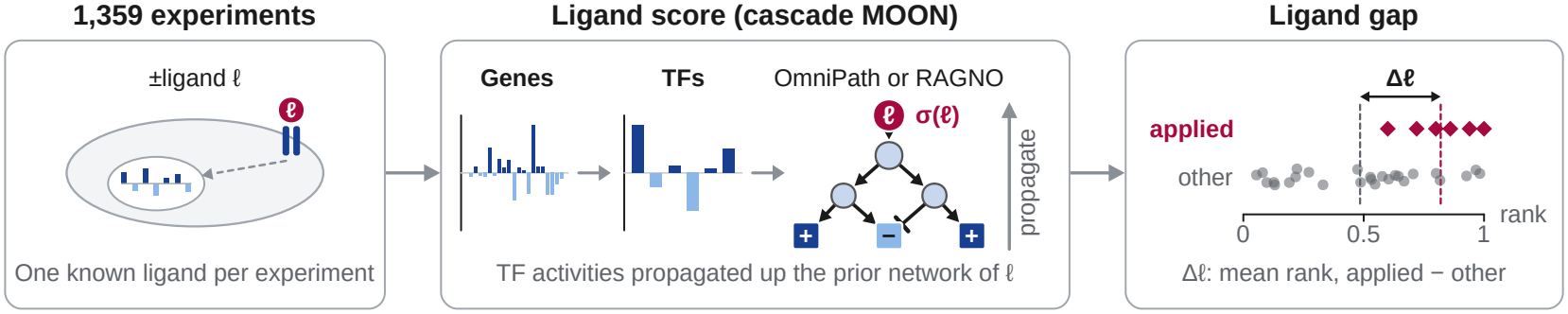
Identifying the applied ligand from the transcriptional response. In each experiment cells were treated with one known ligand, and each candidate ligand is scored by propagating TF activities, estimated from the transcriptional response, upstream through its network. The ligand gap is the mean normalized rank of a ligand in the experiments in which it was applied minus that in the others (zero at chance).

#### Data

The experiments come from CytoSig [43], a collection of transcriptomic profiles of human cells treated with cytokines, growth factors and other ligands. Dugourd et al. [7] reduced each experiment to one signature. For each gene, the signature is the difference between the mean expression of treated and control samples, divided by a smoothed standard deviation of the controls, with at least two controls required. Genes missing in more than 1,000 signatures were removed. The benchmark holds 1,359 experiments from 585 studies, as a matrix *Z* of *z*-scores for 21,448 genes, in which 18.8% of the entries *Z*_*g,e*_ are missing. Each experiment *e* has one treatment, among 94, mostly named by the gene symbol of the ligand. The number of experiments per treatment ranges from 1 to 191, with a median of 4, and the experiments cover many cell types, doses and durations. Six treatments cannot be scored with any network, because of how the benchmark labels or measures them. Four have no measured gene that represents the applied ligand, and two have a regulon in CollecTRI and are treated as TFs. Their 33 experiments stay in the benchmark, so every comparison uses all 1,359 experiments. Of the remaining 88 candidate ligands, OmniPath can score 80, and the comparison with OmniPath uses these. For seven of the other eight, no receptor of the ligand has an outgoing interaction in OmniPath, so no TF is reached, and the eighth, ANGPTL2, is not in the network. These eight can be scored only with a RAGNO pathway.

#### TF activities

The activity of a TF is inferred from the expression of its target genes, with the univariate linear model (ULM) of decoupler [10] and the regulons of CollecTRI [8]. For values *y* ∈ ℝ^*n*^ and weights *w* ∈ {−1, 0, +1}^*n*^ with Pearson correlation *r*,

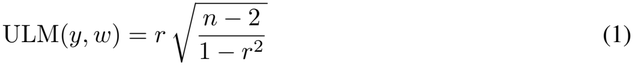

is the *t*-statistic of the slope in the regression of *y* on *w*. The activity of TF *τ* in experiment *e* is *α*_*e*_(*τ*) = ULM(*Z*_·,*e*_, *w*^*τ*^), where *w*_*g*_^*τ*^ is +1 if *τ* activates gene *g*, −1 if it represses it and 0 otherwise. The genes that are not targets of *τ* have weight zero and form the background against which its targets are compared. Activities are defined for the 772 TFs of CollecTRI with at least five measured targets. They do not depend on the network under test and are computed once for all networks.

#### Baseline network

The baseline is the prior-knowledge network of COSMOS [6, 7], a signed and directed genome-scale network of ligand–receptor interactions, intracellular signaling, transcriptional regulation and metabolism, assembled from OmniPath [17], STITCH and Recon3D. We used the version distributed with NetworkCommons [63], which has 81,789 interactions, and refer to it as OmniPath, as in the main text. We denote the network *G* = (*V, A, s*), with nodes *V*, directed interactions *A* and a sign *s*(*v, u*) ∈ {−1, +1} for the interaction from *v* to *u*, activation or inhibition. The *children* of a node are the nodes on which it acts.

#### MOON

For each experiment *e*, MOON first reduces the network to the part that the experiment can inform. Nodes whose gene is not measured in *e* are removed. The TFs with an activity that remain in the network become the inputs *I*_*e*_, and nodes with no directed path to an input are removed. Nodes with identical signed children are merged, so that redundant nodes count once. We write *A*_*e*_ for the interactions of the reduced network. MOON then scores the reduced network layer by layer, starting from the TFs. The first layer, *F*_0_ = *I*_*e*_, carries the activities, *σ*_*e*_(*τ*) = *α*_*e*_(*τ*). Layer *F*_*k*+1_ contains the nodes not yet scored that act on at least one node of *F*_*k*_. Each of them is scored with the same linear model, applied one step upstream,

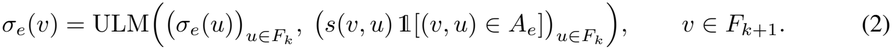

The scores of layer *F*_*k*_ take the place of the expression values, and the signs of the interactions from *v* into that layer take the place of the regulon. Once a node is scored, its outgoing interactions are removed. Every node therefore receives one score, at the layer given by its shortest distance to a TF, and at most ten layers are computed. A final loop enforces sign coherence. An interaction from a scored TF *τ* to a target gene *g* is removed when 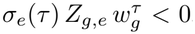, that is, when the score of the TF, the sign of its regulation and the measured change of the target disagree. The scores are then computed again on the remaining network, up to ten times.

#### Ligand gap

Within an experiment, the scored nodes other than the inputs are ranked from the lowest to the highest score. The normalized rank of node *v* is *q*_*e*_(*v*) = rank *σ*_*e*_(*v*)*/N*_*e*_, where *N*_*e*_ is the number of ranked nodes. For a ligand *ℓ*, let 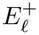 be the experiments in which *ℓ* was applied and scored, and 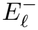 those in which another ligand was applied and *ℓ* is scored. The *ligand gap* is

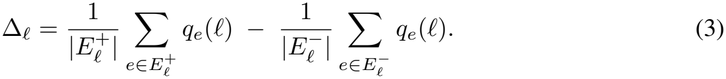

It is positive when the ligand ranks higher in the experiments where it was applied than in the others. Subtracting the mean rank in the other experiments removes the advantage that a ligand owes to its position in the network, whatever the data.

### C.2 Adapted moon

RAGNO returns, for each ligand, a signaling pathway of a few hundred interactions, from the receptors of the ligand to the TFs. The baseline is one network of 81,789 interactions that contains all ligands. To compare the two, each ligand must be scored on its own pathway, and scores obtained from networks of such different sizes must be comparable. Three properties of MOON prevent this. Adapted MOON changes the statistic that scores a node, the part of the network that a score reads and the pool in which a ligand is ranked. Everything else follows MOON, apart from two details given at the end of this section.

#### The statistic that scores a node

The linear model of Eq. 1 compares the children of a node with the other nodes of the same layer. It is meaningful when the layer holds many nodes, most of which are not children of the node being scored. A layer of OmniPath holds thousands of nodes. A layer of a pathway holds a handful, and a node often has few children, so the regression has few residual degrees of freedom or none. The background also consists of nodes on which the scored node does not act, so the score of a ligand changes with parts of the network outside its own pathway. Adapted MOON therefore scores a node with a signed mean, that is, the mean of the scores of its children, each taken with the sign of the interaction. The signed mean is already an option of the published implementation of MOON. It uses only the children of a node. It therefore needs no background, is defined for a node with a single child and makes the score of a ligand independent of everything outside its pathway. Unlike a *t*-statistic, a mean depends on the scale of its inputs, and an experiment with a globally strong response would return larger scores than one with a weak response. The TF activities are therefore centered and scaled within each experiment, before they are propagated. We write 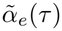 for the standardized activity. This step does not depend on the network.

#### The part of the network that a score reads

In MOON a node is scored from the layer immediately below it, and its outgoing interactions are then removed. Its score therefore depends only on its shortest routes to the TFs (Fig. 8a). This is by design, since MOON scores a node from its most direct TF targets to capture early effects [7]. In the OmniPath network, short routes are common, and a ligand often lies two steps above the TFs. In a pathway, most interactions are then not read. In the EGFR pathway of SIGNOR [2], for instance, the score of EGF depends on its interaction with EGFR and on the TFs that EGFR regulates directly. The route through GRB2, SOS1, RAS, RAF, MEK and ERK to ELK1 contributes nothing, and the same applies to the RAGNO pathways. In our variant of MOON a node is scored from all its children. The score of node *v* in experiment *e* is

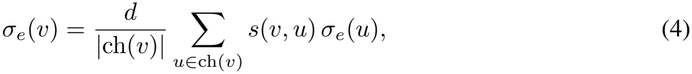

where ch(*v*) is the set of children of *v* and *d* is a decay between 0 and 1. The TFs keep their standardized activities, 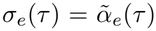. Signaling networks contain feedback loops, in which the score of a node depends on itself through its descendants, so the scores are computed jointly. Eq. 4, written for every node, is a system of linear equations, and its solution is unique because every node reaches a TF. The score of a ligand is thus a weighted sum of TF activities. Each route from the ligand to a TF contributes the product of its signs, divided at every node by the number of its children and multiplied by *d* at every step (Fig. 8b). Its weight falls with its length and with the branching along it, so, at equal branching, the TFs closest to the ligand weigh most. This keeps the premise of MOON, that the nearest TFs are the most informative, without discarding the others. All analyses use *d* = 0.5, which halves the contribution of a TF at each additional step. The value was fixed before any comparison and was not tuned. Section C.4 repeats the scoring with *d* = 0.25, 0.75 and 1. One setting differs between the two priors. A RAGNO pathway is generated for its ligand, so by design all its routes are read. For OmniPath we kept the cutoff that MOON applies in practice, and a score reads only the routes that reach a TF within *K* = 6 hops. Section C.4 also reports OmniPath without this cutoff.

**Figure 8:**
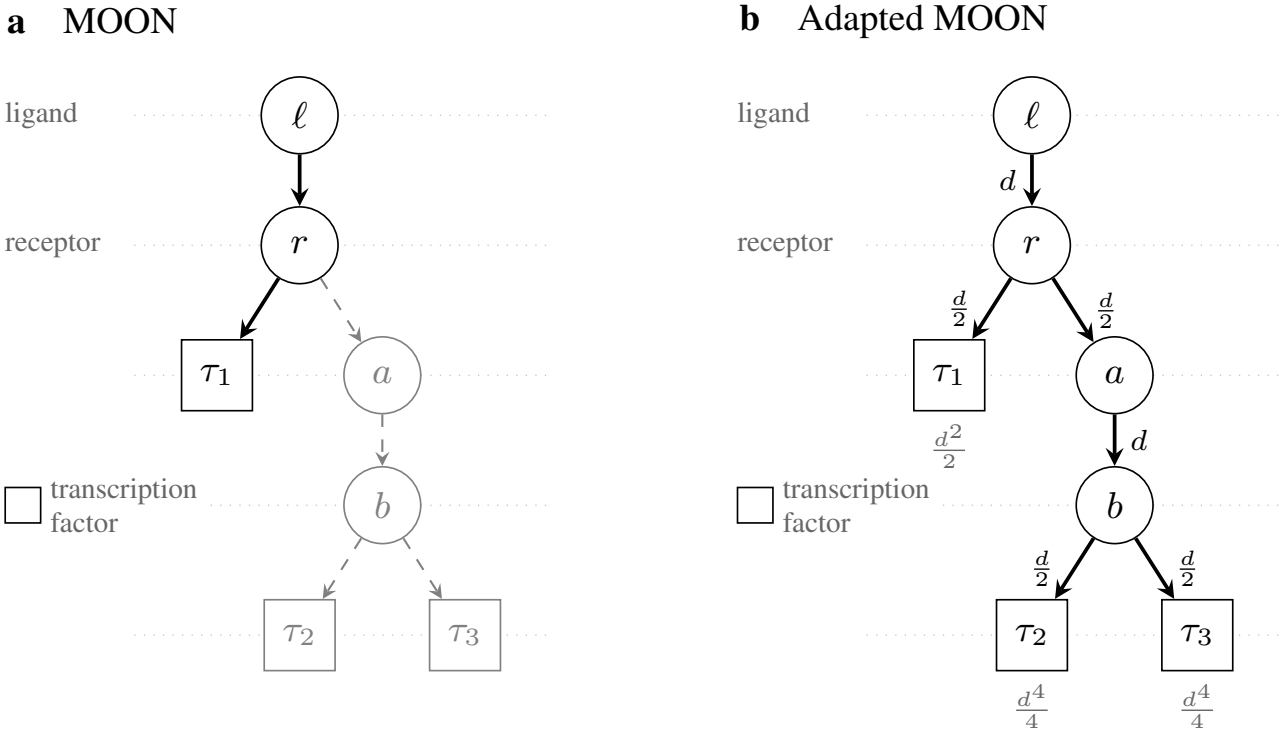
What the score of a ligand reads. A toy pathway in which the ligand *ℓ* activates the receptor *r*, which activates the TF *τ*_1_ directly and *τ*_2_ and *τ*_3_ through *a* and *b*. (a) MOON scores each node from its shortest route to a TF, so *r* is scored from *τ*_1_ and the branch through *a* and *b* (dashed) is not read. (b) Adapted MOON scores each node as the mean of its children, multiplied by the decay *d* at each step (edge labels), so every route contributes. The weight of each TF in the score of *ℓ* is shown below it, and 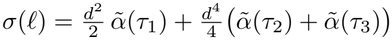.

**Figure 9:**
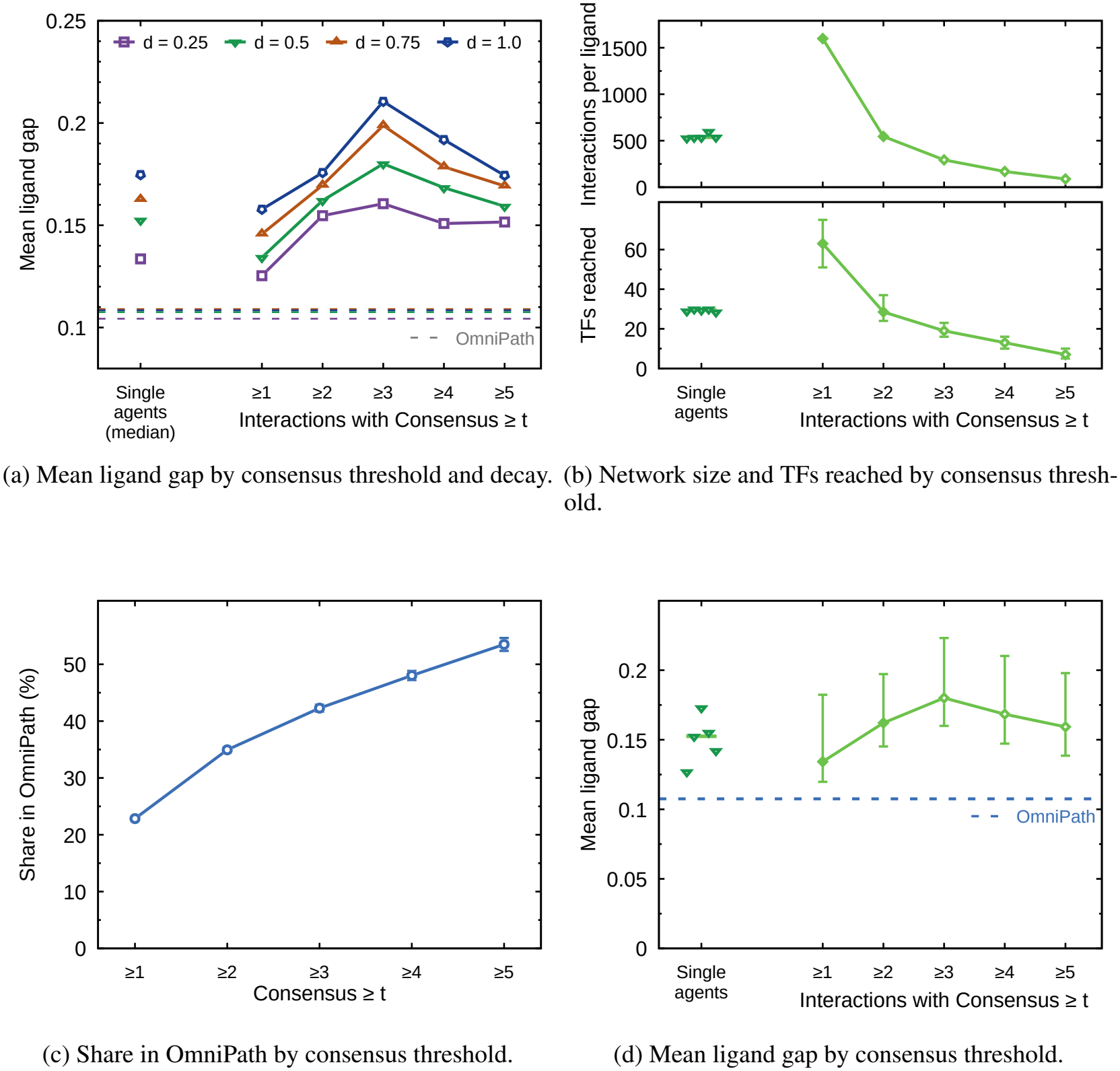
Score, size and overlap with OmniPath of the RAGNO pathways at every consensus threshold. Each panel shows the networks that keep, for each ligand, the interactions found by at least *t* of the five agents. (a) Mean ligand gap over the 80 ligands at four values of the decay *d* of adapted MOON, with the median of the five single agents. Dashed lines give OmniPath at each decay. (b) Interactions per ligand (top) and TFs reached from the ligand (bottom), as medians over the ligands, with the five single agents (triangles). Error bars are interquartile ranges over the ligands. (c) Share of the interactions that is present in OmniPath with the same sign, with Wilson 95% intervals. (d) Mean ligand gap over the 80 ligands with *d* = 0.5, with the five single agents (triangles; the horizontal tick is their median). Error bars are 95% intervals from the bootstrap over studies, and the dashed line gives OmniPath. Filled markers are the union (*t* = 1) and the consensus (*t* = 2).

#### The pool in which a ligand is ranked

MOON ranks a ligand among all the scored nodes of its network, about 4,000. Normalized ranks over pools of such different sizes are not comparable. Adapted MOON keeps the ligand gap of Eq. 3 and ranks each ligand among the candidate ligands. Each candidate is scored on the network that the prior under test assigns to it. For a RAGNO prior this is the pathway of the ligand, and for OmniPath it is the related subnetwork. The question is then the same for a network of any size, namely which of the candidate ligands was applied. Scores of different ligands are not directly comparable, because the spread of a score depends on the shape of the network above the TFs. A ligand that reaches a single TF in a few steps has scores that vary widely between experiments, and a ligand that averages twenty TFs through longer routes has scores with a much smaller spread. Ranked as they are, the first would fall at the top or at the bottom of every experiment and the second in the middle, whatever ligand was applied. Therefore, the scores of each ligand are centered and scaled across the experiments in which it is scored, separately for each prior.

This step does not use the treatments. A ligand with fewer than three scores is left unscored. Within each experiment, the candidate ligands are ranked by their standardized score, and the normalized rank of a ligand is its rank divided by the number of candidates. A ligand enters the ranking of an experiment only if every prior under comparison scores it there, so that all priors are compared on the same candidates in the same experiments. An experiment with fewer than two candidates is not ranked. The score of a prior is its *mean ligand gap*, in which each ligand counts once, so that ligands with many experiments do not dominate. It is about zero at chance.

#### What is unchanged

The TF activities are those of the published benchmark, the network is reduced in the same way to the nodes measured in each experiment, and the coherence loop is kept. Two details were adapted. Nodes with identical children are not merged, because merging would change how often they count in the mean of their parents. A complex that contains TF subunits is linked to each subunit with an activity, because CollecTRI names TFs as single genes and a pathway that ends on a complex would otherwise have no input. This rule applies to every network, OmniPath included. A ligand has no score in an experiment in which it is not measured, reaches no TF or is itself an input TF, and missing scores are never imputed.

#### Uncertainty

The published implementation reports a standard error of the gap that treats the experiments as independent. The experiments of one study, however, share cells, platform and laboratory, so we resampled whole studies. Each of 2,000 bootstrap resamples draws the 585 studies with replacement and recomputes every ligand gap and their mean. A ligand none of whose applied studies is drawn has no gap in that resample and is left out of its mean. Intervals are the 2.5th and 97.5th percentiles. The same resamples serve every prior, so the difference between two mean ligand gaps is paired and has its own interval. The *p*-values of the main text are two-sided and use the same resamples. For the difference *δ* between two mean ligand gaps,

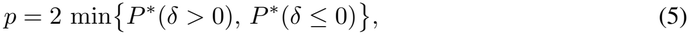

where *P* ^*^ is a fraction of the resamples. The *p*-value is thus twice the smaller fraction of resamples that falls on one side of zero, and with 2,000 resamples its smallest nonzero value is 0.001. For a single mean ligand gap, as for the eight ligands that OmniPath cannot score, the same formula applies with the gap in place of the difference.

### C.3 ragno pathways as priors

RAGNO ran with the settings of Appendix B and the prompts of Appendix G.3, once for each of the 88 ligands. The instruction admits every type of molecular entity and requires a sign for each interaction, that is, whether the upstream entity up-regulates or down-regulates the activity of its target. Interactions are extracted one paper at a time, so the same pair of entities can be recorded with both signs. This benchmark needs one sign per pair, because a wrong sign on one step reverses every route below it. Each agent therefore resolved its conflicts in two stages. In the first, for each pair of names recorded with both signs, the agent ran a further literature search and kept the interactions of one sign, decided from the conflicting interactions and the retrieved passages, following existing approaches [64]. The second followed the projection described below, where interactions written under different names, such as SHP2 and PTPN11, can fall on the same pair of genes with opposite signs. Each such conflict was resolved without a new search, from the interactions involved and the passages already read for the papers that they cite. Over the five agents and the 88 ligands, the first stage concerned 2,591 pairs, and the second 591 pairs. A single pair still had both signs after the two stages, and took the sign with more supporting records.

#### Held-out papers

RAGNO must not read the papers that report the experiments of the benchmark. Each of the 585 studies is identified by its accession in GEO or ArrayExpress. We collected the publications that these repositories link to the studies, for all studies and not only for those of the candidate ligands. This gave 478 papers, to which we added the two articles that define the benchmark [7, 43]. The 480 papers were removed from every literature search, whichever ligand was being generated (Appendix B.2). The list covers the papers that the repositories declare, which makes it reproducible but not exhaustive. No publication is linked to 110 of the studies, and papers by third parties that reuse these data are not identified.

#### Entity projection

The scoring recognizes only the identifiers of the expression data and of the baseline network, which are HGNC gene symbols. A node under any other name would be removed, and every route through it would be broken. Each name written by RAGNO was therefore mapped to a gene symbol through the approved, previous and alias symbols of HGNC, after normalizing common spelling variants, and only when all its matches point to a single gene. The literature often names a family or a complex and not its members. For these names we used the entity vocabulary of SIGNOR, which lists families and complexes with their members. A family was replaced by its members, each of which inherits its interactions, and a complex was kept as a single node. Small molecules became metabolite nodes. The same rules were applied to every network scored in this benchmark.

#### Swarm

Each of the five agents of the swarm ran over all ligands and returned one sign per pair. For each ligand, the five projected pathways were merged as described in Appendix B.3. Agreement is counted on signed interactions, and the threshold is applied first, so a sign found by fewer than *t* agents is removed without a conflict. For a pair that still had both signs, we kept the sign found by more agents, then the sign supported by more papers and, if the tie persisted, we drop the edge. Over the 88 ligands, such pairs were 1,263 among the 148,536 interactions of the union (0.9%) and 102 among the 50,993 of the consensus (0.2%), and the last rule decided 397 and 11 of them. No pair can have both signs for *t* ≥ 3, because each agent gives one sign per pair.

### C.4 extended results

Scores are mean ligand gaps with *d* = 0.5, and with the cutoff *K* = 6 for OmniPath, unless stated otherwise, and the values in parentheses are 95% intervals from the bootstrap over studies. For single agents we give the median over the five agents, with their range. Sizes are medians over the ligands. Table 4 gives the values behind Fig. 3b, Table 5 those behind Fig. 9 and Table 7 those behind Fig. 3c.

**Table 4:** Mean ligand gap and networks’ size. The difference is taken from OmniPath. Values in parentheses are 95% intervals from the bootstrap over studies, paired for the differences. For RAGNO (5 runs), values are medians over the five agents, with their range in square brackets. *Network* counts the interactions of the complete network for OmniPath and of the pathway of one ligand for RAGNO. *Scored* counts the interactions on which a ligand is scored. Both are medians over the ligands.

|  | All ligands (80) |  | More than five studies (25) |  | Interactions |  |
| Network | Mean gap | Difference | Mean gap | Difference | Network | Scored |
|---|---|---|---|---|---|---|
| OmniPath | 0.108<br>(0.079–0.147) | – | 0.139<br>(0.113–0.173) | – | 81,789 | 4,776 |
| RAGNO (5 runs) | 0.152<br>[0.127–0.173] | 0.045<br>[0.019–0.065] | 0.235<br>[0.212–0.262] | 0.096<br>[0.073–0.123] | 536 | 235<br>[227–279] |
| RAGNOs (consensus) | **0.162**<br>(0.145–0.197) | **0.054**<br>(0.019–0.094) | **0.257**<br>(0.232–0.284) | **0.118**<br>(0.082–0.148) | 546 | 269 |
| RAGNOs (union) | 0.134<br>(0.120–0.182) | 0.026<br>(−0.002–0.075) | 0.239<br>(0.212–0.273) | 0.100<br>(0.062–0.135) | 1,598 | 771 |

**Table 5:** Score, size and overlap with OmniPath at every consensus threshold. Mean ligand gap over the 80 ligands, interactions of the pathway of a ligand, CollecTRI TFs that the ligand reaches, and share of the interactions that are present in OmniPath with the same sign. Values in parentheses are 95% intervals from the bootstrap over studies. For RAGNO (5 runs), values are medians over the five agents, with the range of the gap in square brackets.

| Network | Mean gap | Interactions | TFs reached | In OmniPath |
|---|---|---|---|---|
| RAGNO (5 runs) | 0.152<br>[0.127–0.173] | 536 | 29 | 30% |
| RAGNOs (union), *t* = 1 | 0.134<br>(0.120–0.182) | 1,598 | 63 | 23% |
| RAGNOs (consensus), *t* = 2 | 0.162<br>(0.145–0.197) | 546 | 28 | 35% |
| consensus(3) | 0.180<br>(0.160–0.223) | 294 | 19 | 42% |
| consensus(4) | 0.168<br>(0.147–0.210) | 168 | 13 | 48% |
| consensus(5) | 0.159<br>(0.139–0.198) | 88 | 7 | 53% |

Over the 80 ligands, OmniPath scored 0.108 and the consensus 0.162, a paired difference of 0.054 (0.019–0.094; *p* = 0.001). Single agents scored 0.152 (0.127–0.173) and the union 0.134, whose difference from OmniPath, 0.026 (−0.002 to 0.075; *p* = 0.066), includes zero. The union scored 0.028 below the consensus (−0.046 to 0.006; *p* = 0.12). On the 25 ligands with more than five studies, OmniPath scored 0.139, the consensus 0.257, single agents 0.235 and the union 0.239, and the difference between the consensus and OmniPath was 0.118 (0.082–0.148; *p <* 0.001). The consensus has the size of a single agent, with 546 interactions and 28 TFs reached against 536 and 29, and scored above four of the five agents. The union has 1,598 interactions and reaches 63 TFs. In OmniPath a ligand reaches a median of 474 TFs within the cutoff. These sizes are those of the pathway of one ligand, whereas OmniPath serves every ligand. Together, the 80 consensus pathways hold 13,300 distinct interactions, against the 81,789 of OmniPath.

Across thresholds, the mean ligand gap was 0.134, 0.162, 0.180, 0.168 and 0.159 for *t* = 1 to 5 (Fig. 9d). It was highest at consensus(3), whose difference from OmniPath was 0.073 (0.043–0.115), and the intervals of consensus(2) to consensus(5) overlap. On the 25 ligands with more than five studies, consensus(3) scored 0.254 (0.228–0.285). The threshold *t* = 2 of the main text was set for all benchmarks (Appendix B.4) and is not the most favorable one here. The share of interactions present in OmniPath with the same sign rose with the threshold, from 23% for the union to 35%, 42%, 48% and 53% for *t* = 2 to 5 (Fig. 9c). At *t* = 2, 65% of the interactions are thus absent from OmniPath with that sign, and 47% at *t* = 5. This benchmark has no experimental reference for single interactions, so presence in OmniPath measures what is already curated and not what is correct. With *d* = 0.25, 0.5, 0.75 and 1, OmniPath scored 0.104, 0.108, 0.109 and 0.108, the consensus 0.155, 0.162, 0.170 and 0.176, and consensus(3) 0.161, 0.180, 0.199 and 0.211 (Fig. 9a). The difference between the consensus and OmniPath ranged from 0.050 to 0.067, with intervals that exclude zero at every decay. The median single agent and the merged networks at every threshold were above OmniPath at every decay, and consensus(3) was the highest at every decay. Without the cutoff, OmniPath scored 0.111 on the 80 ligands and 0.142 on the 25, against 0.108 and 0.139 with *K* = 6 (Table 6). A ligand was then scored on a median of 38,248 interactions of OmniPath, against 4,776. The differences of the RAGNO networks from OmniPath changed by at most 0.004. The eight ligands that OmniPath cannot score were ranked among the 88 candidates, in runs without OmniPath (Table 7). Over the eight, the mean ligand gap was 0.141 for the union (0.003–0.271; *p* = 0.048) and 0.030 for the consensus (−0.108 to 0.138; *p* = 0.75). Most of this difference comes from CCL28, which has two experiments and a ligand gap of −0.410 with the consensus and 0.346 with the union. Its score depends mostly on the TFs that the ligand regulates directly, RXRA in the consensus, to which the union adds STAT3, found by a single agent, which drives the difference.

**Table 6:** Effect of the cutoff on the comparison with OmniPath. OmniPath scored with the cutoff *K* = 6 used in all analyses, and with no cutoff, where a score reads every route to a TF. The RAGNO networks are scored without cutoff in both cases. Values in parentheses are 95% intervals from the bootstrap over studies. Scored interactions are medians over the 80 ligands, and with *K* = 6 they range from 1,312 to 7,785 across ligands.

|  | All ligands (80) |  | More than five studies (25) |  |
|  | *K* = 6 | No cutoff | *K* = 6 | No cutoff |
|---|---|---|---|---|
| OmniPath, mean gap | 0.108<br>(0.079–0.147) | 0.111<br>(0.083–0.150) | 0.139<br>(0.113–0.173) | 0.142<br>(0.115–0.176) |
| Difference from OmniPath |  |  |  |  |
| RAGNO (5 runs) | 0.045 | 0.041 | 0.096 | 0.093 |
| RAGNOs (consensus) | 0.054 | 0.051 | 0.118 | 0.115 |
| RAGNOs (union) | 0.026 | 0.023 | 0.100 | 0.097 |
| OmniPath, scored interactions | 4,776 | 38,248 |  |  |

**Table 7:** Ligand gap of the eight ligands that OmniPath cannot score. Each ligand is ranked among the 88 candidates, in runs without OmniPath. For RAGNO (5 runs), values are means over the five agents. The last rows give the mean over the eight ligands, with its 95% interval from the bootstrap over studies, and the two-sided *p*-value of the test that this mean differs from zero.

| Ligand | Experiments | Studies | RAGNO (5 runs) | RAGNOs (consensus) | RAGNOs (union) |
|---|---|---|---|---|---|
| IL17A | 16 | 10 | 0.131 | 0.171 | 0.161 |
| TNFSF12 | 15 | 4 | 0.291 | 0.334 | 0.447 |
| IL36A | 4 | 2 | 0.028 | 0.103 | −0.037 |
| CCL28 | 2 | 2 | −0.032 | −0.410 | 0.346 |
| IL17C | 2 | 1 | 0.248 | 0.269 | 0.347 |
| IL25 | 2 | 1 | 0.025 | −0.171 | −0.084 |
| TNFSF9 | 2 | 1 | 0.149 | 0.253 | 0.280 |
| ANGPTL2 | 1 | 1 | −0.245 | −0.313 | −0.333 |
| Mean |  |  | 0.074<br>(−0.018–0.150) | 0.030<br>(−0.108–0.138) | 0.141<br>(0.003–0.271) |
| *p*-value |  |  | 0.11 | 0.75 | 0.048 |

The two analyses of Appendix B.4 were repeated on the 88 ligands (Fig. 10). The five pathways of a ligand hold together about 1,700 distinct interactions on average (148,536 over the 88 ligands). Of the union of a ligand, a median of 65% was found by one agent, 16% by two, 8% by three, 5% by four and 5% by all five (Fig. 10a). Of the pathway of a single agent, 39% was found by no other agent. For the interactions found by one agent, the other agents had not retrieved the supporting paper in 72% of cases, had retrieved it without keeping it in 4%, had kept it without the supporting sentence among the passages in 17%, and had read the sentence without extracting the interaction in 7% (Fig. 10b). For the interactions found by four agents, these shares were 19%, 3%, 44% and 34%.

**Figure 10:**
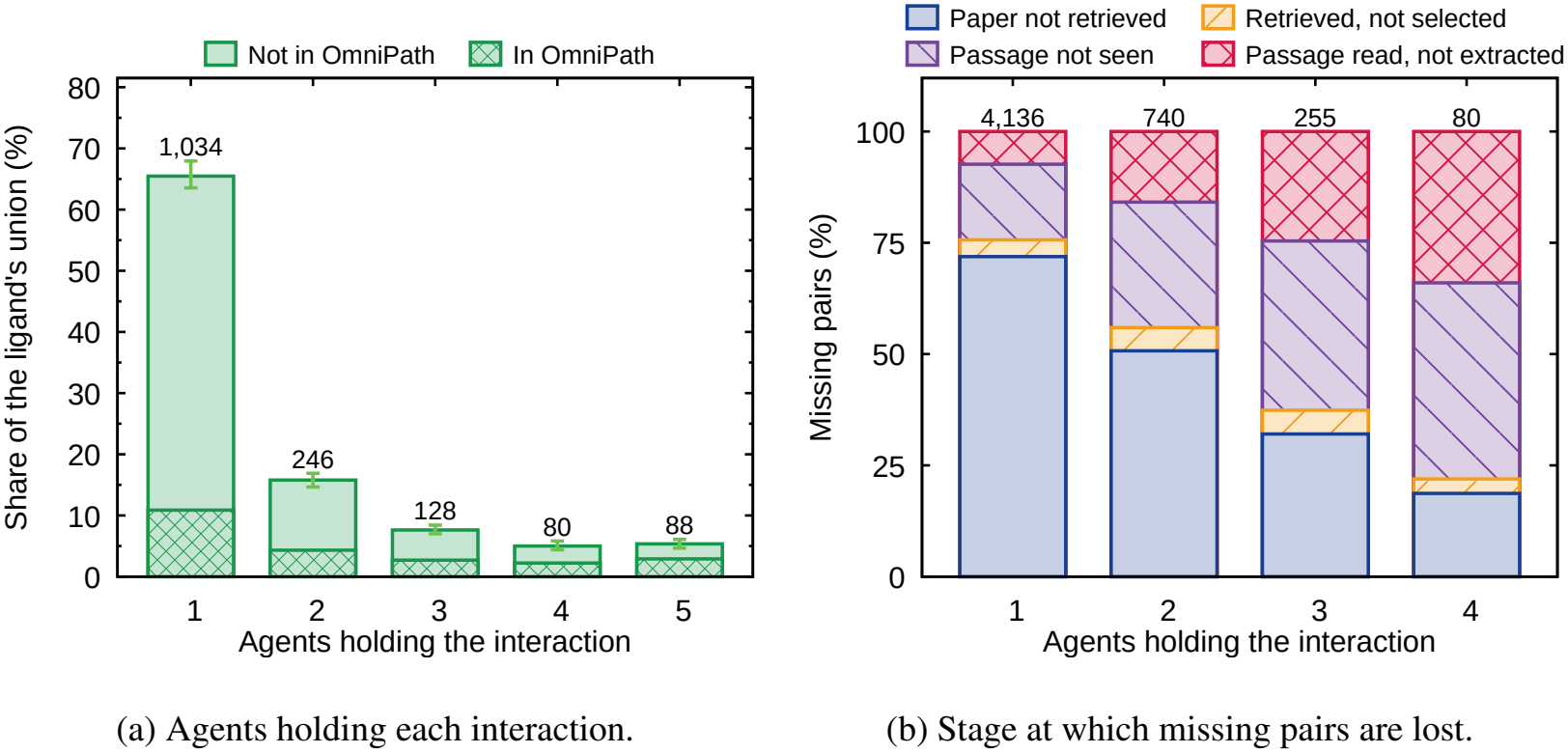
Variation between the five agents of a swarm, for the 88 ligands. (a) Share of the union of the five pathways of a ligand found by exactly one to five agents. Bars are medians over the ligands and whiskers are interquartile ranges. The median number of interactions per ligand is given above each bar, and the hatched part is in OmniPath. (b) For each interaction and each agent that lacks it (a missing pair), the last stage that the agent reached with the evidence supporting the interaction in the other agents. Bars group the missing pairs by the number of agents that hold the interaction, and the median number of pairs per ligand is given above each bar.

### C.5 The case of egf

EGF is one of the 80 ligands, with 47 experiments from 21 studies. Between the consensus and consensus(3) its ligand gap falls by 0.326 (95% interval of the paired difference, 0.228 to 0.407), the largest fall among the 25 ligands with more than five studies and the third largest among the 80, over which the median difference is about −0.015. We followed EGF across the networks of the swarm, to show which interactions its score reads and what the threshold does to them (Table 8, Fig. 11). The case is an extreme one, chosen to expose a mechanism. It describes how adapted MOON reads a network. On EGF, the paired difference between the consensus and the union has a 95% interval of −0.040 to 0.209, and that between the consensus and OmniPath of −0.025 to 0.198.

**Table 8:** Ligand gap of EGF and size of its network. EGF has 47 experiments from 21 studies. Values in parentheses are 95% intervals from the bootstrap over studies. For RAGNO (5 runs), values are medians over the five agents, with their range in square brackets. The AUROC measures how well the score of EGF separates the experiments in which EGF was applied from the others. *Children* are the nodes on which EGF acts, interactions are counted after the projection, and TFs are those of CollecTRI that can be reached from EGF. For OmniPath, TFs are counted within the cutoff *K* = 6 on the complete network, before its reduction to the nodes measured in an experiment.

| Network | Ligand gap | AUROC | Children | Interactions | TFs reached |
|---|---|---|---|---|---|
| OmniPath | 0.184<br>(0.074–0.286) | 0.652 | 11 | 81,789 | 489 |
| RAGNO (5 runs) | 0.131<br>[−0.039–0.251] | 0.623<br>[0.519–0.744] | 7<br>[6–9] | 1,040<br>[787–1,287] | 46<br>[32–60] |
| RAGNOs (union), *t* = 1 | 0.171<br>(0.094–0.249) | 0.675 | 29 | 3,071 | 83 |
| RAGNOs (consensus), *t* = 2 | **0.267**<br>(0.154–0.349) | 0.730 | 4 | 1,017 | 47 |
| consensus(3) | −0.059<br>(−0.139–0.011) | 0.521 | 1 | 568 | 30 |
| consensus(4) | −0.062<br>(−0.137–0.018) | 0.521 | 1 | 350 | 24 |
| consensus(5) | −0.068<br>(−0.142–0.002) | 0.514 | 1 | 174 | 14 |

**Figure 11:**
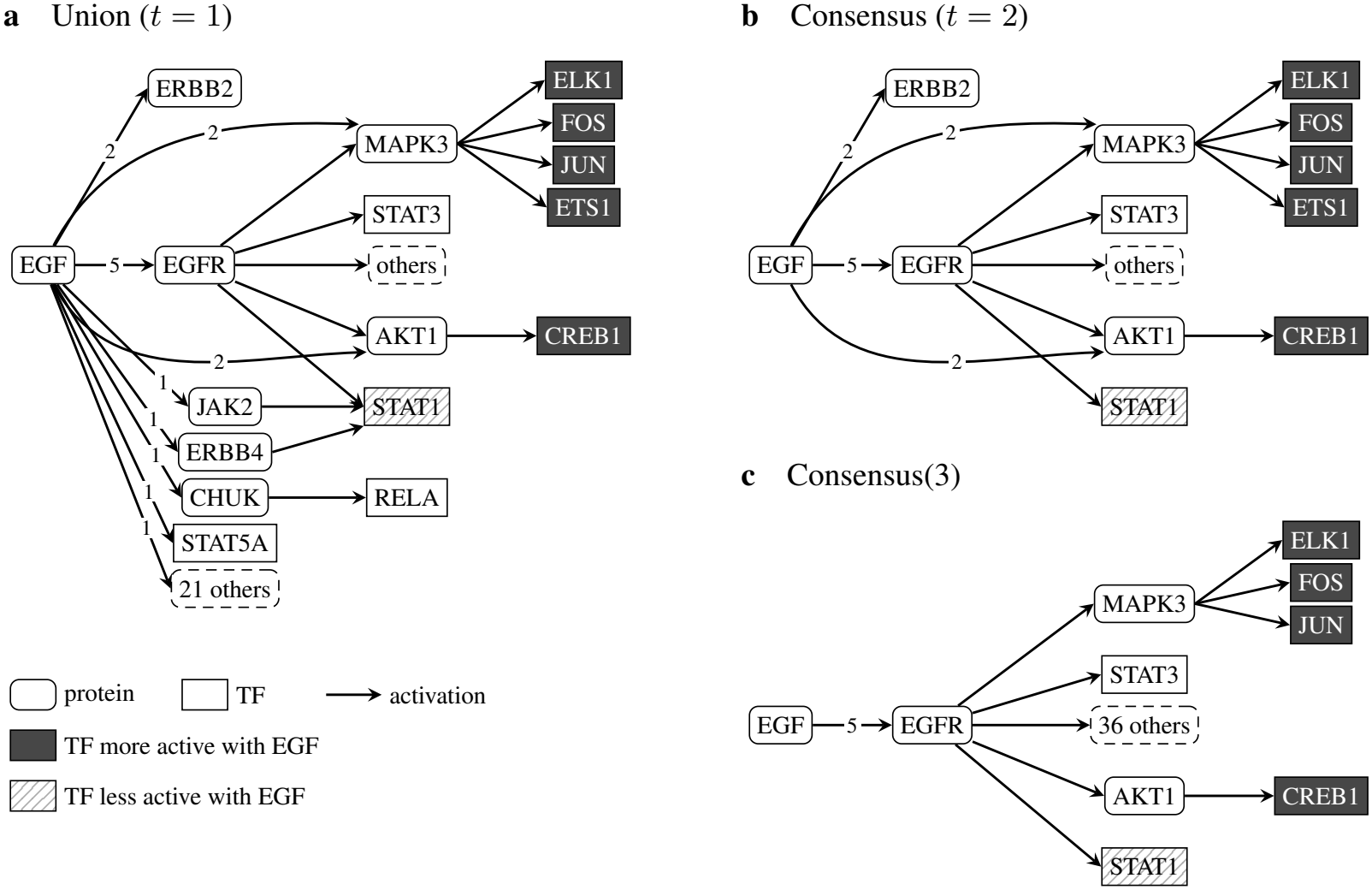
What the score of EGF reads at three consensus thresholds. The interactions between EGF and the TFs discussed in the text, with genes named as after the projection. Numbers give the agents that found each interaction from EGF. (a) In the union EGF acts on 29 nodes. Of the 25 found by a single agent, the four whose removal raises the AUROC most are drawn with their targets, and the other 21 are grouped. (b) The consensus keeps four children, and MAPK3 and AKT1 place five of the TFs more active with EGF two interactions from the ligand. (c) From consensus(3) onward EGF acts on EGFR alone, and MAPK3 and AKT1 are two of the 40 children of EGFR. Dashed nodes group the children that are not drawn. Of the targets of MAPK3 and AKT1, only the TFs more active with EGF and found by at least two agents are drawn.

#### The response to EGF

A network identifies EGF when the TFs that it places close to the ligand respond to EGF and not to the other ligands. We compared the standardized activity of each TF between the 47 EGF experiments and the others, and call a TF more active, or less active, with EGF when the two means differ by at least one and most of the 21 studies agree on the direction. The more active TFs include those downstream of ERK, among them ELK4, ETS1, SRF, ELK1, CREB1, JUN and FOS, with differences from 2.00 to 1.00, in 15 to 19 studies. The less active are STAT1 and the interferon regulatory factors IRF9, IRF2, IRF1 and IRF3, with differences from −2.26 to −1.13, in 18 to 20 studies, because many of the other experiments apply interferons or TNF.

#### What the score reads

In adapted MOON the score of a node is the mean of the scores of its children, multiplied by *d* (Eq. 4). The contribution of a TF to the score of EGF is therefore divided, at every node of its route, by the number of children of that node. The score depends mostly on how many children EGF has and on the TFs within a few interactions of it, and the networks of the swarm differ in both (Fig. 11).

In the union EGF has 29 children, 25 of them found by a single agent, and, before the reduction to the measured nodes, each child weighs *d/*29 in its score. The gap is 0.171 and the AUROC 0.675. To find the interactions responsible, we removed the interactions of the union one at a time and scored the network again. The five whose removal raises the AUROC most are EGF→JAK2 and EGF→STAT5A (to 0.722), JAK2→STAT1 (0.699), EGF→CHUK and EGF→ERBB4 (0.695). Four of the five start from the ligand and were found by a single agent, a different one for each. They give weight to STAT1, which is less active with EGF, and to STAT5A and RELA, which are neither more nor less active by the criterion above. Without the five, the AUROC of the union is 0.833. The consensus removes the 25 children found by a single agent and leaves EGF with four, namely EGFR, found by all five agents, and ERBB2, MAPK3 and AKT1, each found by two. Each child now weighs *d/*4. MAPK3 acts on ELK1, FOS, JUN and ETS1, and AKT1 on CREB1, so five of the TFs more active with EGF lie two interactions from the ligand. AKT1 also inhibits FOXO4, which is lower in the EGF experiments (−0.87, in 14 studies) without meeting the criterion. The gap rises to 0.267, above that of each of the five agents, and the AUROC to 0.730. No interaction from EGF other than EGF→EGFR was found by three agents. From consensus(3) onward EGF has a single child, and its score is that of EGFR multiplied by *d*. EGFR has 40 children at this threshold, MAPK3 and AKT1 among them, so the targets of ERK are still three interactions from the ligand. Their weight, however, is spread over the 40 children. Each child of EGFR enters the score of EGF with *d*^2^*/*40, against *d/*4 for MAPK3 and AKT1 in the consensus. On the network before its reduction to the measured nodes, the largest weights fall on STAT3, YAP1 and STAT1. STAT3 and YAP1 differ little between the EGF experiments and the others (0.39 and −0.26), and STAT1 is less active with EGF. The gap is −0.059, with an interval that includes zero, and the AUROC 0.521, so the score of EGF no longer separates the experiments in which EGF was applied from the others. Restoring single interactions to consensus(3) confirms this reading. EGF→MAPK3 alone raises the AUROC from 0.521 to 0.725, EGF→AKT1 to 0.663 and EGF→ERBB2 to 0.559. The order of the three networks does not depend on the decay. With *d* = 0.25, 0.5, 0.75 and 1, the gap of EGF is 0.120, 0.171, 0.182 and 0.163 with the union, 0.298, 0.267, 0.237 and 0.201 with the consensus, and −0.073, −0.059, −0.042 and −0.039 with consensus(3). The effect comes from the number of children over which a score is averaged, which the decay does not change.

#### Agreement at different levels of detail

EGF→MAPK3 and EGF→AKT1 are not direct interactions. Each summarizes the route from the ligand to a kinase, as the literature often states it. One of the two agents, for instance, derived EGF→MAPK3 from the sentence “Epidermal growth factor phosphorylates only Thr71 via extracellular signal-regulated kinase (ERK)1/2” (PMID 37955015). The instruction excludes such interactions, since an effect stated without its intermediate steps supports no interaction and the interactions of the ligand should reach only the entities on which it acts directly (Appendix G.3). The extractor recorded them nonetheless, and most of the 29 children of EGF in the union are not its receptors. The agents agree that EGF activates ERK and AKT, but they state it at different points. From the ligand, single agents also wrote interactions toward MAPK1, MAPK7 and MAP2K1. From the receptor, EGFR→MAPK3 was found by at least three agents. The route through the adaptors (EGFR, GRB2, SOS1, HRAS, RAF1, MAP2K1 and MAPK3, to ELK1) is also present at every threshold. Consensus counts identical signed interactions, and it therefore underestimates the agreement between agents that state the same knowledge.

#### What the case shows

On EGF, the score depends on the TFs that a network places close to the ligand and not on the wiring of the intermediates, since a summary interaction from the ligand to a kinase weighs more than the complete route through the adaptors. The same kind of interaction lowers the score in the union and raises it with the consensus. What separates the two groups is the agreement of two agents. The case therefore concerns the scoring as much as the networks (Section C.6), and it is not typical. Over the 80 ligands, consensus(3) scored above the consensus for 46 and below it for 34. The gap of one ligand can depend on a few interactions, which is why the comparison between networks rests on the mean over the ligands.

### C.6 limitations

Most limits are those of the benchmark and not of the networks under test. The score of a ligand is the TF signature that its network implies, read on the TF activities. It does not validate single interactions, since different networks can imply the same signature and a pathway can reach the right TFs through wrong intermediates. With adapted MOON the TFs closest to the ligand tend to weigh most, so an indirect interaction from the ligand can weigh more than a complete route (Section C.5). A single wrong sign near the ligand can reverse its score, a fragility that the original article also reports [7]. The TF activities are themselves inferred with the regulons of CollecTRI, so a pathway whose TFs are absent from CollecTRI, or not measured, is judged on fewer of them. The experiments measure expression hours after stimulation and in many cell types, whereas a pathway is generated without a cellular context and does not describe secondary effects. The readout is relative. Ligands that share their TFs compete for the same ranks, and the ligand gap rewards a signature that is specific to a ligand. Many ligands have few experiments, so only the mean over ligands has a usable interval, and we do not compare networks ligand by ligand. The values of adapted MOON cannot be compared with those of the original article, and its decay was examined at four values only. Finally, one swarm was evaluated for each ligand, so the variation between swarms is not measured.

## D Identifying the perturbed transcription factor from transcriptional responses

This appendix details the benchmark of Section 2.4 and Fig. 4. The data, the estimation of TF activities and the metrics are those of the benchmark published with CollecTRI [8], so that the collection of regulons is the only input that changes. The RAGNO regulons enter the comparison as one more collection, generated for the 182 TFs of the benchmark. Section D.1 describes the published benchmark and the experiments used here, Section D.2 how the RAGNO regulons were generated and merged, Section D.3 the results at every consensus threshold and Section D.4 the limits of the benchmark.

### D.1 The published benchmark

The benchmark asks whether a collection of regulons can identify the TF that was perturbed in an experiment from the changes in gene expression that followed (Fig. 12). A regulon states which genes a TF controls and in which direction. When the TF is knocked down or knocked out, the genes that it activates should fall and those that it represses should rise, so the activity estimated from its regulon should drop. In each experiment the activity of every TF of the collection is estimated, and the perturbed TF should stand out as the one that lost activity. The identity of the perturbed TF never enters the computation, and the collection is the only input that changes.

**Figure 12:**
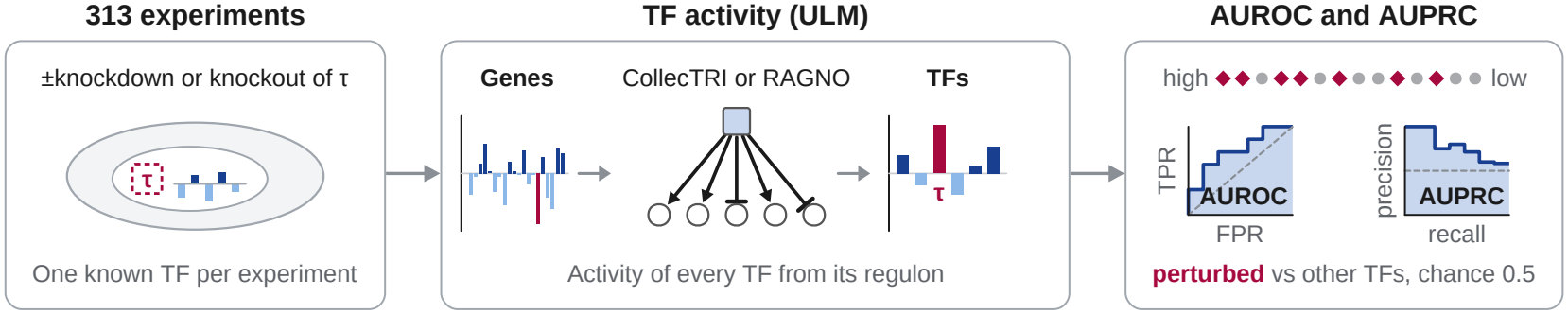
Benchmark: identifying the perturbed TF from the transcriptional response. In each experiment one known TF was perturbed, and the activity of every TF is estimated by ULM from the gene expression changes and the regulon of the TF in the network. Perturbed TFs and as many non-perturbed TFs are ranked by activity; the AUROC and the AUPRC are the areas under the receiver operating characteristic and the precision–recall curves of this ranking, and both are 0.5 at chance.

#### Data

The experiments come from KnockTF [45], a manually curated collection of RNA-seq and microarray datasets in which one regulator was knocked down or knocked out in human cells or tissues, each with the differential expression between perturbed and control samples. The published benchmark starts from 907 experiments on 456 regulators (Zenodo record 7035528). Each experiment *e* provides the log fold change *X*_*g,e*_ of every measured gene *g*, 21,985 in total, and its perturbed regulator tf(*e*). An experiment is kept only when the perturbation is visible on the transcript of the regulator itself, *X*_tf(*e*),*e*_ *<* −1, which leaves 388 experiments on 234 regulators. Of these regulators, 182 are in the list of TFs to which the published benchmark restricts every collection [8], as 164 DNA-binding TFs, 17 co-regulatory TFs and one general TF. The other 52, such as kinases and RNA-binding and splicing proteins, are not in the list, so no collection can score their 75 experiments, and no regulon was generated for them. The benchmark of this study is the set *E* of the 313 experiments that perturb one of the 182 TFs, a restriction that changes none of the published scores. These experiments cover many cell types, tissues and perturbation methods, with fewer than two experiments per TF on average.

#### Baseline collections

A collection *k* assigns a regulon to each of its TFs. We write the regulon of TF *τ* as weights 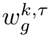, equal to +1 if *τ* activates gene *g*, −1 if it represses it and 0 otherwise. The baselines are the four collections with the highest scores in the published comparison. CollecTRI [8], which scored highest, contains 43,175 signed interactions for 1,186 TFs, compiled from twelve resources that include text-mined collections, manually curated databases and the transcriptional interactions of SIGNOR. Like the RAGNO regulons, it derives from the literature. The sign of an interaction follows its supporting references where these state one, and about half of the interactions (21,730) are set to activation by default. The other three baselines are DoRothEA at confidence levels A to C [9], RegNetwork [46] and Pathway Commons [18]. The last two are unsigned, and the benchmark sets all their interactions to activation.

#### TF activities

As for the ligands, activities are estimated with the univariate linear model of decoupler [10], the statistic ULM of Eq. 1. The targets of each regulon are restricted to the measured genes, and a TF is scored only if at least five of its targets remain. We write *S*_*k*_ for the TFs of collection *k* that pass this filter and *E*_*k*_ = {*e* ∈ *E* : tf(*e*) ∈ *S*_*k*_} for the experiments that perturb one of them, which are the experiments that the collection can score. The activity of TF *τ* ∈ *S*_*k*_ in experiment *e* is

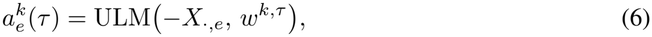

the *t*-statistic of the slope in the regression of the log fold changes of all measured genes on the weights of the regulon. The minus sign makes the loss of a TF appear as a high score. Each TF is scored separately, so its activity depends on its own regulon and on no other regulon of the collection. For CollecTRI, *S*_*k*_ contains 766 TFs, of which 155 are among the 182 of the benchmark, and *E*_*k*_ the 279 experiments that perturb them. Of the other 27 TFs, 11 have no regulon in CollecTRI and 16 have one with fewer than five measured targets.

#### AUROC and AUPRC

In each experiment the perturbed TF is the positive, and every other TF that the collection scores is a negative. As in the published benchmark, each collection is scored on its own experiments *E*_*k*_ and against its own TFs *S*_*k*_, so neither the experiments nor the negatives are the same for all collections. In an experiment, CollecTRI is scored against 765 non-perturbed TFs, RegNetwork against 637, Pathway Commons against 360 and DoRothEA ABC against 296. With positives *P*_*k*_ = {(*e*, tf(*e*)) : *e* ∈ *E*_*k*_} and negatives *N*_*k*_ = {(*e, τ*) : *e* ∈ *E*_*k*_, *τ* ∈ *S*_*k*_ \ {tf(*e*)}}, all experiments are pooled into one classification problem, and the area under the receiver operating characteristic curve is

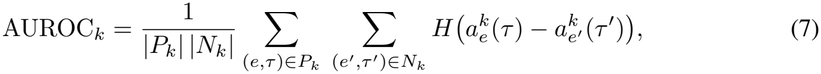

where 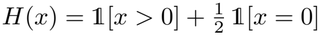 counts a tie as one half. It is the probability that a perturbed TF scores higher than a non-perturbed one. The area under the precision–recall curve (AUPRC) is computed on the same pairs. Negatives outnumber positives by a factor that differs between collections, so both metrics are computed on class-balanced samples, each with all positives and as many negatives drawn at random, and both are 0.5 at chance. We report the median over 1,000 samples. The spread of the 1,000 values reflects the draw of the negatives alone and is not a confidence interval of the score.

#### Replication

We ran a Python port of the code published with the benchmark, on the data deposited by its authors (Zenodo records 7035528 for KnockTF and 8192729 for CollecTRI). The port reproduces the published scores of the twelve collections of the original comparison. For CollecTRI, scored on 279 experiments and 766 TFs, it obtains a median AUROC of 0.723 and a median AUPRC of 0.761 with the statistic of Eq. 6, which the published figure displays and which we report throughout. The published values, 0.73 and 0.77, are computed on a rescaled version of this statistic, with which the port obtains 0.727 and 0.771.

### D.2 ragno regulons as priors

RAGNO ran with the settings of Appendix B and the instruction of Appendix G.4, once for each of the 182 TFs. The instruction asks for the genes whose transcription the TF controls in human cells, each with the sign of the regulation, and names no cell type, study or experiment of the benchmark. The TF is named by its gene symbol, followed for 34 TFs by the names that the literature uses, such as NRF2 for NFE2L2.

#### Held-out papers

The paper that reports a knockdown experiment lists the genes that change when the TF is lost, which is what the benchmark scores. We collected the PubMed identifiers given in the KnockTF metadata and, for the GEO series that have none there, the publications that GEO links to the series, for all experiments of KnockTF and not only for those that pass the knockdown filter. This gave 310 papers, which were removed from every literature search, whichever TF was being generated (Appendix B.2). No paper could be identified for 91 datasets, namely 70 GEO series whose records cite no publication and 21 ENCODE datasets, which have no paper of their own. Knockdown evidence from any other paper remained in scope, as it is part of what the literature knows about a TF. The baseline collections were compiled without this restriction.

#### Entity projection

Only the interactions whose source is the requested TF were kept. Interactions are extracted one paper at a time, so the same target can be recorded with both signs. Such a target took the sign supported by more papers and was dropped when the two were tied. Over the 182 TFs, an agent recorded a median of 999 targets with both signs, of which it resolved a median of 622 and dropped 360. Each remaining target received a weight of +1 or −1, the form of the baseline regulons. Targets were then restricted to the measured genes, matched by gene symbol with no further mapping of names, which removed a median of 973 targets per agent. From this point a RAGNO regulon is treated as any other, and its TF is scored if at least five targets remain.

#### Swarm

Each of the five agents of the swarm ran over all 182 TFs and returned one signed regulon per TF. For each TF, the five regulons were merged as described in Appendix B.3. Agreement is counted on signed interactions, and the threshold is applied first, so a sign found by fewer than *t* agents is removed without a conflict. For a target that still had both signs, we kept the sign found by more agents, then the sign supported by more papers and, if the tie persisted, we drop the edge. Over the 182 TFs, such targets were 1,001 among the 34,159 interactions of the union (2.9%) and 99 among the 19,590 of the consensus (0.5%), and the last rule decided 255 and 15 of them. A merged collection of regulons was then scored as any other.

### D.3 Extended results

Scores are medians over the 1,000 class-balanced samples, computed with the statistic of Eq. 6. Unless stated otherwise, each network is scored on the experiments that it can score, among the 313 of the benchmark, and against its own TFs. Table 9 gives the values behind Fig. 4, Table 10 the comparison with CollecTRI on the same TFs, and Table 11 the size of the regulons and their overlap with the baseline collections.

**Table 9:** Results on the full benchmark. Median AUROC and AUPRC over the 1,000 class-balanced samples of each network, as drawn in Fig. 4, and numbers of experiments (Exp.) and TFs that the network scores, out of 313 and 182. Values in parentheses are the central 95% of the samples (2.5th to 97.5th percentile). Each network is scored on the experiments that perturb a TF for which it has a regulon with at least five measured targets. RAGNO (5 runs) pools the samples of the five agents, 5,000 in total, and its numbers of experiments and TFs are medians over the agents. The highest value of each column is in bold.

| Network | AUROC | AUPRC | Exp. | TFs |
|---|---|---|---|---|
| CollecTRI | 0.723<br>(0.699–0.745) | **0.761**<br>(0.736–0.788) | 279 | 155 |
| DoRothEA ABC | 0.658<br>(0.629–0.687) | 0.701<br>(0.665–0.734) | 214 | 105 |
| RegNetwork | 0.612<br>(0.585–0.638) | 0.667<br>(0.629–0.703) | 232 | 124 |
| Pathway Commons | 0.590<br>(0.558–0.623) | 0.640<br>(0.599–0.679) | 183 | 92 |
| RAGNO (5 runs) | 0.719<br>(0.689–0.750) | 0.745<br>(0.712–0.775) | 308 | 178 |
| RAGNOs (consensus) | 0.733<br>(0.708–0.754) | 0.758<br>(0.728–0.783) | 309 | 179 |
| RAGNOs (union) | **0.736**<br>(0.711–0.759) | 0.758<br>(0.728–0.786) | **310** | **180** |

**Table 10:**
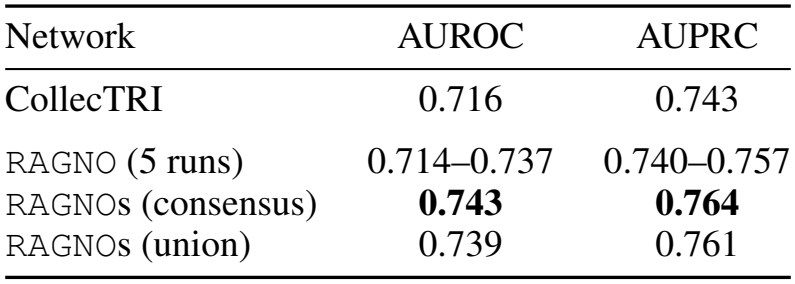
Comparison with CollecTRI on the same TFs. Median AUROC and AUPRC over the 1,000 class-balanced samples, with every network restricted to the 153 TFs that all of them can score, so that the 276 experiments and the non-perturbed TFs are the same. For RAGNO (5 runs), values are the range over the five agents. The highest value of each column is in bold.

| Network | AUROC | AUPRC |
|---|---|---|
| CollecTRI | 0.716 | 0.743 |
| RAGNO (5 runs) | 0.714–0.737 | 0.740–0.757 |
| RAGNOs (consensus) | **0.743** | **0.764** |
| RAGNOs (union) | 0.739 | 0.761 |

**Table 11:** Regulons of the resources and of RAGNO. (a) Size of the regulons of the 182 TFs of the benchmark in each network: number of interactions, number of TFs with a regulon and median number of target genes per TF. RAGNO (single) gives the median over the five agents, which range from 16,054 to 16,746 interactions and from 75 to 79 target genes per TF; consensus and union keep the interactions found by at least two and by at least one of them. (b) Share of the interactions of each resource in (a) that are also in the RAGNO network, and in parentheses, for the two signed collections, the share of these with the same sign.

| (a) Size of the networks. |  |  |  | (b) Overlap with RAGNO. |  |  |  |
|  | Size |  |  |  | Found in RAGNO (%) |  |  |
| Network | Interactions | TFs | Median | Network | Single | Consensus | Union |
|---|---|---|---|---|---|---|---|
| CollecTRI | 16,903 | 171 | 45 | CollecTRI | 19.5 (85) | 23.2 (85) | 32.4 (84) |
| DoRothEA ABC | 17,300 | 125 | 55 | DoRothEA ABC | 7.8 (88) | 9.1 (88) | 12.3 (86) |
| RegNetwork | 58,116 | 158 | 24 | RegNetwork | 2.5 | 3.0 | 4.6 |
| Pathway Commons | 36,810 | 121 | 169 | Pathway Commons | 4.2 | 4.9 | 7.0 |
| RAGNO (single) | 16,367 | 181 | 77 |  |  |  |  |
| RAGNOs (consensus) | 19,590 | 182 | 92 |  |  |  |  |
| RAGNOs (union) | 34,159 | 182 | 163 |  |  |  |  |

The consensus obtained a median AUROC of 0.733 and a median AUPRC of 0.758, the union 0.736 and 0.758, and single agents 0.719 and 0.745, against 0.723 and 0.761 for CollecTRI. The other three collections scored between 0.590 and 0.658 (AUROC) and between 0.640 and 0.701 (AUPRC). The ranges of CollecTRI and of the three RAGNO networks overlap, but they describe the draw of the negatives and do not test the difference between two networks. RAGNO generated a regulon for each of the 182 TFs. The consensus can score 179 of them and 309 experiments, the union 180 and 310, and a single agent a median of 178 and 308. GTF2F1 and ZNF431 have fewer than five measured targets in every RAGNO network, and ZNF254 in the consensus. CollecTRI can score 155 TFs and 279 experiments, RegNetwork 124 and 232, DoRothEA ABC 105 and 214, and Pathway Commons 92 and 183. These scores are not computed on the same experiments, nor against the same TFs, for every network. A baseline is scored against all the TFs of its collection, most of which are never perturbed in the benchmark, whereas the RAGNO regulons exist only for the 182 perturbed TFs. We therefore repeated the comparison with every network restricted to the 153 TFs that CollecTRI and all RAGNO networks can score, so that the 276 experiments and the non-perturbed TFs are the same for all (Table 10). CollecTRI scored 0.716 (AUROC) and 0.743 (AUPRC), and the consensus 0.743 and 0.764. In a paired bootstrap over the 218 studies of these experiments, the difference was 0.027 for the AUROC (−0.011 to 0.067; *p* = 0.15) and 0.021 for the AUPRC (−0.006 to 0.050; *p* = 0.13). The differences of the union and of the single agents from CollecTRI were not significant either. On equal terms, the RAGNO regulons thus match those of CollecTRI. Of the 34 experiments that CollecTRI cannot score, the consensus scored 30, with an AUROC of 0.654 (0.560–0.741) and an AUPRC of 0.654, and the union 31, with 0.703 (0.630–0.770) and 0.694. Both AUROC intervals exclude chance. Of the other baselines, RegNetwork can score 13 of these experiments, Pathway Commons 6 and DoRothEA ABC 4.

The regulons of the consensus have a median of 92 target genes and those of the union 163, against 45 for CollecTRI (Table 11a). Size does not explain the scores, since the regulons of Pathway Commons are the largest, with a median of 169 targets, and scored lowest. Over the 182 TFs, a single agent returned about as many interactions as CollecTRI holds for the same TFs, 16,367 against 16,903. The two hold largely different interactions. The RAGNO networks contain between 19.5% and 32.4% of the interactions of CollecTRI, and at most 12.3% of those of the other collections (Table 11b). Where the consensus and CollecTRI share an interaction, they give it the same sign in 85% of cases. The agreement is 88.7% for the 2,697 shared interactions whose sign CollecTRI takes from its references, and 77.7% for those that it sets to activation by default.

Across thresholds, the median AUROC was 0.736, 0.733, 0.726, 0.719 and 0.699 for *t* = 1 to 5, and the median AUPRC 0.758, 0.758, 0.751, 0.744 and 0.732 (Fig. 13b). The union and the consensus scored alike, and the scores fell at higher thresholds. The threshold *t* = 2 of the main text was set for all benchmarks (Appendix B.4). The share of the RAGNO interactions present in each collection rose with the threshold (Fig. 13a). For CollecTRI it was 16.4% for the union and 20.6% for the consensus, so that 83.6% and 79.4% of their interactions are absent from it. This benchmark has no experimental reference for single interactions, so presence in a collection measures what is already recorded and not what is correct.

**Figure 13:**
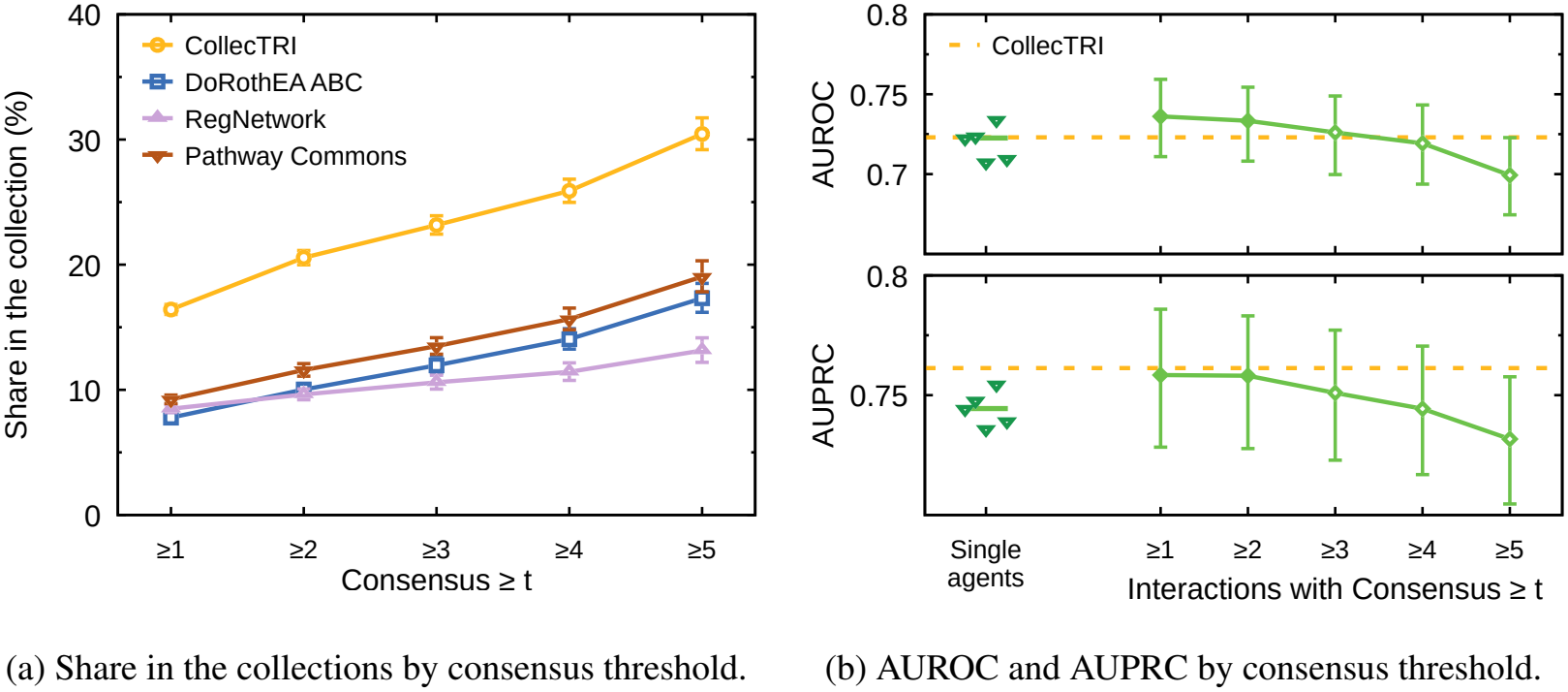
Score and overlap with the baseline collections of the RAGNO regulons at every consensus threshold. Each panel shows the networks that keep, for each TF, the interactions found by at least *t* of the five agents. (a) Share of the interactions that is present in each collection with any sign, counted over the TFs for which the collection has a regulon. Error bars are Wilson 95% intervals. (b) Median AUROC (top) and AUPRC (bottom), with the five single agents (triangles; the horizontal tick is their median). Error bars are the central 95% of the 1,000 class-balanced samples, and the dashed line gives CollecTRI.

The two analyses of Appendix B.4 were repeated on the regulons (Fig. 14). The five regulons of a TF hold together 193 distinct interactions on average. Over all TFs together, 44.0% of these interactions were found by one agent, 18.8% by two, 12.3% by three, 10.3% by four and 14.6% by all five (Fig. 14a). Of the regulon of a single agent, 18% was found by no other agent. For the interactions found by one agent, the other agents had not retrieved the supporting paper in 58.7% of cases, had retrieved it without keeping it in 5.7%, had kept it without the supporting sentence among the passages in 21.6%, and had read the sentence without extracting the interaction in 14.0% (Fig. 14b). For the interactions found by four agents, these shares were 27.3%, 3.6%, 40.5% and 28.6%.

**Figure 14:**
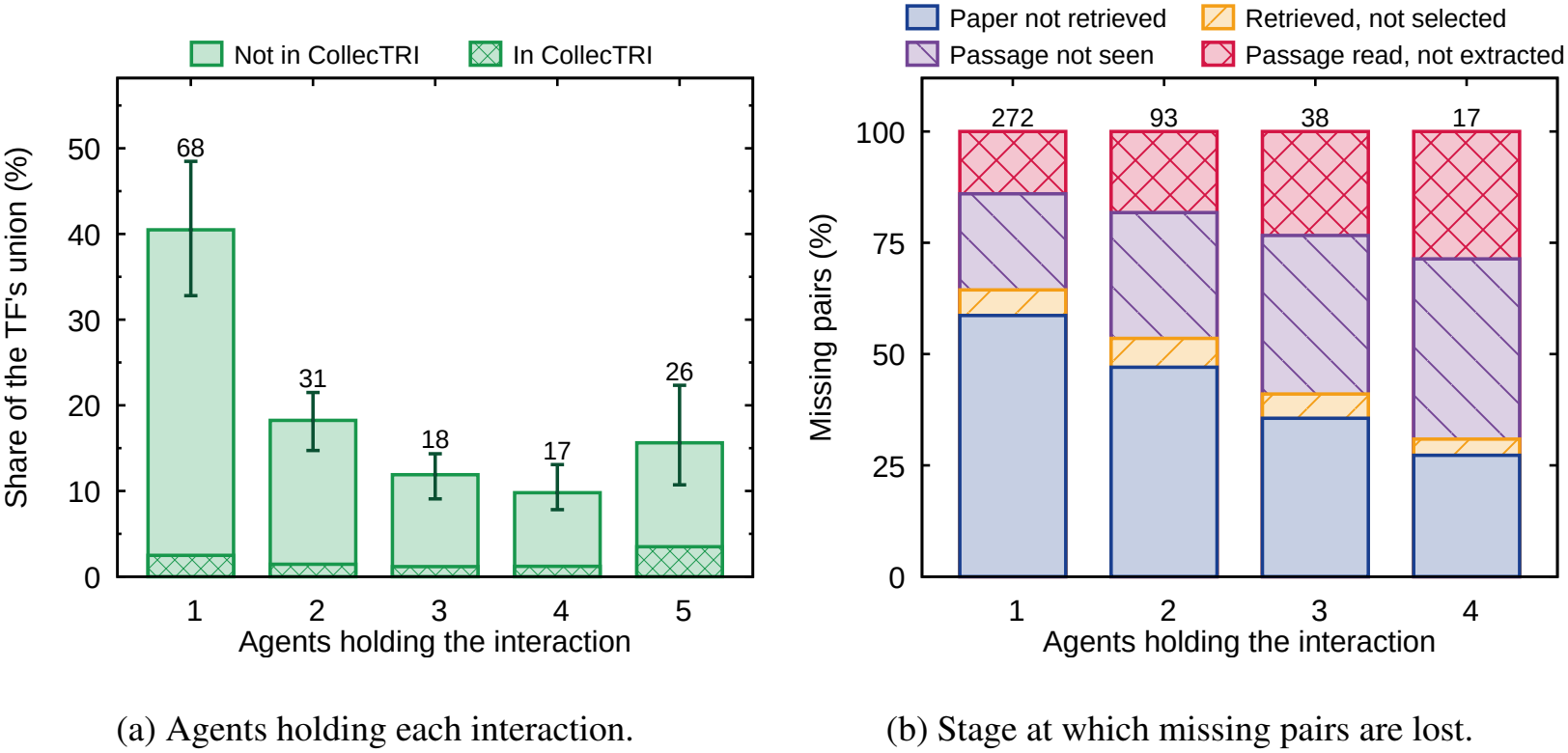
Variation between the five agents of a swarm, for the 182 TFs. (a) Share of the union of the five regulons of a TF found by exactly one to five agents. Bars are medians over the TFs and whiskers are interquartile ranges, so the bars need not add up to 100%. The median number of interactions per TF is given above each bar, and the hatched part is in CollecTRI. (b) For each interaction and each agent that lacks it (a missing pair), the last stage that the agent reached with the evidence supporting the interaction in the other agents. Bars group the missing pairs by the number of agents that hold the interaction, and the number of pairs per TF is given above each bar.

### D.4 limitations

Most limits are those of the benchmark and not of the networks under test. The score measures how well a regulon predicts the direction in which genes move when its TF is lost. It does not validate single interactions and does not separate direct from indirect regulation, since expression is measured once the TF has been depleted and the RAGNO instruction accepts a change in transcription after a perturbation as evidence. A TF listed among its own targets is kept in every collection, as in the published benchmark, although its transcript is the one on which the experiments are selected. The regulons were generated only for the 182 TFs that the benchmark perturbs, which are well studied, so the result says nothing about TFs with few known targets. They are also generic. One regulon per TF, generated without a cellular context and with a single sign per target, is compared with experiments in very different cells, and most TFs have one or two experiments. Finally, one swarm was evaluated for each TF, so the variation between swarms is not measured.

## E Inferring egf signaling from phosphoproteomic data

This appendix details the benchmark of Section 2.5 and Fig. 5. The benchmark, introduced by Garrido-Rodriguez et al. [14], asks how well the kinase-to-kinase signaling downstream of the EGF receptor can be inferred from a phosphoproteomic experiment and a prior network. The data, the inference methods and the score are those of the published benchmark, and the prior network is the only input that changes. Section E.1 describes the published benchmark, Section E.2 how the RAGNO network was generated and entered it, Section E.3 the results with every inference method, network size and consensus threshold, and Section E.4 the limits of the benchmark.

### E.1 the published benchmark

A phosphoproteomic experiment reports how the phosphorylation of tens of thousands of sites changes after a stimulus, and a signaling network states which kinase acts on which. The benchmark connects the two in two steps (Fig. 5a). Site-level changes are first summarized as kinase activities. An inference method then selects, from a prior network of kinase–kinase interactions, the subnetwork of *N* interactions that best accounts for these activities, and the subnetwork is scored by the number of its interactions that appear in reference sets obtained from independent experiments. In the published comparison the prior determined the outcome far more than the data or the method [14], which makes the benchmark a direct test of prior knowledge.

#### Data

We used the six studies of the benchmark that measure the response of human cells to EGF (Table 12), three published studies in HeLa cells and three experiments in HEK293 cells generated for the benchmark. Each study provides, for every measured site, the log_2_ fold change between stimulated and unstimulated cells. A study with several time points contributes one contrast, the one with the largest mean absolute fold change. The benchmark also includes two control studies with other stimuli, interferon-*α* [65] and TGF-*β* [66]. We left them out, and all scores are computed over the EGF studies alone.

**Table 12:** Phosphoproteomic studies of the response to EGF. The contrast is the time after stimulation that enters the benchmark, with the available time points in parentheses for the studies that have several. ^*^Generated for the benchmark by Garrido-Rodriguez et al. [14]. TR, time-resolved; DIA, data-independent acquisition; DDA, data-dependent acquisition; TMT, tandem mass tags.

| Study | Cells | Contrast | Acquisition |
|---|---|---|---|
| Skowronek et al. [67] | HeLa | 10 min | DIA |
| Bortel et al. [68] | HeLa | 8 min | DIA |
| Lancaster et al. [69] | HeLa | 15 min | DIA |
| HEK293T<sup>*</sup> | HEK293T | 9 min (3, 9, 25) | TMT-DDA |
| HEK293F<sup>*</sup> | HEK293F | 3 min (3, 9, 25) | TMT-DDA |
| HEK293F TR<sup>*</sup> | HEK293F | 12 min (eight, 1–15) | TMT-DDA |

#### Kinase activities

The nodes of the benchmark are the human protein kinases annotated in CORAL [70], identified by UniProt accession. The activity of a kinase is estimated from the measured sites that it phosphorylates, which a kinase–substrate resource provides. The benchmark has four such resources. *OmniPath* holds the literature-curated enzyme–substrate interactions that OmniPath [17] gathers from PhosphoSitePlus [11] and SIGNOR [2], and is called Literature in the original article. *Phosformer* holds the predictions of a protein language model [48]. The *Kinase Library* holds substrate specificities measured in vitro on peptide arrays [49, 50]. *Combined* is the union of the three. The activity is the *z*-score of decoupler [10], a weighted mean of the fold changes of the substrate sites of the kinase, multiplied by the square root of their number and divided by the standard deviation of the fold changes over all measured sites. It is defined for the kinases with at least five measured substrate sites. The benchmark uses its absolute value, which records how strongly a kinase responds and not in which direction. Each study has one vector of activities, shared by all priors, the RAGNO network included. The activity of a kinase is estimated with OmniPath when OmniPath has enough measured substrates for it, and with Combined otherwise.

#### Prior networks

Each kinase–substrate resource is projected onto a kinase–kinase network, in which kinase *k* is connected to kinase *ℓ* when *k* phosphorylates at least one site of *ℓ*. OmniPath keeps all such interactions, each weighted by its number of supporting references divided by the maximum. Phosformer and the Kinase Library are far denser, so for each source kinase only the five best-scored kinase sites are kept, which brings them to a density comparable to that of OmniPath. Because the experiments stimulate the EGF receptor, each network is then restricted to EGFR and the kinases reachable from it, and inference runs on this part, which we write *G*_*r*_ for prior *r*. Each of its kinases with a defined activity carries a prize between 0 and 1, the min–max normalization of the absolute activity. We compared the RAGNO network with three of the four priors, OmniPath, Phosformer and the Kinase Library, which stand for three ways of obtaining prior knowledge, namely expert curation, prediction from sequence and measurement in vitro. Combined is their union and not an independent source, and in the original article the subnetworks inferred from it recovered fewer reference interactions than those inferred from OmniPath alone [14].

#### Inference methods

Three methods select from *G*_*r*_ a subnetwork of *N* interactions, for the nine sizes *N* = 50, 75, …, 250. Each follows the principle of a family of published approaches [71–75]. *Source/target mean activity* (Mean) ranks the interactions between two kinases with a prize by their weight multiplied by the mean prize of their two ends, and keeps the first *N*. It ignores the topology of the network. *Personalized PageRank* (PPR) propagates the prizes through the network with a damping factor of 0.85 and ranks the interactions by the mean score of their two ends, so kinases without a measured activity can be selected when they lie close to active ones, and a prior with fewer than *N* interactions is selected whole. *Rooted prize-collecting Steiner tree* (RPCST) solves an integer linear program built on the constraints of CORNETO [76]. It selects exactly *N* interactions that form a directed acyclic network in which every kinase is reached from EGFR, and minimizes the activity left unexplained plus a penalty for weakly supported interactions. It is the only method that guarantees a connected network without feedback loops.

#### Reference sets

Inferred interactions are compared with two sets of kinase–kinase interactions obtained experimentally from cells stimulated with EGF. The original article defines each set at three thresholds. We used the lenient one, which gives the largest sets. At the moderate and strict thresholds the Overexpression set shrinks from 227 to 54 and 28 interactions, and the priors differ by one or two recovered interactions. For the *Overexpression* set, Lun et al. [47] overexpressed 649 proteins, among them the human kinases, one at a time in HEK293T cells and measured 36 markers by mass cytometry, most of them phosphorylation sites, before and after EGF stimulation. For each overexpressed kinase and marker, a score between 0 and 1 quantifies how strongly the marker depends on the abundance of the kinase. An interaction from the overexpressed kinase to the kinase that carries the marker is retained when EGF increases this score by at least 0.08, which gives 227 interactions. Their direction is known, but the effect may pass through intermediates. For the *Correlation* set, the phosphorylation sites on kinases with a functional score of at least 0.5 [77] were followed over the eight time points of the time-resolved HEK293F experiment. Two kinases are connected when the profiles of their sites have a Pearson correlation of at least 0.7, which gives 3,390 interactions. Correlation carries no direction, so each pair is counted in both. The time-resolved study, from which the set derives, is not scored against it. The original benchmark has a third reference set, the 23 kinase–kinase interactions of the EGFR pathway curated in SIGNOR. We did not use it. It is curated and not experimental, and SIGNOR is one of the sources of the OmniPath prior, so the set is not independent of the priors under comparison. On this set no prior leads consistently. With PPR, OmniPath recovered 12 interactions, against 9 for single agents and 11 for the consensus, and single agents were level with it with RPCST (11) and above it with Mean (14 against 12.5). Agreement with the pathways of SIGNOR is assessed separately, over all types of molecule (Section 2.6, Appendix F).

#### Score

Let *H*_*r,s,m,N*_ be the subnetwork that method *m* selects from prior *r* and study *s* at size *N*, and *E*_*g*_ a reference set. The score is the largest number of reference interactions recovered over the nine sizes,

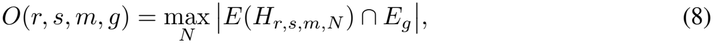

where interactions are compared as ordered pairs of UniProt accessions. It is bounded by the number of reference interactions that the prior holds downstream of EGFR, *B*(*r, g*) = |*E*(*G*_*r*_) ∩ *E*_*g*_|, the upper bound of Fig. 5d. The score is a count, normalized neither by *N* nor by the size of the reference set. The maximum over sizes is taken after scoring, which makes it optimistic. The reference sets are also incomplete, so an inferred interaction absent from them is unconfirmed and not wrong. In the original article, about 90% of the interactions selected under the best conditions appear in no reference set.

#### Implementation

We ran the code released with the article (Zenodo record 18390833) and changed one component. The original study solves the RPCST program with Gurobi, a commercial solver that we could not use for licensing reasons. We solved it with the open-source solver HiGHS [78], under the same time limit and optimality gap. The two solvers can return different near-optimal networks, so the RPCST subnetworks were computed with HiGHS for every prior, and all priors are compared under one solver. Our run reproduced the published subnetworks for Mean (288 of 288) and for PPR (283 of 288). With HiGHS, 10 of the 18 published RPCST scores changed, by at most two interactions. The score of OmniPath against Overexpression, for instance, fell from 4 to 2.

### E.2 The ragno network as a prior

RAGNO ran with the settings of Appendix B and the prompts of Appendix G.5. The instruction admits only protein kinases as nodes, and a kinase that regulates another through non-kinase proteins is connected to it directly. This is the form of network that the benchmark scores, since its reference sets are not restricted to direct phosphorylation.

#### Held-out papers

Two papers report the reference sets themselves, the overexpression screen [47] and the benchmark article [14], which contains the Correlation set and the results of the other priors. Both were removed from every literature search, in their published and in their preprint version (Appendix B.2).

#### Entity projection

RAGNO names kinases as the literature does, whereas the benchmark compares UniProt accessions and considers kinases only. Each name was therefore mapped to its UniProt accession, and an interaction was kept when both of its ends are kinases of the benchmark. The literature, however, seldom names the individual kinase and speaks of families such as ERK1/2 or AKT. The projection therefore includes a *family expansion*, in which a family is replaced by its members and an interaction by every pair of them. The original benchmark does the same to build its curated reference set from SIGNOR. We used its family dictionary, extended to the kinase families that SIGNOR does not define, such as RAF and RSK (the full list is in the released code). The expansion is applied after generation and is not part of RAGNO. Each projected interaction is weighted by its number of distinct supporting papers, counted over all the extracted interactions that project onto it and divided by the maximum over the network. This is the counterpart of the reference count that weights OmniPath. Effects are not used, as the benchmark is unsigned. The weighted network then entered the benchmark as any other prior. It was restricted to EGFR and the kinases reachable from it, and the same three methods selected subnetworks of the same nine sizes from the same studies and kinase activities.

#### Swarm

The swarm has five agents, and each returned one projected network. The five networks were merged as described in Appendix B.3, after family expansion. The benchmark is unsigned, so agreement is counted on directed pairs of kinases. A merged interaction keeps the papers of all the agents that found it and is weighted by their number, as in the network of a single agent.

### E.3 extended results

Scores are medians over the EGF studies, six for Overexpression and five for Correlation, where the study from which the set derives is excluded. For single agents we give the median over the five agents, with their range. Sizes and upper bounds refer to the part of a prior reachable from EGFR, on which inference runs, unless stated otherwise. Table 13 gives the values behind Fig. 5d, Table 14 those behind Fig. 15 and Table 15 those behind Fig. 17 and Fig. 18d.

**Figure 15:**
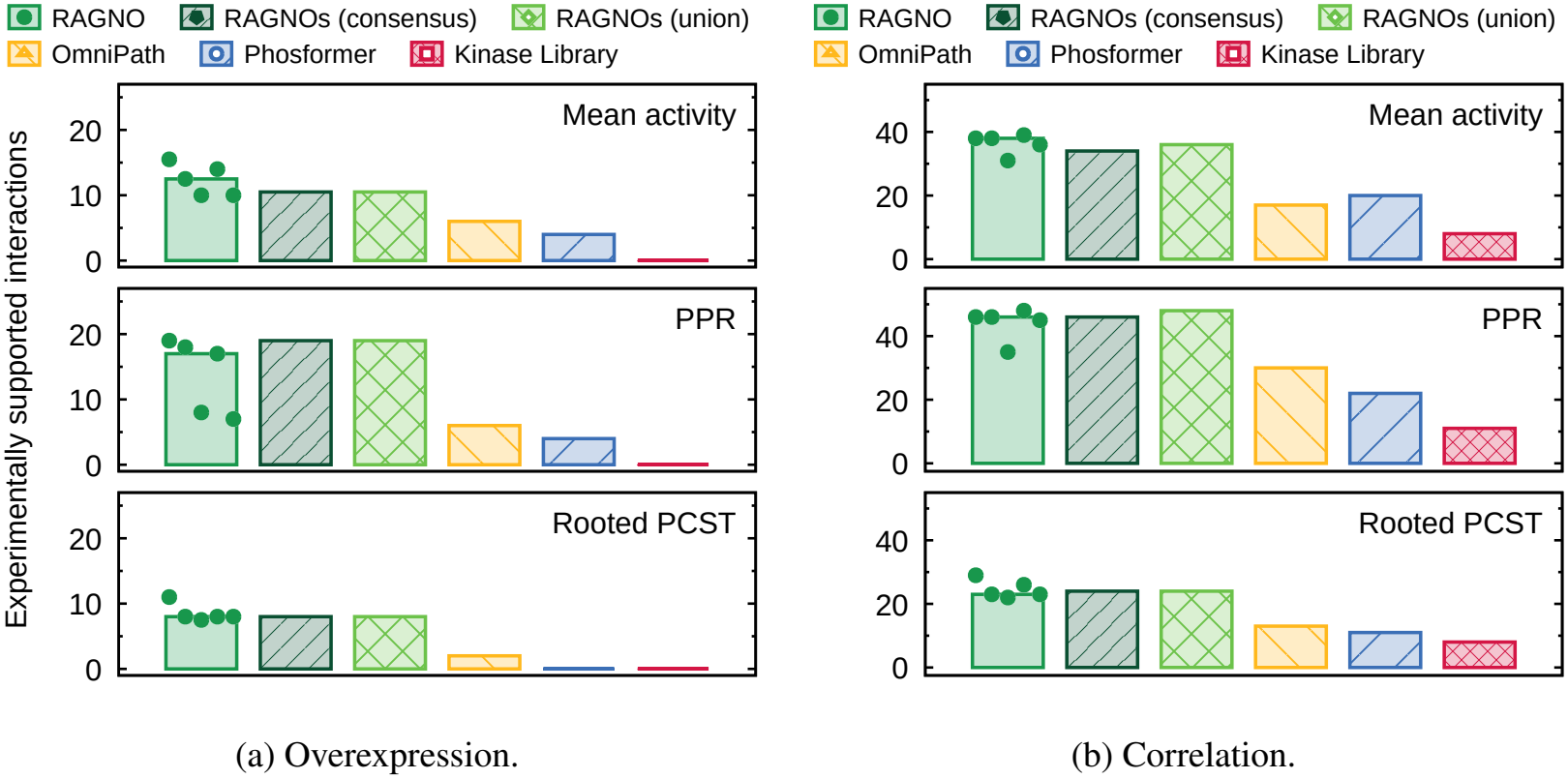
Reference interactions recovered with each inference method. Score against the Overexpression (a) and Correlation (b) reference sets, with one row per inference method. The PPR row is the one shown in Fig. 5. Each value is the median over the EGF studies. For RAGNO, each marker is one of the five agents and the bar is their median. RAGNOs (consensus) keeps the interactions found by at least two of the five agents, and RAGNOs (union) those found by at least one. PPR, personalized PageRank; RPCST, rooted prize-collecting Steiner tree.

**Figure 16:**
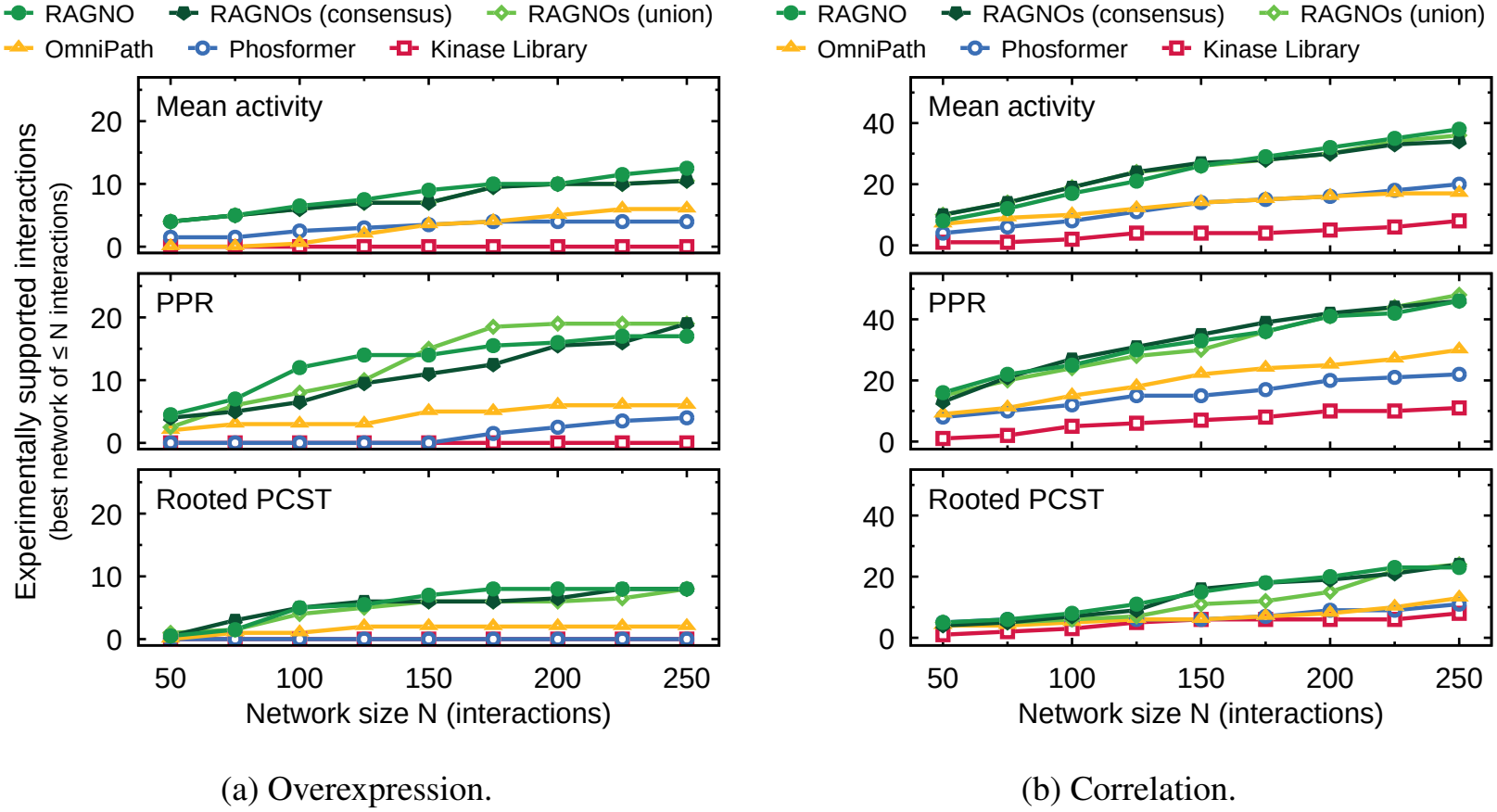
Reference interactions recovered as a function of network size. Score of each prior when only the inferred subnetworks of at most *N* interactions are considered, with one row per inference method. Lines give the median over the EGF studies and, for RAGNO, over the five agents. The value at *N* = 250 is the score reported in Fig. 15.

**Table 13:** Size of the EGF kinase priors and upper bound of the score. Kinases and interactions are given for the complete prior and for the part reachable from EGFR, on which inference runs. The upper bound *B* is the number of interactions of the reachable part found in each reference set. In every column, the highest value is in bold and the second highest is underlined. For RAGNO (5 runs), values are medians over the five agents, with their range in square brackets, which is not ranked.

|  | Complete prior |  | Reachable from EGFR |  | Upper bound *B* |  |
| Prior | Kinases | Interactions | Kinases | Interactions | Overexpression<br>(of 227) | Correlation<br>(of 3,390) |
|---|---|---|---|---|---|---|
| OmniPath | 318 | 883 | 219 | 739 | 8 | 43 |
| Phosformer | **485** | **2,274** | 119 | 559 | 4 | 36 |
| Kinase Library | 429 | 1,825 | **233** | 915 | 0 | 37 |
| RAGNO (5 runs) | 140<br>[122–151] | 819<br>[706–1,026] | 88<br>[74–109] | 621<br>[545–868] | 19<br>[10–30] | 56<br>[52–74] |
| RAGNOs (consensus) | 138 | 984 | 97 | 793 | 22 | 70 |
| RAGNOs (union) | 207 | 1,908 | 145 | **1,645** | **38** | **132** |

**Table 14:** Reference interactions recovered with each inference method. Score against the Overexpression (OE) and Correlation (Corr.) reference sets, as the median over the EGF studies. For RAGNO (5 runs), values are medians over the five agents, with their range in square brackets.

|  | Mean |  | PPR |  | RPCST |  |
| Prior | OE | Corr. | OE | Corr. | OE | Corr. |
|---|---|---|---|---|---|---|
| OmniPath | 6 | 17 | 6 | 30 | 2 | 13 |
| Phosformer | 4 | 20 | 4 | 22 | 0 | 11 |
| Kinase Library | 0 | 8 | 0 | 11 | 0 | 8 |
| RAGNO (5 runs) | 12.5 | 38 | 17 | 46 | 8 | 23 |
|  | [10–15.5] | [31–39] | [7–19] | [35–48] | [7.5–11] | [22–29] |
| RAGNOs (consensus) | 10.5 | 34 | 19 | 46 | 8 | 24 |
| RAGNOs (union) | 10.5 | 36 | 19 | 48 | 8 | 24 |

**Table 15:** Size, upper bound, score and overlap with OmniPath at every consensus threshold. Interactions of the complete network and of the part reachable from EGFR, upper bound *B* and score with PPR against the Overexpression (OE) and Correlation (Corr.) reference sets, and share of the interactions of the complete network that are present in the OmniPath prior. For RAGNO (5 runs), values are medians over the five agents. OmniPath is given for comparison.

|  | Interactions |  | Upper bound *B* |  | Score with PPR |  |  |
| Network | Complete | From EGFR | OE | Corr. | OE | Corr. | In OmniPath |
|---|---|---|---|---|---|---|---|
| OmniPath | 883 | 739 | 8 | 43 | 6 | 30 | – |
| RAGNO (5 runs) | 819 | 621 | 19 | 56 | 17 | 46 | 19% |
| RAGNOs (union), *t* = 1 | 1,908 | 1,645 | 38 | 132 | 19 | 48 | 14% |
| RAGNOs (consensus), *t* = 2 | 984 | 793 | 22 | 70 | 19 | 46 | 19% |
| consensus(3) | 607 | 464 | 15 | 43 | 12 | 38 | 22% |
| consensus(4) | 429 | 281 | 10 | 37 | 10 | 37 | 27% |
| consensus(5) | 255 | 122 | 7 | 26 | 7 | 26 | 36% |

**Figure 17:**
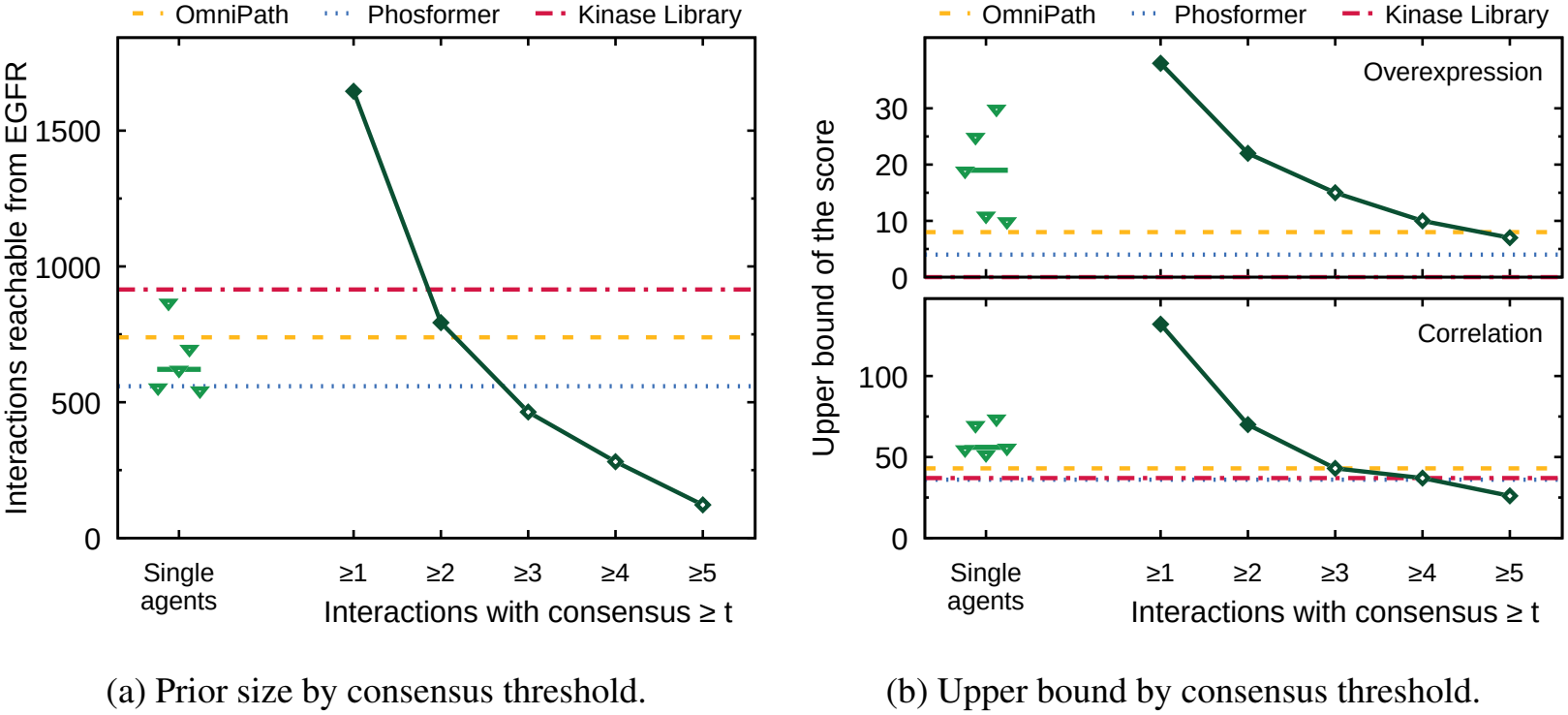
Size and upper bound of the prior at every consensus threshold. (a) Interactions reachable from EGFR and (b) upper bound *B* of the score against each reference set, for the five single agents (triangles; the horizontal tick is their median) and for the networks that keep the interactions found by at least *t* of the five agents. Filled markers are the union (*t* = 1) and the consensus (*t* = 2). Horizontal lines give the resource priors.

**Figure 18:**
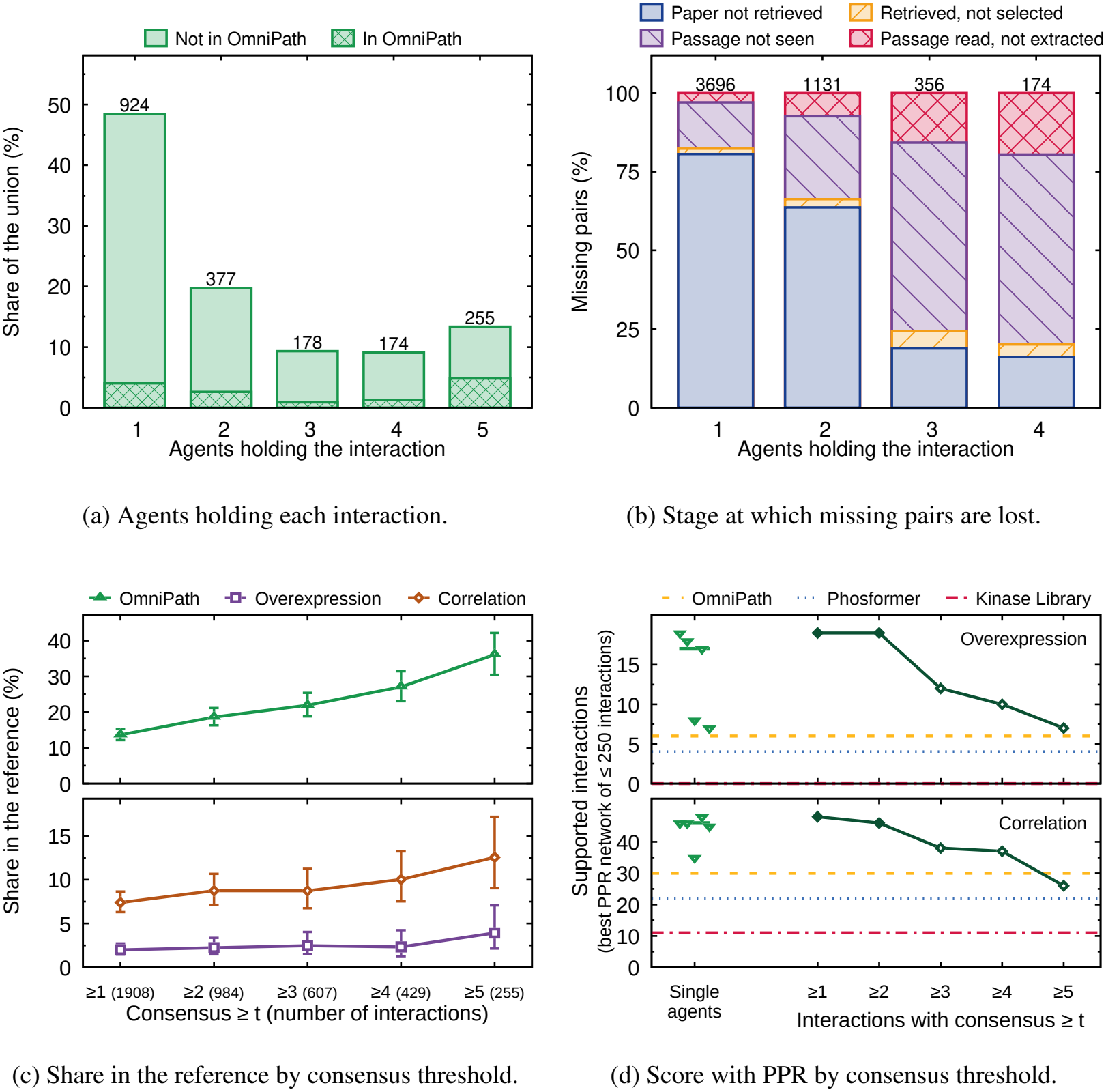
Variation between the five agents of the swarm, for the kinase network. (a) Share of the 1,908 interactions of the union found by exactly one to five agents. The number of interactions is given above each bar and the hatched part is in the OmniPath prior. (b) For each interaction and each agent that lacks it (a missing pair), the last stage that the agent reached with the evidence supporting the interaction in the other agents. Bars group the missing pairs by the number of agents that hold the interaction, and the number of pairs is given above each bar. (c) Share of the interactions found by at least *t* agents that is present in the OmniPath prior (top) and in the two experimental reference sets (bottom). Error bars are Wilson 95% intervals and the number of interactions is given under each threshold. (d) Score with PPR against each reference set for the five single agents (triangles; the horizontal tick is their median) and for the networks that keep the interactions found by at least *t* agents. Filled markers are the union (*t* = 1) and the consensus (*t* = 2). Horizontal lines give the resource priors.

A single agent returned a prior of the size of the resource priors (Table 13). Its complete network had 819 interactions among 140 kinases, against 883 for OmniPath, 2,274 for Phosformer and 1,825 for the Kinase Library. Downstream of EGFR it kept 621 interactions among 88 kinases, against 559 to 915 interactions among 119 to 233 kinases for the resources, so a RAGNO prior connects fewer kinases more densely. It nevertheless held more reference interactions than any resource. Its upper bound was 19 for Overexpression (10–30) and 56 for Correlation (52–74), against at most 8 and 43 among the resources, and the lowest of the five agents exceeded the highest resource on both. The Kinase Library prior holds no Overexpression interaction downstream of EGFR, so its score against this set is zero by construction. Merging raised the bound further. The consensus, a prior of the size of OmniPath (793 interactions against 739), held 22 Overexpression and 70 Correlation interactions, against 8 and 43. The union, with 1,645 interactions, held 38 and 132.

Single agents recovered more reference interactions than every resource with each of the three methods (Table 14, Fig. 15). With Mean they recovered 12.5 Overexpression and 38 Correlation interactions, against at most 6 and 20 for the resources. With PPR they recovered 17 and 46, against 6 and 30, and with RPCST 8 and 23, against 2 and 13. In all six combinations of method and reference set, the lowest agent was above the highest resource. The margin was narrowest for PPR on Overexpression, where two of the five agents recovered 8 and 7 interactions, against 6 for OmniPath.

The consensus and the union were above every resource and within the range of the single agents in every combination. They gained only with PPR, where both equaled the best agent on Overexpression (19) and the union also on Correlation (48). With Mean they scored slightly below the median agent, and with RPCST at the level of the median agent or one interaction above it.

The comparison does not depend on taking the best of the nine sizes (Fig. 16). Against Overexpression, the single agents, the consensus and the union were above every resource at every size *N* with all three methods. Against Correlation the same held with Mean and PPR. With RPCST the RAGNO networks were level with OmniPath and Phosformer at the smallest sizes, and led from *N* = 100 for the consensus and from *N* = 125 for the single agents and the union. The merged networks need larger inferred subnetworks to express their coverage. With PPR on Overexpression, the union was below the median of the single agents up to *N* = 125 (10 against 14) and above it from *N* = 150, and the consensus still rose from 16 at *N* = 225 to 19 at *N* = 250.

Family expansion accounts for most of a projected network. A single agent extracted 823 interactions (611–870), which the projection turned into 819 interactions between kinases (706–1,026). Of these, 72% (69–76%) exist only through the expansion, as do 64% of the consensus and 67% of the union. We therefore repeated the benchmark without the expansion. The prior of a single agent fell to 248 interactions, and the scores of the single agents and of the consensus reached their upper bound. With PPR, single agents recovered 7 Overexpression interactions (4–8) and 22 Correlation interactions (13–26), the consensus 10 and 26, and the union 8 and 46, against 6 and 30 for OmniPath. Without the expansion, the median agent, the consensus and the union thus stayed above OmniPath on Overexpression, and only the union on Correlation.

As the threshold rose, the prior lost interactions and, with them, reference interactions (Table 15, Fig. 17). The score with PPR followed the bound (Fig. 18d). The union recovered 19 of the 38 Overexpression interactions that it holds and 48 of the 132 Correlation interactions, the consensus 19 of 22 and 46 of 70, and from consensus(4) the score equaled the bound. The fall of the score with the threshold therefore reflects reference interactions that leave the prior, and not a worse selection among those that remain. The union, instead, does not reach its bound within the 250 interactions that inference may select. Two points of this comparison stand out. The consensus nearly kept the score of the union (19 and 46, against 19 and 48) with half of its interactions, at the size of OmniPath. The interactions found by all five agents form a prior one sixth the size of OmniPath downstream of EGFR (122 interactions against 739) and still recovered 7 Overexpression interactions, against 6 for OmniPath, and 26 Correlation interactions, between Phosformer (22) and OmniPath (30). The threshold *t* = 2 of the main text was set for all benchmarks (Appendix B.4) and not on these scores.

The share of the interactions present in the OmniPath prior rose with the threshold, from 14% for the union to 19% for the consensus and 36% for the interactions found by all five agents (Table 15, Fig. 18c). Agreement thus concentrates on curated knowledge without reducing to it, since 81% of the consensus and 64% of the interactions found by every agent are absent from OmniPath. The share present in the experimental reference sets, computed on the complete merged networks, rose for Correlation. It was 7.4% for the union (95% interval 6.3–8.7%), 8.7% for the consensus (7.1–10.7%) and 12.5% for the interactions found by all five agents (9.0–17.2%). For Overexpression it was 2.0% (1.5–2.7%), 2.2% (1.5–3.4%) and 3.9% (2.2–7.1%), with intervals that overlap.

The two analyses of Appendix B.4 were repeated on the kinase network (Fig. 18). The five agents together found 1,908 distinct interactions. Of these, 48% were found by one agent, 20% by two, 9% by three, 9% by four and 13% by all five (Fig. 18a). The consensus has 984 interactions, 52% of the union. Of the network of a single agent, 22% was found by no other agent. For the interactions found by one agent, the other agents had not retrieved the supporting paper in 81% of cases, had retrieved it without keeping it in 2%, had kept it without the supporting sentence among the passages in 15%, and had read the sentence without extracting the interaction in 3% (Fig. 18b). For the interactions found by four agents, these shares were 16%, 4%, 60% and 20%. Over all 5,357 missing pairs, the supporting passage did not reach extraction in 95% of cases, and in 71% the paper was not retrieved at all. The agents therefore differed mainly in the part of the literature that they read.

### E.4 limitations

The benchmark assesses only the interactions between the kinases of one pathway. Adaptors, GTPases, phosphatases and TFs are not nodes, so most of what is known about EGF signaling is not evaluated. The reference sets are incomplete and indirect. Overexpression effects may pass through intermediates and come from 36 markers in one cell line, and correlation in one experiment supports co-regulation, not causation. In the original article, the control studies with other stimuli recovered nearly as many reference interactions as the EGF studies [14], so the score reflects the content of the prior more than the response to EGF. The RAGNO network depends on family expansion, a post hoc step that assigns the evidence of a sentence to pairs of kinases that the sentence does not individually name. Without it, only the union stays above OmniPath on Correlation (Section E.3). Later papers that restate the findings of the two held-out papers cannot be excluded. One swarm was evaluated, so the variation between swarms is not measured.

## F Reconstructing expert-curated signaling pathways

This appendix details the analysis of Section 2.6 and Table 1. The reference is SIGNOR [2], whose curators annotate every interaction with its mechanism, its effect, the paper that reports it and the sentence of that paper that supports it. We measured how much of a curated pathway each setup recovers, where a setup pairs an agent, which extracts the interactions, with a retriever, which supplies the evidence. Because SIGNOR records the supporting sentences, one retriever can supply exactly the evidence that the curators recorded, which separates reading the evidence from searching for it. The analysis complements the three benchmarks and does not replace them. A curated pathway is a selection among the interactions that the literature supports, so an interaction absent from it is unconfirmed, not wrong. Section F.1 describes the curated pathways and the task, Section F.2 the setups, Section F.3 the scoring by a language-model judge, Section F.4 the validation of this judge against human annotators, Section F.5 the extended results and Section F.6 the limitations.

### F.1 the benchmark

#### SIGNOR

SIGNOR, the SIGnaling Network Open Resource, is a database of causal interactions between biological entities, curated manually from the literature [2, 79]. An interaction is directed, from a regulator to its target, and is annotated with controlled vocabularies. Its *effect* is an up-regulation or a down-regulation of the activity or of the quantity of the target, or the formation of a complex. Its *mechanism* states how the effect occurs, for example by binding, phosphorylation or transcriptional regulation. Each interaction cites one or more papers by PubMed identifier (PMID), each with a short sentence that states the interaction, the *annotation sentence*. Interactions inferred from high-throughput screens are left out [79]. A pathway is a second layer of curation. For a biological process, such as the response of the cell to a growth factor, curators select the interactions that underlie it and assemble them into one network. A pathway is therefore not everything that the literature reports about a process, but the compact account of it that experts consider canonical. The export used here contains 143 pathways with at least one interaction.

#### Interactions

We write an interaction as *r* = (***v, e, p***), where ***v*** = (*v*_1_, *v*_2_) is the ordered pair of regulator and target, ***e*** = (*f, m*) holds the effect *f* and the mechanism *m*, and the provenance ***p*** = {(PMID_*i*_, *s*_*i*_)}_*i*_ is the set of supporting papers, each with its annotation sentence *s*_*i*_. In the EGFR pathway, for example, one interaction has ***v*** = (SRC, SHC1), mechanism *phosphorylation* and effect *up-regulates activity*, and cites one paper. The curated interactions of a pathway were built from the export in three steps. Each interaction received all the references that SIGNOR holds for it, restricted to evidence obtained in human or with no organism assigned, and an interaction left without evidence was dropped. Interactions with the same regulator, target, mechanism and effect were merged into one that keeps all their references, so two mechanisms reported for the same pair remain two interactions. A specific effect was folded into the more general one annotated for the same pair and mechanism, such as *up-regulates activity* into *up-regulates*. The interactions of a pathway form a network. We write |*V* | for the number of its nodes, the distinct entities, |*E*| for the number of its interactions and |*D*| for the number of distinct papers that these interactions cite.

#### Evaluated pathways

We evaluated the kind of network that this study generates elsewhere, the signaling cascade of a molecule from an entry outside the cell or at its membrane down to intracellular effectors such as TFs (Appendix C). In SIGNOR these are the pathways named after the molecule, or the family of molecules, at the core of a cascade, such as “EGFR Signaling” and “WNT Signaling”, whose network has at least one entry that is an extracellular entity or a receptor. There are 20 (Table 16). Two pathways with such a name, glucocorticoid receptor and retinoic acid signaling, start at a nuclear receptor and were set aside. The rule uses only the name and the structure of the curated pathway, and no output of the setups. The metabolic, disease and tumor pathways of SIGNOR describe other objects, each of which would require an instruction of its own. SIGNOR also admits nodes that are not molecules, namely *phenotypes*, such as apoptosis, and *stimuli*, such as DNA damage. Every setup was asked for molecular entities only, so we removed from the reference the interactions in which either entity is a phenotype or a stimulus, 89 of 766. The 20 pathways then hold 677 interactions among 307 distinct entities (252 proteins, 27 complexes, 21 protein families and 7 small molecules), supported by 529 distinct papers. A pathway has between 12 and 59 interactions, and 69% of the interactions cite a single paper.

**Table 16:** The 20 SIGNOR pathways evaluated. For each pathway, |*V* | is the number of nodes (distinct entities), |*E*| the number of interactions and |*D*| the number of distinct papers that the interactions cite. All are counted after the removal of the interactions that involve a phenotype or a stimulus. The last row counts each entity and each paper once over the 20 pathways.

| Pathway | \|*V*\| | \|*E*\| | \|*D*\| |  | \|*V*\| | \|*E*\| | \|*D*\| |
|---|---|---|---|---|---|---|---|
| AMPK | 21 | 29 | 30 | mTOR | 29 | 30 | 49 |
| Complement | 12 | 12 | 5 | NOTCH | 18 | 23 | 20 |
| Death receptor | 17 | 27 | 42 | Oxytocin | 37 | 40 | 32 |
| EGFR | 26 | 38 | 54 | p38 | 31 | 59 | 80 |
| Hippo | 16 | 21 | 10 | PI3K/AKT | 25 | 30 | 51 |
| IL-1 | 17 | 22 | 29 | SAPK/JNK | 23 | 38 | 39 |
| IL-6 | 19 | 25 | 33 | TNF-*α* | 21 | 31 | 48 |
| Insulin | 28 | 33 | 54 | TGF-*β* | 27 | 47 | 44 |
| Integrin | 32 | 55 | 31 | VEGF | 26 | 30 | 34 |
| Leptin | 27 | 41 | 43 | WNT | 26 | 46 | 36 |
|  |  |  |  | All 20 pathways | 307 | 677 | 529 |

#### Task

A query *q* is the name of a pathway as SIGNOR gives it. Its description is never shown. A setup returns a set of interactions 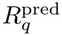 in the form of the reference, each with an ordered pair of entities, a mechanism, an effect and, when the agent reads text, its provenance. Entities are written as free text, and the language models were asked for the official human gene symbol of a protein and for one name per entity. The mechanism is one of 16 labels that follow the vocabulary of SIGNOR, and the effect is one of three classes, *up-regulates, down-regulates* and *form complex* (Appendix G.6). 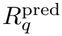 is scored against the curated interactions 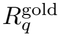 (Section F.3).

### F.2 Setups

A setup pairs an agent with a retriever (Table 1). The retriever determines the evidence that the agent receives, and the agent returns the interactions. All setups return interactions in the form of the task and were scored in the same way.

#### Agents

The first agent is GLM-5.3-Flash [51], the language model of RAGNO (Appendix B.1). The second is Claude Opus 5.5 [52], a frontier language model, run at medium effort. The third agent is INDRA [23, 24], which assembles mechanistic statements from the output of machine-reading systems, here REACH [22] and Sparser [24]. These systems are built on grammars and rules and involve no language model. INDRA read the text one paper at a time, and we applied its standard assembly, in which entities are grounded to database identifiers and discarded when they cannot be grounded, modification sites are mapped and redundant statements are merged. The curated content of SIGNOR that INDRA can also import was never used. The statements were then converted into interactions. INDRA represents a modification, such as a phosphorylation, and a regulation, an activation or an inhibition, as separate statements, whereas a SIGNOR interaction couples a mechanism with an effect. A mechanism and an effect found for the same ordered pair were coupled when they come from the same paper. A mechanism left without an effect and an effect left without a mechanism was kept as such. A complex of two entities became a binding, and a regulation of the amount of a protein a transcriptional regulation.

#### Oracle retriever

The oracle supplies the annotation sentences of the pathway, grouped by PMID, that is, the evidence from which the curators derived every interaction of the reference. The agent sees the sentences and their PMIDs. GLM-5.3-Flash read them one paper per call, with the extractor prompt of RAGNO for this analysis, so this setup differs from RAGNO in the search alone. INDRA read the same sentences. It is deterministic on them, so this setup gives a single network and has no swarm. The oracle measures reading on the evidence of the curators. It is not an upper bound for the setups that search. An annotation sentence is short and does not always name both entities (Section F.5), and an agent that searches can find the same interaction stated in other papers.

#### No retriever

The agent receives the name of the pathway and writes the interactions from what the language model retains from its training. These interactions carry no provenance. This setup was run with both language models and measures what each already knows about the pathways.

#### PubMed search

Claude Opus 5.5 received the name of the pathway and could call only the tools of the PubMed connector of Claude [53]. It searched PubMed, read the abstracts of the papers that it selected and cited as provenance papers retrieved in the session, as its prompt requires. Over the 100 runs, five agents on each of the 20 pathways, it issued 2,351 searches, which return titles, and opened 592 abstracts and only one full text.

#### OpenScholar

OpenScholar [31] answers a scientific question by alternating retrieval and synthesis: it retrieves papers, writes an answer with citations, identifies what the answer still lacks, retrieves again and rewrites. We reproduced this loop with GLM-5.3-Flash and the public search of Semantic Scholar [80], without the datastore and the fine-tuned model of the released system, so that the comparison bears on the design of the loop. The question is the first query of RAGNO for the pathway. The first round retrieves 25 papers with the name of the pathway as search, and each of at most two feedback rounds issues up to 25 follow-up queries and retrieves 5 papers for each, for at most 275 papers per pathway. Only titles and abstracts are read. A second step extracts the interactions from the final synthesis, and each citation is mapped back to the PMID of the cited paper.

#### RAGNO

RAGNO ran with its standard settings, the same as in the other benchmarks (Appendix B), with one instruction per pathway (Appendix G.6). The instruction states the scope given above and requests two attributes for each interaction, mechanism and effect, where the other benchmarks request the effect alone. No paper was held out. Unlike in the other benchmarks, the papers behind the reference are not a leak but the evidence that a reconstruction is expected to find, and the Librarian searches the literature, not curated databases. No projection was applied either. An interaction keeps the names that the agent wrote, and the judge decides whether they denote the entities of the curators (Section F.3). With INDRA as the agent, INDRA replaces the extraction stage: for each of the five RAGNOs, it read the passages that this agent sent to extraction.

#### Swarm

Each setup ran as a swarm of five agents on each pathway, with the same input and the same settings, except INDRA with the oracle retriever. The five networks were merged into the union (*t* = 1) and the consensus (*t* = 2) as in the other benchmarks (Appendix B.3), with one difference. No projection is applied here, so two agents find the same interaction when they write the same ordered pair of names, compared without regard to case. The merged interaction takes the effect that most of these agents state or, when they are tied, the one cited with more papers, then the mechanism in the same way among the agents that state this effect, and it keeps the papers of all the agents that write the pair, whatever effect and mechanism they give. The judge takes no part in the merge.

### F.3 scoring with a language-model judge

A curated interaction uses the names and the vocabularies of SIGNOR, whereas a generated interaction uses the names found in the literature or chosen by a language model. Comparing the two as strings would reject most correct interactions. One entity has many names, such as EGFR and ERBB1, or p53 and TP53. Entities and mechanisms are also stated at different levels of a hierarchy. The literature often names a family (AKT) where the curators annotated one of its members (AKT1), which is partly right, whereas another member of the family (AKT2 for AKT1) is wrong, although its name is just as close. We therefore delegated the comparison to a language model used as a judge [81], under explicit rules, and validated the judge against human annotators (Section F.4).

#### Verdicts

The judge is called once for each generated interaction. It receives the interaction and the whole curated pathway, each curated interaction as an identifier, the names of its two entities, its mechanism and its effect. Provenance is shown on neither side, so the judge compares annotations, not evidence. It selects the curated interaction that best matches the generated one, if any, and returns its identifier *g*(*r*) with three labels ***ℓ***(*r*) = (*ℓ*_*v*_, *ℓ*_*f*_, *ℓ*_*m*_), decided in this order, and a short rationale.

- *Entities, ℓ*_*v*_ ∈ {MATCH, PARTIAL, MISMATCH}. The pair is a MATCH when both entities are those of the curated interaction under any name, and PARTIAL when an entity and its counterpart are a protein and the family to which it belongs. Two different members of a family, a protein and a complex that contains it, a reversed direction, or a pair of which a single entity is found in the pathway are a MISMATCH.
- *Effect, ℓ*_*f*_ ∈ {MATCH, MISMATCH, NA}. Effects are compared after the subtypes of SIGNOR are reduced to the three classes of the task (*up-regulates, down-regulates, form complex*). The label is NA when the curated effect is unknown.
- *Mechanism, ℓ*_*m*_ ∈ {MATCH, PARTIAL, MISMATCH, NA}. The mechanism is PARTIAL when one is a more or less specific form of the other, and NA when the curators annotated none.

Effect and mechanism are judged only if the entities match at least partly, and are NA otherwise. The judge is GLM-5.3-Flash, sampled at temperature 1.0, with the same prompt in every run (Appendix G.7).

#### Match

A generated interaction matches a curated one when every component matches at least partly, thus we have

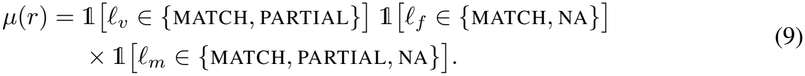

The label NA counts as satisfied, because an interaction cannot contradict an attribute that the curators left unspecified. A PARTIAL label also counts, because stating a family for one of its members, or a broader mechanism, is how the literature often reports an interaction.

#### Precision and recall

For a query *q*, precision is the share of generated interactions that match a curated interaction, and recall the share of curated interactions that at least one generated interaction recovers. It holds that

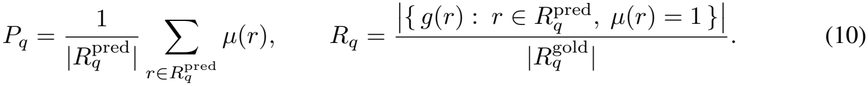

Several generated interactions that match the same curated interaction count once in the recall and each in the precision. Both are zero when a setup returns no interaction. We report the mean of each over the 20 pathways, so that every pathway weighs the same whatever its size. For single agents we report the median over the five agents of this mean, taken separately for each quantity. The two metrics do not have the same standing. Recall measures how much of the work of the curators a setup recovers. Precision is a lower bound, because a generated interaction that the curators did not select counts as an error even when the literature supports it.

### F.4 Validation of the judge against human annotators

Every score of this analysis derives from the labels of the judge. We therefore built a set of 100 cases, each made of a generated interaction and a curated pathway, had them labeled independently by human annotators and compared the labels of the judge with theirs.

#### Validation set

The set combines 75 generated interactions and 25 constructed cases. The generated interactions come from preliminary runs over the pathways of all five groups of SIGNOR, with language models and with INDRA. A random sample would mostly hold trivial cases, since about half of the interactions of these runs matched no entity pair of their pathway. We therefore stratified the sample by a measure of difficulty that does not involve the judge, the similarity between the names of the two entities of an interaction and the names and aliases of the curated entities of its pathway. Interactions were drawn from the high, the intermediate and the low range of this similarity, and among those with two close candidates. The 25 constructed cases derive from curated interactions and target failures that may be rare among real predictions: eight near misses, which change both an entity and its effect or mechanism, eleven single perturbations, such as a reversed direction or another member of the same family, and six positive controls, identical to a curated interaction up to naming.

#### Annotation

An annotator saw what the judge sees, that is, the generated interaction and the curated pathway, without supporting sentences or PMIDs on either side, so that a disagreement cannot come from evidence that the judge lacks. The one addition was a card for each curated entity, with its name, aliases, type and, for a family or a complex, its members. The annotator resolved the names of the generated interaction with UniProt, ChEBI, HGNC and OmniPath, and returned what the judge returns, the curated interaction that best matches, if any, and the three labels of Section F.3. The measure of difficulty and the labels of the judge were not shown. The 100 cases were shuffled and labeled by six volunteers at EMBL, all expert biologists, who followed a written guide. Of the cases, 75 received three labels and 25 a single one.

#### Agreement

Agreement was measured on the quantity that the analysis reports, the match of Eq. 9. For a case with three annotators, each of the three labels is the majority of the annotators, taken separately for each label, and the human match is computed from these labels. When the three annotators give three different labels, entities and mechanism take PARTIAL and the effect MISMATCH. A case with one annotator takes the labels of that annotator. The judge gave the human match in 89 of the 100 cases (Cohen’s *κ* = 0.74 [82], 95% bootstrap interval 0.58–0.87). It accepted about as many matches as the annotators, 32 cases against 29, and of the 11 disagreements it accepted 7 that the annotators rejected and rejected 4 that they accepted. On the 25 constructed cases it gave the human match in 23, among them all eight near misses. The annotators agreed less with each other than the judge agreed with them. On the 75 cases with three labels, two annotators gave the same match in 83% of the pairs (Fleiss’ *κ* = 0.59 [83], 0.41–0.74), and the judge and an annotator in 87%. Six of the 11 disagreements concern the granularity of an entity, such as a subunit and its complex, and the annotators disagreed among themselves on each of them. On inspection, three of the 11 are clear errors of the judge, all between a subunit and its complex.

### F.5 extended results

Scores are means over the 20 pathways and use the match of Eq. 9. For single agents every quantity is the median over the five agents, taken separately, so two values of a row can come from different agents. Table 17 gives the size of the networks scored in Table 1 and the papers that they cite, Table 18 and Fig. 19 the consensus thresholds and the variation between agents, Table 19 the curated interactions missed with the oracle retriever and Table 20 the cost and the time of the setups.

**Table 17:** Papers and interactions behind the reconstructions of Table 1. For each setup, |*E*| is the number of interactions of the reconstructed networks and |*D*| the number of distinct papers that these interactions cite as evidence, both over the 20 pathways together, so a paper cited in several pathways counts once. Setups with no retriever cite no paper. *Single*: median over the five agents; *Consensus* and *Union*: the merged network of the swarm, keeping the interactions found by at least two and at least one agent. A merged interaction keeps the papers of every agent that found it, so a consensus network can cite more papers than a single agent while holding fewer interactions. INDRA is deterministic on the sentences of the curators and gives a single network. The first row gives the curated reference.

|  |  | **Single** |  | **Consensus** |  | **Union** |  |
| **Agent** | **Retriever** | \|*D*\| | \|*E*\| | \|*D*\| | \|*E*\| | \|*D*\| | \|*E*\| |
|---|---|---|---|---|---|---|---|
| *SIGNOR curators* |  | 529 | 677 | – | – | – | – |
| INDRA | Oracle | 287 | 800 | – | – | – | – |
| GLM-5.3-Flash | Oracle | 512 | 1,481 | 517 | 1,580 | 521 | 2,518 |
| GLM-5.3-Flash | None | – | 656 | – | 749 | – | 1,546 |
| Claude-Opus-5.5 | None | – | 1,827 | – | 2,075 | – | 2,880 |
| Claude-Opus-5.5 | PubMed search | 464 | 721 | 1,065 | 800 | 1,202 | 1,319 |
| GLM-5.3-Flash | OpenScholar | 454 | 1,056 | 805 | 995 | 1,630 | 3,538 |
| INDRA | RAGNO | 4,291 | 16,414 | 10,040 | 14,389 | 13,107 | 46,560 |
| GLM-5.3-Flash | RAGNO | 6,021 | 21,229 | 15,937 | 17,482 | 17,602 | 55,448 |

**Table 18:** Precision, recall and size at every consensus threshold. Networks that keep, for each pathway, the interactions found by at least *t* of the five agents, for RAGNO and for GLM-5.3-Flash with the oracle retriever. Precision (*P*) and recall (*R*) are means over the 20 pathways, and interactions are totals over the pathways.

|  | RAGNO |  |  | Oracle retriever |  |  |
| Network | *P* | *R* | Interactions | *P* | *R* | Interactions |
|---|---|---|---|---|---|---|
| Union, *t* = 1 | 0.037 | 0.704 | 55,448 | 0.321 | 0.634 | 2,518 |
| Consensus, *t* = 2 | 0.070 | 0.617 | 17,482 | 0.371 | 0.582 | 1,580 |
| consensus(3) | 0.096 | 0.555 | 9,121 | 0.424 | 0.559 | 1,167 |
| consensus(4) | 0.131 | 0.522 | 5,283 | 0.447 | 0.479 | 908 |
| consensus(5) | 0.174 | 0.451 | 2,861 | 0.453 | 0.355 | 626 |

**Table 19:** Why curated interactions are missed on the curators’ own evidence. Each of the 244 curated interactions missed by the union of the five agents with the oracle retriever is assigned the single reason closest to a correct prediction (reasons are mutually exclusive). Percentages are relative to the missed interactions and to all 677 curated interactions. *Skipped intermediate* uses a window of two steps; with a window of one step it would hold 16 interactions, and with three steps 25.

| Error category | Reason | *n* | % missed | % curated |
|---|---|---|---|---|
| **Curated interactions missed** |  | **244** | **100.0%** | **36.0%** |
| **SIGNOR curation conventions**<br>(73; 29.9%) | *Multiple relations per pair.* SIGNOR records a sec-ond relation, with a different mechanism or effect subtype, on an entity pair that is already recovered; systems return one interaction per pair. | 33 | 13.5% | 4.9% |
|  | *Entity granularity and synonyms.* The pair is pre-dicted with a family member instead of the SIG-NOR protein family, a subunit instead of the com-plex (or vice versa), or with a synonym, often am-biguous, that the judge does not resolve to the SIG-NOR entity. | 38 | 15.6% | 5.6% |
|  | *Autoregulation.* Self-loops (autophosphorylation, homodimerization), rarely returned as interactions. | 2 | 0.8% | 0.3% |
| **Wrong interaction attributes**<br>(100; 41.0%) | *Wrong effect or mechanism.* Correct entity pair with a wrong mechanism (e.g. binding where SIG-NOR records relocalization) or a wrong effect (an inhibitory effect read as activating, or *form complex* for a signed binding). | 94 | 38.5% | 13.9% |
|  | *Inverted direction.* Correct entities with regulator and target swapped. | 6 | 2.5% | 0.9% |
| **Misassembled cascade**<br>(39; 16.0%) | *Skipped intermediate.* Both entities are predicted, but the regulator is linked to an entity one or two steps downstream of the target (or the target to an entity upstream of the regulator), bypassing this interaction. | 23 | 9.4% | 3.4% |
|  | *Unlinked entities.* Both entities are predicted, but never connected to each other. | 16 | 6.6% | 2.4% |
| **Entity never extracted**<br>(32; 13.1%) | *Absent or generic in the evidence.* At least one en-tity is not named in the curated evidence, or only by a generic class name (e.g. integrins, NF-κB, adeny-lyl cyclase). | 26 | 10.7% | 3.8% |
|  | *Named in the evidence.* The entity is named in the evidence, often by a variant name or abbreviation, but is not extracted. | 6 | 2.5% | 0.9% |

**Table 20:** Cost and time on the 20 SIGNOR pathways. Each row is one run of a setup over all pathways. For Claude Opus 5.5, cost is the median over five runs, with their range in square brackets, and time is the mean duration of the call for one pathway. For RAGNO, cost and time are means over the five agents, at the list price of its language model (Table 3). Interactions are the sizes of the single networks in Table 17.

| Agent | Retriever | Cost (USD) | Time per pathway (min) | Interactions |
|---|---|---|---|---|
| Claude-Opus-5.5 | None | 1.85<br>[1.76–2.36] | 0.5 | 1,827 |
| Claude-Opus-5.5 | PubMed search | 14.14<br>[12.78–17.29] | 1.6 | 721 |
| GLM-5.3-Flash | RAGNO | 18.48 | 23 | 21,229 |

**Figure 19:**
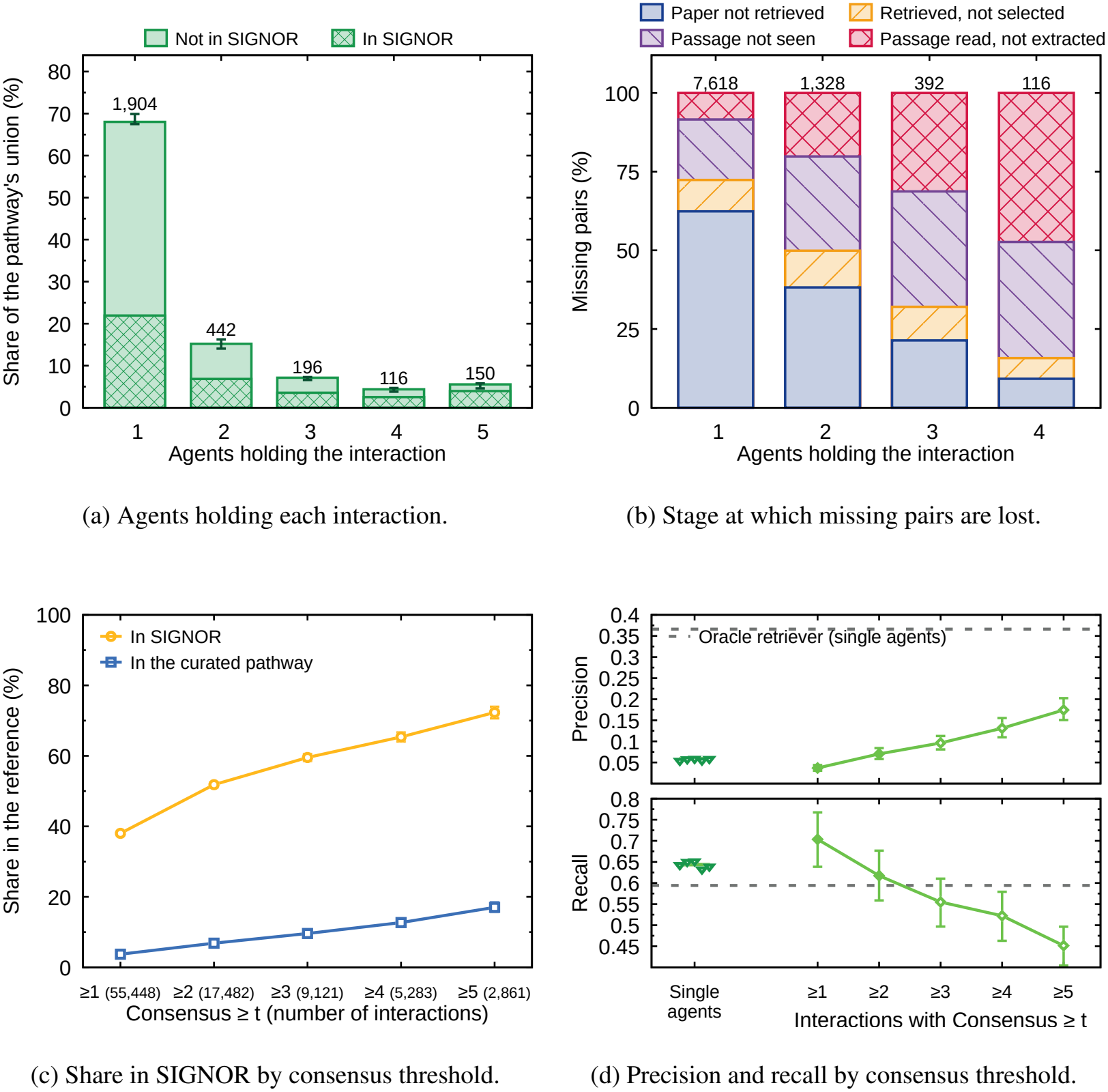
Variation between the five RAGNOs of a swarm and consensus thresholds, for the 20 pathways. (a) Share of the union of the five networks of a pathway found by exactly one to five agents. Bars are medians over the pathways and whiskers are interquartile ranges, so the bars need not add up to 100%. The median number of interactions per pathway is given above each bar, and the hatched part is in SIGNOR. (b) For each interaction and each agent that lacks it (a missing pair), the last stage that the agent reached with the evidence supporting the interaction in the other agents. Bars group the missing pairs by the number of agents that hold the interaction, and the number of pairs per pathway is given above each bar. (c) Share of the interactions found by at least *t* agents that SIGNOR documents and that match the curated pathway, with Wilson 95% intervals. (d) Precision (top) and recall (bottom) of the interactions found by at least *t* agents, with the five single agents (triangles). Error bars are 95% intervals from a bootstrap over the pathways, and the dashed line gives the median single agent with the oracle retriever.

#### Networks and papers

The union of the five RAGNOs holds 55,448 interactions that cite 17,602 papers, against 677 curated interactions from 529 papers (Table 17). A single RAGNO returned 21,229 interactions over the 20 pathways, about 1,060 per pathway, and the consensus holds 17,482. A single agent retrieved about 12,100 papers, sent the passages of 6,307 to extraction and cited 6,021. The other setups that receive only the name of the pathway returned between 656 and 1,827 interactions for a single agent, at most three times the size of the reference. With the oracle retriever, a single GLM-5.3-Flash agent returned 1,481 interactions from 512 of the 529 papers, about twice the curated number, and INDRA 800 interactions from 287 papers. RAGNO rarely cites the papers of the curators. A single agent cited 20 of the 529 (14 to 26 across the five agents), and the union 63. Of the 463 curated interactions that the union recovers, pooled over the pathways, 435 (94%) are recovered without citing any paper that the curators cite for them. RAGNO thus recovers the curated interactions from other papers.

#### Single agents

The five agents of a swarm scored close to each other. Recall ranged from 0.63 to 0.65 for RAGNO and from 0.57 to 0.61 for GLM-5.3-Flash with the oracle retriever, so every RAGNO recovered more than every agent that read the sentences of the curators.

#### Consolidation threshold

Raising the threshold trades recall for precision (Table 18, Fig. 19d). For RAGNO, recall fell from 0.70 for the union to 0.45 for the interactions found by all five agents and precision rose from 0.04 to 0.17, while the network shrank from 55,448 to 2,861 interactions. With the oracle retriever, recall fell from 0.63 to 0.36. The recall of RAGNO was above that of the oracle agents at every threshold except *t* = 3, where the two are level. The threshold *t* = 2 of the main text was set for all benchmarks (Appendix B.4).

#### Variation between agents

Of the union of the five RAGNOs, pooled over the 20 pathways, 68.5% was found by one agent, 15.1% by two and 5.2% by all five (Fig. 19a). As in the other benchmarks (Appendix B.4), the agents differ mainly in the papers that they read. For an interaction found by one agent, the other agents had not retrieved its supporting paper in 62% of cases and had read the supporting sentence without extracting the interaction in 9% (Fig. 19b). For an interaction found by four agents, these shares were 10% and 46%.

#### Interactions outside the curated pathway

Most interactions of a RAGNO network match no curated interaction of their pathway. We compared them with all the human interactions of SIGNOR (43,570 relations, downloaded on 16 October 2026). An interaction counts as documented when SIGNOR holds a relation between its two entities, in either direction and allowing one level of family or complex membership. Of the 55,448 interactions of the union, 3.7% match the curated pathway and 4.2% are near misses on it, such as a correct pair with another effect or mechanism, an inverted direction or a link between two entities that the curated pathway connects in two to four steps. A further 31.0% are documented in SIGNOR outside the pathway, 48.4% are absent from SIGNOR and 12.6% carry a name that could not be resolved. For the consensus these shares are 6.9%, 7.2%, 39.3%, 39.1% and 7.5%. About a third of the union and two fifths of the consensus thus connect pairs of entities that SIGNOR documents outside the pathway, which supports reading precision as a lower bound. The share documented in SIGNOR rises with the threshold, from 38% for the union to more than 70% for the interactions found by all five agents (Fig. 19c). Absence from SIGNOR does not make an interaction wrong, and these interactions were not verified.

#### Curated interactions missed on the curators’ evidence

With the oracle retriever, the agents read the sentences from which the curators derived every interaction of the reference. The union of the five GLM-5.3-Flash agents still missed 244 of the 677 curated interactions (36.0%, pooled over the 20 pathways). Table 19 assigns each of them to one reason. The reasons are assigned by rules, from the verdicts of the judge, the curated network and the aliases of SIGNOR. They are tested in a fixed order, from an agent almost returning the interaction to no agent naming its entities, and the first that applies is kept. For the last category, whether the annotation sentences name the entity was checked by hand for 14 interactions and by a search of its names and aliases for the other 18. The agents rarely missed the entities. In 212 of the 244 interactions (87%) both entities were extracted. The largest category (100 interactions, 41%) holds correct pairs with a mechanism or an effect that differs from the curated one, or with the direction inverted. The second (73, 30%) reflects conventions of SIGNOR: a second relation on a pair that was already recovered, an entity stated at another level of granularity or under a synonym that the judge does not resolve, and self-loops. In a third category (39, 16%) both entities were extracted but the cascade was assembled differently, with an intermediate skipped or the two entities never linked. Only 32 interactions (13%) involve an entity that was never extracted, and in 26 of them the annotation sentences do not name the entity, or name it only by a generic class. By the same search, the annotation sentences of 185 of the 677 curated interactions (27%) do not name both entities, an upper bound because the search misses variant names. Most of these interactions were recovered by at least one other setup. The swarm of RAGNOs recovered 105 of the 244, 50 of them correct pairs for which the oracle agents gave another effect or mechanism, and the setups of Table 1 together 152.

#### Cost and time

Table 20 compares one RAGNO with Claude Opus 5.5, with and without PubMed search, on the 20 pathways. A run of RAGNO over the 20 pathways cost $18.5, close to the $14.1 of Opus 5.5 with PubMed search and ten times the $1.85 of the same model with no retriever. It returned about 30 and 12 times more interactions, respectively, which amounts to $0.87 per 1,000 interactions against $19.6 and $1.01. It was also slower, with 23 minutes per pathway against less than 2. The cost of Claude Opus 5.5 is the one that its client computes from the token counts at list prices.

### F.6 limitations

Most limits come from the reference. A curated pathway is a selection made by experts, not the complete set of interactions that the literature supports. Recall can be read as stated, but precision cannot: an interaction outside the curated pathway may be peripheral, recent or simply not selected, and the analysis does not tell these cases from errors. The evaluated pathways are 20 signaling cascades with an entry at the membrane, and the results do not extend to the metabolic, disease and tumor pathways of SIGNOR, which are organized differently. Removing phenotypes and stimuli restricts the comparison to molecules and drops the links from a cascade to its cellular outcomes. The oracle retriever supplies annotation sentences, which the curators chose because they state the interaction, sometimes after editing. It measures reading on this text and not on full papers, and it does not bound the recall of a setup that searches.

The setups do not isolate every factor. PubMed search was run with Claude Opus 5.5 only, and OpenScholar and RAGNO with GLM-5.3-Flash only. Each retriever can therefore be compared with its language model without a retriever, but PubMed search cannot be compared with the other two retrievers under one model. OpenScholar is represented by our reproduction of its loop on a public search interface, not by the released system. No restriction of a search addresses what a language model retains from its training, which may include SIGNOR itself, and the setups with no retriever measure this contribution. One swarm was evaluated for each pathway, so the variation between swarms is not measured. Finally, agreement with a curated pathway shows that a network contains what curators consider established. It shows neither that the rest of the network is wrong nor that the network serves an analysis, which is what the other benchmarks measure.

## G Prompts

An instruction consists of a first query, a loop prompt and an extractor prompt (Appendix B.1). The four analyses of this study use four instructions, whose prompts follow one structure and are largely parallel. This appendix does not reproduce them in full. It summarizes them, so that what the instructions share and where they differ can be read directly. Section G.1 gives the template that the loop prompts and the extractor prompts follow. Section G.2 compares what each instruction writes into it. Sections G.3 to G.6 then reproduce, for each instruction, the parts that define the network: the first query, the scope as stated in the loop prompt, and the evidence criterion and the effect vocabulary of the extractor prompt. Section G.7 reproduces in full the prompt of the language-model judge that scores the reconstructed pathways. The original prompts will be available in the code repository (https://github.com/petroni-lab/ragno). Text in braces, such as {target_pathway}, is a placeholder filled in at run time. Text in angle brackets, such as ⟨scope ⟩, is a slot: a part that each instruction writes in its own words.

### G.1 shared template

The loop prompts of the four instructions have the same sections in the same order, and so do the extractor prompts. The two templates below keep the text that the instructions share and replace the rest with slots. A shared sentence that changes only in the name of the network or of its entities carries a slot for that name: ⟨relation ⟩, ⟨entity ⟩, ⟨edge ⟩ and ⟨network ⟩ read, for example, direct interaction, protein, pathway edge and pathway in the instruction for ligand cascades, and regulation, gene, regulon edge and regulon in the instruction for regulons. Where a shared sentence differs between instructions in minor wording, the template shows one version. The tags that close each prompt and carry its inputs are set on one line each.

#### LOOP PROMPT

~~~
You are a literature-search agent specialized in molecular biology and ⟨field⟩. You work from
↪ the published literature to understand ⟨what the network describes⟩ and to recover the
↪ evidence needed to reconstruct ⟨the network⟩. Your role is to identify what still needs to
↪ be understood and formulate self-contained search questions that retrieve relevant
↪ molecular evidence. Follow the biological scope below when deciding which ⟨entities and
↪ relations⟩ to investigate.
# BIOLOGICAL CONTEXT
⟨biological context⟩
# SCOPE
⟨scope⟩
- Human biology: prefer human cells or tissues, accept studies whose organism is unspecified,
↪ exclude evidence explicitly assigned to non-human organisms.
# TASK
Select useful papers from the latest context searches and plan the next context and specific
↪ queries together. Assess coverage from the returned evidence; there is no synthesis
↪ summary.
# INPUTS
-`previous_searches`: earlier queries and their retained evidence. Context queries show only
↪ papers selected when their batch was reviewed. Specific queries retain all their returned
↪ papers after the per-query cap. `null` in the first round.
-`last_searches`: the latest queries and their evidence. Context queries include every
↪ returned paper; specific queries include their first retained papers. The first batch is
↪ the initial context query with all its evidence.
-`eligible_context_pmids`: the numeric PMIDs available for selection from the latest context
↪ queries in `last_searches`.
- `max_context_queries` and `max_specific_queries`: independent ceilings for the two query
↪ arrays. Both zero means review the last context evidence only; return both arrays empty.
# SELECT CONTEXT EVIDENCE
Read all latest context passages and select every paper containing ⟨a relation within scope⟩.
↪ Explicit review evidence is eligible. Select by the passages, not popularity, title or
↪ whether they confirm a premise. ⟨keep every paper that supports a relation, not one
↪ representative⟩
- Return only IDs listed in `eligible_context_pmids`. Never select a history-only or
↪ specific-only PMID, or an article with no numeric PMID.
- Specific-query papers are already retained automatically and must not be selected again.
↪ There is no numerical cap on selected context PMIDs.
- No useful latest context paper means `selected_pmids: []`; previous selections remain in the
↪ ledger.
# PLAN BOTH QUERY TYPES
⟨search plan⟩
# OUTPUT
Return one valid JSON object without explanatory text:
```json
{“context_queries”: [⟨example⟩], “specific_queries”: [⟨example⟩], “selected_pmids”:
↪ [“12345678”]}
```
<target_⟨type⟩> {target_pathway} </target_⟨type⟩>
<previous_searches> {previous_searches} </previous_searches>
<last_searches> {last_searches} </last_searches>
<eligible_context_pmids> {eligible_context_pmids} </eligible_context_pmids>
<max_context_queries> {max_context_queries} </max_context_queries>
<max_specific_queries> {max_specific_queries} </max_specific_queries>
~~~

#### EXTRACTOR PROMPT

~~~
You are a biological-curation agent specialized in molecular biology and ⟨field⟩. Your role is
↪ to identify the ⟨relations⟩ supported by the retrieved evidence and annotate their entities
↪ and causal effects. Follow the biological scope below when deciding which ⟨relations⟩ to
↪ extract.
# BIOLOGICAL CONTEXT
⟨biological context⟩
# SCOPE
⟨scope, restated as an extraction task⟩
- Human biology: prefer human cells or tissues, accept studies whose organism is unspecified,
↪ exclude evidence explicitly assigned to non-human organisms.
# TASK
You are given the ⟨target⟩ and retrieved evidence grouped by paper. Analyze every retrieved
↪ passage, extract all the ⟨relations⟩ within scope that it states, and represent each as an
↪ annotated edge, following the rules below. The retrieved passages must support every ↪ ⟨relation⟩ you output. Identify the upstream and downstream ⟨entities⟩ using the naming ↪ rules below, determine the causal effect, and attach the supporting PMID and sentence.
# INPUTS
- `target_⟨type⟩`: the ⟨target⟩, as the gene symbol the ⟨network⟩ names it by, followed in
↪ parentheses by its usual names when they differ.
- `evidences`: the retrieved passages, one block per paper in `<pmid_ID>…</pmid_ID>` tags.
↪ Spans of one paper are separated by `||`.
# HOW TO USE THE EVIDENCE
- The retrieved evidence is the only source of annotated edges. Output an edge only when a
↪ sentence in that evidence supports it.
⟨evidence criterion⟩
- Use the naming rules below to interpret each ⟨relation⟩.
# ANNOTATION RULES
For each evidence, you need to perform two sequential decisions:
1. Node-level annotation;
2. Edge-level annotation.
The outputs of both are aggregated in a JSON object that represents ⟨an edge⟩. Full rules
↪ below:
## Node-level annotation
The goal is to identify the upstream and downstream ⟨entities⟩ for each supported ⟨relation⟩.
↪ Annotate them as `entity_a` and `entity_b` using these conventions.
### Entity names
-Use the official human gene symbol as the ⟨entity⟩ label. Normalize well-established aliases
↪ when the molecular identity is clear. Do not resolve an ambiguous alias to a specific
↪ ⟨entity⟩ without sufficient context.
⟨naming rules⟩
-Use one consistent label for the same ⟨entity⟩ throughout the output. Do not append synonyms,
↪ database identifiers, organism names, activation states or phosphorylation sites to the
↪ label; keep these details in the supporting sentence.
## Edge-level annotation
The goal is to annotate the edge attribute for the extracted entities. The field to annotate
↪ is: `effect`. The possible values that this field can have are listed below:
### Effect Vocabulary
⟨effect vocabulary⟩
# OUTPUT FORMAT
Each annotated ⟨edge⟩ must contain these fields:
```json
{
  “entity_a”: “upstream/source entity name”,
  “entity_b”: “downstream/target entity name”,
  “effect”: “effect label”,
  “provenance”:
  [
  {“PMID” : “PubMed ID of evidence”, “sentence”: “supporting sentence for this edge”},
  …
  ]
}
```
The final output is a list of JSONs, i.e. the annotated ⟨network⟩, as described above.
FIELD MEANINGS:
- `entity_a`: the source endpoint.
- `entity_b`: the target endpoint.
- `effect`: what happens to `entity_b` as a consequence of `entity_a`, chosen from the
↪ allowable effects.
- `provenance`: a list of JSONs with a `PMID` field describing PubMed IDs supporting the
↪ relation, and a `sentence` field with the supporting sentence. Copy the numeric IDs from ↪ the `<pmid_ID>` evidence tags. For the same pair and effect, use one edge with all its ↪ supporting sentences.
Extract the ⟨relations⟩ supported by the evidences below.
<target_⟨type⟩> {target_pathway} </target_⟨type⟩>
<evidences> {evidences} </evidences>
Respond with one valid JSON array containing all ⟨edges⟩. Do not add explanatory text or
↪ comments.
~~~

The instruction for canonical pathways requests the mechanism as a second attribute (Section G.6), so its extractor prompt annotates two fields and its output carries a mechanism entry.

### G.2 What each instruction specifies

Table 21 summarizes the slots that define the network, and Table 22 the search plan of the loop prompt. Besides its three prompts, the instruction for ligand cascades has three further prompts that resolve sign conflicts (Section G.3); the other instructions have none. The four plans share three rules. A relation is established only by a passage that reports it: the co-mention of two entities, an earlier query or a selected paper does not establish it. Candidates that come from established knowledge of the biology, and not from the retrieved passages, are hypotheses to verify. Queries are self-contained questions that name an entity by its symbol and a well-established alias, and a question already answered is not repeated. In the instructions for ligand cascades, regulons and kinase networks, each round also pursues the core of the network and its expansion together.

**Table 21:** What the four instructions specify. Each column summarizes the prompts of one instruction. “Compared with” is the measurement against which, according to the prompts, the network will be evaluated. “Not addressed” means that the prompts state no rule.

|  | **Ligand cascade** | **TF regulon** | **Kinase network** | **Canonical pathway** |
|---|---|---|---|---|
| Network | how a ligand changes the activity of TFs, and through which steps | the genes that a regulator activates or represses | the kinases that respond to a stimulus, and how they regulate one another | the well-established relations of the cascade of a pathway |
| Nodes | proteins, complexes, small molecules | the regulator and its target genes | protein kinases only | proteins, families, complexes, small molecules |
| Edges | direct interaction between two entities | from the regulator to a target gene | kinase to kinase, directly or through other proteins | direct interaction between two entities |
| Compared with | TF activities after stimulation | gene expression after knockdown or knockout | phosphoproteomic kinase activities | not stated |
| Attributes | effect (2 labels) | effect (2 labels) | effect (2 labels) | mechanism (16 labels), effect (3 labels) |
| Sign not established | interaction omitted | regulation omitted | edge kept, with a null effect | not addressed |
| Families and groups | kept as named unless members are identified | only the genes that are identified | kept as named unless a member is identified | not addressed |

**Table 22:** How the four instructions direct the search. Each column summarizes the search plan of one loop prompt (slot ⟨search plan ⟩ of the template) and its rule for papers and context queries.

|  | **Ligand cascade** | **TF regulon** | **Kinase network** | **Canonical pathway** |
|---|---|---|---|---|
| Priority | routes from the receptor through proximal kinases and adaptors to the TFs; missing intermediates for the TFs; unclear signs | well-established targets of the regulator; targets without a sign or with conflicting signs | core pairs: receptor-proximal connections and consecutive kinase tiers, then feedback and cross-tier regulation | branches with undocumented connecting pairs; components documented only as a source or only as a target |
| Expansion | one step at a time, into alternative, cell-type-specific and ligand-distinguishing routes; a mechanism shared with other stimuli is expanded once the ligand is shown to engage it | one program at a time: cell types, tissues and processes where the regulator acts, targets shared with partner regulators, repressed targets | one step at a time from the kinases in the network: targets of the effector kinases, regulators of the responding kinases, crosstalk between branches | tracing of the pathway from its entry point through hubs, branches, terminal effectors, regulation and feedback |
| Specific query | one ordered pair: whether the first entity directly increases or decreases the activity of the second | one target gene: whether the regulator controls its transcription, and whether it activates or represses it | one ordered kinase pair: whether the first regulates the activity or phosphorylation of the second, directly or through intermediates | one regulator–target pair: direct evidence, including a missing mechanism, effect or molecular context |
| Context query | a component whose partners are unknown, with two to four candidate partners | a biological program, cell type or class of genes, with two to four candidate targets | a kinase whose partners are unknown, with two to four candidate partner kinases | receptors, hubs, branches, regulators and missing intermediates, with their surroundings |

### G.3 signaling cascade from a ligand to transcription factors

The blocks below belong to the instruction that generates the ligand cascades of Appendix C. They are followed by the three prompts that resolve the sign conflicts described in Section C.3, which are specific to this analysis and are reproduced in full. The placeholders {pathway_name} and {target_pathway} are set to the ligand, named by its gene symbol and, where needed, its usual names.

#### First query

~~~
Retrieve published passages on how stimulation of human cells with the ligand {pathway_name}
↪ changes the activity of transcription factors. Which receptor subunits does it bind, and
↪ which molecule acts on which along each route from the receptor to a responding
↪ transcription factor? Cover the receptor subunits and co-receptors, the receptor-proximal
↪ kinases and adaptors, the transducers and branches downstream of them, including
↪ alternative and cell-type-specific routes, and the transcription factors activated or
↪ repressed after stimulation. Report whether each step increases or decreases the activity
↪ of its target, including inhibitory steps such as an inactivating phosphorylation or the
↪ degradation of an inhibitor. Prefer evidence from human cells, include studies whose
↪ organism is unspecified, and exclude evidence explicitly assigned to non-human organisms.
~~~

#### Scope

~~~
Reconstruct the **ligand response network** of human signaling pathways: how stimulation with
↪ the target ligand changes the activity of transcription factors, and through which steps.
- It covers the ligand binding its receptor subunits and co-receptors, the receptor-proximal
↪ kinases and adaptors, the transducers and branches downstream of them, and the
↪ transcription factors whose activity responds. Every route ends on a transcription factor.
- Steps that inhibit their target along a route are in scope with their sign, such as an
↪ inactivating phosphorylation (AKT1 on FOXO3) or the degradation of an inhibitor (NFKBIA).
↪ Feedback inhibitors induced by the response (SOCS, CISH, SMAD6/7, DUSP, USP18) are in
↪ scope only through their direct target, never as a step from the ligand or its receptors.
- Established alternative routes are in scope, including non-canonical, receptor-specific and
↪ cell-type-specific ones. A step between two transducers, or from a transducer to a
↪ transcription factor, is in scope when the ligand engages the upstream entity.
- Nodes are proteins, protein complexes and small molecules such as second messengers. Never
↪ cellular phenotypes or processes (proliferation, apoptosis, migration, …), never stimuli ↪ or conditions (stress, DNA damage, hypoxia, …), and never drugs or the target genes of ↪ transcription factors.
~~~

#### Evidence criterion

~~~
- A sentence supports an edge from A to B when it states that A acts directly on B: binds,
↪ phosphorylates, dephosphorylates, ubiquitinates, cleaves, relocalizes or otherwise
↪ modifies or activates it.
- An effect stated without its intermediate steps supports no edge: “IL-6 induces STAT3
↪ phosphorylation” supports no IL6 → STAT3 edge. The ligand’s own edges go only to the
↪ receptor subunits, co-receptors and binding partners it acts on directly.
- Annotate a feedback inhibitor’s direct action on its target, never its induction by the
↪ ligand, its receptors or a transcription factor.
- Read every passage of every block and annotate every interaction within scope that it states,
↪ not only the main one of its block. When a passage describes a chain, annotate each
↪ consecutive step it states.
~~~

#### Effect vocabulary

~~~
`effect` is mandatory: every edge carries one of these two labels, the one supported by the
↪ evidence.
- `up-regulates`: `entity_a` increases the activity of `entity_b`: it activates it, adds an
↪ activating modification, removes an inhibitory one, or recruits it to relay the signal.
↪ The ligand binding its signaling receptor up-regulates the receptor.
- `down-regulates`: `entity_a` decreases the activity of `entity_b`: it adds an inhibitory
↪ modification, removes an activating one, degrades or sequesters it.
### Interpreting the evidence
- Sign describes functional activity. Changes in abundance, phosphorylation, nuclear
↪ localization or DNA binding do not alone establish activation or inhibition.
- Distinguish activating and repressive molecular forms; do not collapse them into one
↪ gene-level effect without supporting evidence.
- Distinguish forward signaling from feedback onto upstream signaling; inhibition alone does
↪ not establish feedback.
- Use the stated stimulus and molecular context to interpret the effect. Other-stimulus
↪ evidence remains eligible but does not establish engagement by the target ligand. Preserve
↪ context in supporting sentences; do not invent it.
- Omit interactions whose sign is not established rather than guess; never output `null` or
↪ another effect label. For opposite supported effects on the same pair, emit one edge per
↪ effect with its own provenance.
~~~

#### Sign conflict: query

~~~
You are a literature-search agent specialized in molecular biology and signaling pathway
↪ reconstruction. You work from the published literature to understand how a ligand’s signal
↪ is transmitted from its receptors to transcription factors and to recover the evidence
↪ needed to reconstruct a signaling pathway as a signed directed graph. Your role is to
↪ formulate one self-contained search question that retrieves the evidence needed to decide
↪ the effect of an interaction extracted with opposite effects.
# BIOLOGICAL CONTEXT
A pathway is a curated directed biological graph about a target biological process. Here the
↪ pathway is read as the response of human cells to one ligand: the routes through which its
↪ signal reaches transcription factors, and whether it increases or decreases their
↪ activity. Pathway edges describe how an upstream entity increases or decreases the
↪ activity of a downstream entity, and each ordered pair of entities must carry one effect:
↪ a wrong sign on one step reverses every route below it.
# TASK
You are given the edges extracted for one ordered pair of entities: some state that the
↪ upstream entity up-regulates the downstream entity, others that it down-regulates it, each ↪ with its supporting sentences. Write one question for the literature search whose answer ↪ decides which effect holds in the response to the target ligand.
# INPUTS
- `target_ligand`: the ligand, as the gene symbol the network names it by, followed in
↪ parentheses by its usual names when they differ.
- `edges`: the conflicting edges, one block per edge in `<edge_ID>…</edge_ID>` tags, each
↪ with its `entity_a`, `entity_b`, `effect` and supporting sentences with their PMIDs.
# QUESTION RULES
- Read every edge and its sentences first. Identify what each sentence actually states and
↪ what could explain the disagreement: an activating versus an inhibitory modification, a
↪ change in amount read as a change in activity, an effect through intermediates or
↪ feedback, a different isoform or a different molecule with a similar name, or a cell-type-
↪ or stimulus-specific effect.
- Ask whether the upstream entity directly increases or decreases the activity of the
↪ downstream entity, and name the aspect that would settle the disagreement, such as the
↪ functional consequence of the modified site.
Ask for evidence supporting either effect, including evidence against one of them.
Name both entities by gene symbol and a well-established alias (for example “PTPN11
↪ (SHP2)”). State the ligand as the stimulus when the sentences report the interaction after
↪ its stimulation.
- Write one self-contained question in natural language. Scope it to human biology: prefer
↪ human cells or tissues, accept studies whose organism is unspecified, exclude evidence
↪ explicitly assigned to non-human organisms.
# OUTPUT
Return one valid JSON object without explanatory text:
```json
{“query”: “In human cells, does AKT1 directly increase or decrease the activity of FOXO3, and
↪ is its phosphorylation of FOXO3 activating or inhibitory?”}
```
<target_ligand>
{target_pathway}
</target_ligand>
<edges>
{edges}
</edges>
~~~

#### Sign conflict: resolution

~~~
You are a biological-curation agent specialized in molecular biology and signaling pathway
↪ reconstruction. Your role is to resolve an interaction extracted with opposite effects:
↪ decide from the evidence which effect holds, and keep only the edges that state it. Follow
↪ the rules below when weighing the evidence.
# BIOLOGICAL CONTEXT
A ligand changes the activity of transcription factors through a chain of direct molecular
↪ interactions that starts at its receptors. Each edge goes from an upstream entity to a
↪ downstream entity, with its effect on the downstream entity’s activity. Each ordered pair
↪ of entities must carry one effect: a wrong sign on one step reverses every route below it.
# TASK
You are given the edges extracted for one ordered pair of entities, stating opposite effects,
↪ each with its supporting sentences, and additional evidence retrieved for this
↪ interaction. Decide which effect the evidence supports for the activity of the downstream ↪ entity in the response to the target ligand, and return the IDs of the edges to keep. The ↪ edges you do not return are removed from the pathway.
# INPUTS
- `target_ligand`: the ligand, as the gene symbol the network names it by, followed in
↪ parentheses by its usual names when they differ.
- `edges`: the conflicting edges, one block per edge in `<edge_ID>…</edge_ID>` tags, each
↪ with its `entity_a`, `entity_b`, `effect` and supporting sentences with their PMIDs.
- `evidences`: the passages retrieved for this interaction, one block per paper in
↪ `<pmid_ID>…</pmid_ID>` tags. Spans of one paper are separated by `||`. It may be empty.
# HOW TO USE THE EVIDENCE
- Decide from the edges’ sentences and the retrieved evidence only; do not use outside
↪ biomedical knowledge.
- The effect is on the downstream entity’s activity, not on its amount or phosphorylation
↪ level: an inhibitory phosphorylation, a degradation or a sequestration down-regulates it,
↪ and a change in mRNA or protein amount is not a change in activity.
- Prefer evidence that states the interaction directly and mechanistically over evidence that
↪ reports a correlation, a change in expression or an effect through intermediates or
↪ feedback.
- Prefer evidence from human cells, and evidence from cells stimulated with the target ligand.
- Discard evidence about a different molecule with a similar name or another product of the
↪ same gene (for example inhibin A for activin A), or about a different interaction.
- Weigh what the evidence states, not how many sentences repeat it.
# SELECTION RULES
- Choose one effect and return the IDs of every edge that states it, and only those. Never
↪ return edges with different effects.
- Return at least one ID: choose the effect the evidence supports best, even when the support
↪ is weak.
Return only IDs listed in `edges`.
# OUTPUT
Return one valid JSON object without explanatory text:
```json
{“edge_ids”: [“2”], “reasoning”: “one to three concise sentences”}
```
FIELD MEANINGS:
- `edge_ids`: the IDs of the edges to keep, from the `<edge_ID>` tags.
- `reasoning`: why the evidence supports the kept edges’ effect over the other, citing the
↪ PMIDs it relies on.
<target_ligand>
{target_pathway}
</target_ligand>
<edges>
{edges}
</edges>
<evidences>
{evidences}
</evidences>
~~~

#### Sign conflict after name mapping

~~~
You are a biological-curation agent specialized in molecular biology and signaling pathway
↪ reconstruction. Your role is to resolve an interaction that reached the pathway with
↪ opposite effects under different names: decide from the evidence which edge holds, and
↪ keep only that edge. Follow the rules below when weighing the evidence.
# BIOLOGICAL CONTEXT
A ligand changes the activity of transcription factors through a chain of direct molecular
↪ interactions that starts at its receptors. Each edge goes from an upstream entity to a
↪ downstream entity, with its effect on the downstream entity’s activity. A wrong sign on
↪ one step reverses every route below it.
# WHY THESE EDGES MEET
The edges were extracted one paper at a time, so the same molecule can be written under
↪ different names: an alias and its official symbol, a family and one of its members. Before
↪ the pathway is used, every name is mapped to human gene symbols, one node per gene, and a
↪ family name stands for each of its members. The edges below all map onto the same ordered ↪ pair of nodes, `node_pair`, but state opposite effects. That pair can carry one edge only.
# TASK
You are given the edges that map onto `node_pair`, each with the names it was written with and
↪ its supporting sentences, and the evidence of the papers they cite. Decide which edge best
↪ describes the effect of the upstream node on the activity of the downstream node in the ↪ response to the target ligand, and return its ID. Also report any edge whose names do not ↪ refer to the molecules of `node_pair`.
# INPUTS
- `target_ligand`: the ligand, as the gene symbol the network names it by, followed in
↪ parentheses by its usual names when they differ.
- `node_pair`: the upstream and downstream nodes, as human gene symbols, that the edges map
↪ onto.
- `edges`: the edges, one block per edge in `<edge_ID>…</edge_ID>` tags, each with
↪ `entity_a` and `entity_b` as written, `effect`, and its supporting sentences with their
↪ PMIDs. When an edge cites more papers than are shown, the block says how many.
- `evidences`: the passages of the papers the edges cite, one block per paper in
↪ `<pmid_ID>…</pmid_ID>` tags, each shown once even when several edges cite it. Spans of
↪ one paper are separated by `||`.
# HOW TO USE THE EVIDENCE
- Decide from the edges’ sentences and the evidence only; do not use outside biomedical
↪ knowledge.
- Read each supporting sentence in its passage: check which molecule each name refers to,
↪ whether the effect is stated on the downstream entity’s activity, and in which cells and
↪ after which stimulus.
- The effect is on the downstream entity’s activity, not on its amount or phosphorylation
↪ level: an inhibitory phosphorylation, a degradation or a sequestration down-regulates it,
↪ and a change in mRNA or protein amount is not a change in activity.
- Prefer evidence that states the interaction directly and mechanistically over evidence that
↪ reports a correlation, a change in expression or an effect through intermediates or
↪ feedback.
- Prefer evidence from human cells, and evidence from cells stimulated with the target ligand.
- Weigh what the evidence states, not how many sentences or papers repeat it.
- Return exactly one edge ID in `edge_id`: the edge the evidence supports best. Return only
↪ IDs listed in `edges`.
# OUTPUT
Return one valid JSON object without explanatory text:
```json
{“edge_id”: “2”, “reasoning”: “one to three concise sentences”}
```
FIELD MEANINGS:
- `edge_id`: the ID of the edge to keep, from the `<edge_ID>` tags.
- `reasoning`: why the evidence supports the kept edge’s effect over the others, citing the
↪ PMIDs it relies on.
<target_ligand>
{target_pathway}
</target_ligand>
<node_pair>
{node_pair}
</node_pair>
<edges>
{edges}
</edges>
<evidences>
{evidences}
</evidences>
~~~

### G.4 Signed target genes of a transcription factor

The blocks below belong to the instruction that generates the regulons of Appendix D. The placeholders {pathway_name} and {target_pathway} are set to the transcription factor, named by its gene symbol and, where needed, its usual names (Section D.2).

#### First query

~~~
Retrieve published passages on which genes the transcriptional regulator {pathway_name}
↪ controls in human cells. Which target genes does it activate, and which does it repress?
↪ Cover its well-established direct targets, the targets it regulates in different cell
↪ types, tissues and biological programs, and the genes it represses as well as those it
↪ activates. Include evidence that it binds a gene’s promoter or enhancer and regulates it,
↪ such as chromatin immunoprecipitation, binding or reporter assays, and evidence that
↪ knocking down, knocking out or overexpressing it changes a gene’s transcription or mRNA
↪ level. Report whether it increases or decreases the transcription of each target gene.
↪ Prefer evidence from human cells, include studies whose organism is unspecified, and
↪ exclude evidence explicitly assigned to non-human organisms.
~~~

#### Scope

~~~
Reconstruct the **transcriptional regulon** of the target regulator: the genes whose
↪ transcription it activates or represses in human cells.
- Every edge starts at the target regulator and ends at one target gene. Regulations of genes
↪ by other regulators are out of scope, even when the same paper reports them.
- A gene is a target when the evidence establishes that the regulator controls its
↪ transcription: binding to its promoter, enhancer or another regulatory region with an ↪ effect on its transcription, a reporter assay on its regulatory region, a change in its ↪ transcription or mRNA level after knocking down, knocking out, inhibiting or
↪ overexpressing the regulator, or a statement that it is a target gene of the regulator.
- Targets regulated in any cell type, tissue or condition are in scope, repressed as well as
↪ activated ones.
- Effects on a protein’s activity, stability, modification or localization are not
↪ transcriptional regulation. An effect the evidence attributes to another regulator that ↪ the target regulator controls belongs to that regulator: “X induces Y, which activates Z” ↪ makes Y a target of X, not Z.
- Nodes are the regulator and genes, named by official human gene symbols, including
↪ non-coding RNA genes. Never cellular phenotypes or processes (proliferation, apoptosis,
↪ differentiation, …), never stimuli or conditions (stress, DNA damage, hypoxia, …), and
↪ never gene sets, pathways or signatures.
~~~

#### Evidence criterion

~~~
- A sentence supports an edge from the regulator to gene B when it states that the regulator
↪ binds B’s promoter, enhancer or another regulatory region and regulates it; that the
↪ regulator activates, induces, represses or silences B’s transcription, or its promoter or
↪ reporter activity; that knocking down, knocking out, inhibiting, mutating or
↪ overexpressing the regulator changes B’s transcription or mRNA level; or that B is a
↪ target gene of the regulator.
- The regulator must be identified. A statement about a family or complex (“NF-kappaB”,
↪ “AP-1”, “E2Fs”) supports an edge only when the passage identifies the target regulator as
↪ the acting member (for example “the p65 subunit of NF-kappaB”).
- A change in B’s protein level, activity, stability, modification or localization does not
↪ alone establish transcriptional regulation. An effect the passage attributes to another
↪ regulator that the target regulator controls supports no edge to B: “X induces Y, which ↪ activates Z” supports the edge from X to Y only.
- Read every passage of every block and annotate every regulation within scope that it states,
↪ not only the main one of its block. When a passage lists several regulated genes, annotate
↪ each of them.
~~~

#### Effect vocabulary

~~~
`effect` is mandatory: every edge carries one of these two labels, the one supported by the
↪ evidence.
- `up-regulates`: the regulator increases the transcription of `entity_b`: it activates,
↪ induces or derepresses its transcription, or its promoter or reporter activity.
- `down-regulates`: the regulator decreases the transcription of `entity_b`: it represses or
↪ silences its transcription, or its promoter or reporter activity.
### Interpreting the evidence
- For perturbation evidence, determine what the measured change means before assigning the
↪ effect. If knocking down, knocking out or inhibiting the regulator decreases the
↪ transcription or mRNA level of `entity_b`, or overexpressing it increases it, the
↪ regulator up-regulates `entity_b`; the opposite pattern means the regulator down-regulates
↪ `entity_b`. For mutations, use the stated gain or loss of function rather than assuming
↪ that every mutation inactivates the regulator.
- Binding to a regulatory region or naming a gene as a target does not by itself establish
↪ whether the regulator activates or represses it. Omit regulations whose sign is not
↪ established rather than guess; never output `null` or another effect label.
- Use the stated cell type and context to interpret the effect. Preserve context in supporting
↪ sentences; do not invent it. If the evidence supports opposite effects for the same gene,
↪ output one edge per effect, each with its own provenance.
~~~

### G.5 Kinase–kinase network of a signaling pathway

The blocks below belong to the instruction that generates the kinase network of Appendix E. The placeholders {pathway_name} and {target_pathway} are set to “EGFR Signaling”.

#### First query

~~~
Retrieve published passages on how the protein kinases of the human {pathway_name} pathway
↪ regulate one another after the pathway is stimulated. Which kinase phosphorylates,
↪ activates or inhibits which other kinase? Cover the receptor and its first kinases, the
↪ kinase cascades downstream of them, the kinases regulated by the effector kinases, and the
↪ feedback and crosstalk between branches. Include both biochemical evidence, such as kinase
↪ assays or site mapping, and functional evidence, where inhibiting, silencing or
↪ overexpressing one kinase changes the activity or phosphorylation of another. Report the
↪ modified residue when given and whether the regulation activates or inhibits the target
↪ kinase. Prefer evidence from human cells, include studies whose organism is unspecified,
↪ and exclude evidence explicitly assigned to non-human organisms.
~~~

#### Scope

~~~
Reconstruct the **protein kinase network** of human signaling pathways: the protein kinases
↪ whose activity or phosphorylation changes once the pathway is stimulated, and how each of
↪ them regulates the others.
- It covers the receptor and receptor-proximal kinases, the kinase cascades and parallel
↪ branches downstream of them, the kinases regulated by the effector kinases, and the
↪ feedback and crosstalk between branches.
- Both endpoints of an edge are protein kinases. Adaptors, GTPases, lipid kinases,
↪ phosphatases, scaffolds and other non-kinase proteins are never endpoints: when a kinase
↪ regulates another kinase through them, the edge goes from the first kinase to the second.
- Nodes are protein kinases only. Never cellular phenotypes or processes (proliferation,
↪ apoptosis, migration, …), never stimuli or conditions (growth factors, stress, DNA
↪ damage, hypoxia, …), and never drugs or transcriptional targets.
~~~

#### Evidence criterion

~~~
- A sentence supports an edge from kinase A to kinase B when it states that A phosphorylates
↪ or dephosphorylates B; that A activates or inhibits B, or induces or reduces its
↪ phosphorylation, even without stating how; that inhibiting, silencing, deleting, mutating,
↪ overexpressing or activating A changes the activity or phosphorylation of B; or that A
↪ acts on B through named intermediates (for example a receptor tyrosine kinase activating
↪ RAF1 through GRB2, SOS1 and RAS).
- Both kinases must be named in the evidence. A stimulus is not a kinase: “stimulation induces
↪ the phosphorylation of B” supports no edge unless the evidence names the kinase that
↪ mediates it.
- The edge goes from the kinase that acts, or that was perturbed, to the kinase whose activity
↪ or phosphorylation changes.
- Read every passage of every block and annotate every regulation within scope that it states,
↪ not only the main one of its block. When a passage describes a chain of kinases, annotate ↪ each consecutive kinase-to-kinase step it states, and the first-to-last edge only when the ↪ passage states that relationship.
~~~

#### Effect vocabulary

~~~
Choose the option supported by the evidence:
- `up-regulates`: `entity_a` increases the activity or activating phosphorylation of
↪ `entity_b`, or decreases its inhibitory phosphorylation.
- `down-regulates`: `entity_a` decreases the activity or activating phosphorylation of
↪ `entity_b`, or increases its inhibitory phosphorylation.
For perturbation evidence, determine what the measured change means for the activity of
↪ `entity_b` before assigning the effect. If inhibiting, silencing or deleting `entity_a`
↪ decreases the activity of `entity_b`, or overexpressing or activating `entity_a` increases
↪ it, `entity_a` up-regulates `entity_b`; the opposite pattern means `entity_a`
↪ down-regulates `entity_b`. Apply this rule to phosphorylation only when the evidence
↪ establishes whether the site is activating or inhibitory. For example, if inhibiting
↪ `entity_a` decreases an inhibitory phosphorylation of `entity_b`, the evidence supports
↪ `entity_a` down-regulating `entity_b`. For mutations, use the stated gain or loss of
↪ function rather than assuming that every mutation inhibits the kinase.
Use JSON `null` when the evidence supports the regulation but not whether it increases or
↪ decreases the target’s activity. A change in phosphorylation at a site whose functional
↪ consequence is not established by the evidence supports an edge with `effect: null`, even
↪ when the direction of the phosphorylation change is known. Do not guess a sign:
↪ phosphorylation does not by itself imply activation. If the evidence supports opposite
↪ effects for the same pair, output one edge per effect, each with its own provenance.
~~~

### G.6 Canonical signaling pathway

The blocks below belong to the instruction that reconstructs the pathways of Appendix F. The placeholders {pathway_name} and {target_pathway} are set to the name of the pathway.

#### First query

~~~
Retrieve published passages that describe the molecular connections needed to reconstruct the
↪ following pathway. What is the canonical human {pathway_name} pathway, step by step?
↪ Describe its main ligand(s) and receptor(s), or its molecular entry point when it is not
↪ ligand-driven, the intracellular transducers, adaptors, second messengers and kinases that
↪ relay the signal, the terminal effectors it acts on (transcription factors, translation
↪ regulators, metabolic enzymes, cytoskeletal or apoptotic proteins), and the established
↪ negative regulators and feedback loops that switch it off. Trace each main intracellular
↪ branch from the entry point to its terminal molecular effectors, including the
↪ intermediates that connect consecutive components. Include established parallel branches
↪ even when described as non-canonical; sharing signaling components does not by itself make
↪ a branch peripheral crosstalk. For each step, state which molecule acts directly on which,
↪ through what mechanism (binding, phosphorylation, dephosphorylation, ubiquitination,
↪ cleavage, relocalization, transcriptional regulation), and whether it activates or
↪ inhibits its target. Keep to the standard, well-established relations that are fundamental
↪ to the cascade, not peripheral crosstalk, and to molecules rather than cellular outcomes.
↪ Prefer evidence from human cells; include studies whose organism is unspecified, but
↪ exclude evidence explicitly assigned to non-human organisms.
~~~

#### Scope

~~~
The pathway to reconstruct is the **canonical** human pathway: the standard, well-established
↪ relations, keeping only the edges that are fundamental to the cascade.
-It runs from the entry point (the ligand binding its receptor, or the upstream signal that
↪ activates the pathway’s core) through the intracellular transducers, adaptors, second
↪ messengers and kinases, down to the terminal effectors: transcription factors, and, where
↪ the cascade ends elsewhere, translation regulators, metabolic enzymes, cytoskeletal or
↪ apoptotic proteins.
- It includes the canonical negative regulators: the phosphatases, E3 ligases, inhibitory
↪ proteins and pseudo-substrates that the standard description of the pathway uses to switch
↪ it off. These are part of the cascade.
- Established parallel branches are in scope even when described as non-canonical. Sharing
↪ signaling components with another pathway does not by itself make a branch peripheral
↪ crosstalk.
- Nodes are molecular entities only: proteins, protein families, protein complexes and small
↪ molecules such as second messengers. Never cellular phenotypes or processes, and never
↪ stimuli or conditions.
- Out of scope: unrelated or peripheral crosstalk, interactions documented only in one cell
↪ type or disease context, interactions known only from high-throughput screens, and every
↪ interaction that is real but not needed to describe how this pathway signals.
~~~

#### Evidence criterion

~~~
- Read every passage of every block and annotate every direct interaction within scope that it
↪ states, not only the main one of its block: entry events, transducers, branches, terminal
↪ effectors and negative regulators. Never shortcut an indirect cascade into a direct edge.
- Use the mechanism and effect the evidence supports.
~~~

#### MECHANISM AND EFFECT VOCABULARIES

The extractor prompt of this instruction lists the labels of the two attributes without defining them. The mechanism is one of 16 labels: binding, phosphorylation, transcriptional regulation, relocalization, chemical modification, chemical activation, cleavage, ubiquitination, dephosphorylation, guanine nucleotide exchange factor, post transcriptional regulation, gtpase-activating protein, deacetylation, acetylation, polyubiquitination, sumoylation. The effect is one of three labels: up-regulates, down-regulates and form complex.

### G.7 Language-model judge

The block below is the full prompt of the language-model judge that compares a generated interaction with the curated pathway (Appendix F.3). The prompt calls an interaction an edge and the curated pathway the gold pathway. The placeholder {query_edge} is set to the generated interaction and {gold_pathway} to the list of the curated interactions of the pathway, each with its identifier, entities, mechanism and effect.

~~~
You are an expert biological curator trained on pathway curation standards. Your task is to
↪ judge whether a query edge has a match within a ground-truth (gold) pathway, represented
↪ as a list of edges, following the rules in this prompt exactly. The success of our project
↪ depends on your judgment, be very thoughtful.
# BIOLOGICAL CONTEXT
A pathway edge is a directed causal interaction of the form (E_a → E_b), where E_a is the
↪ upstream regulator and E_b is the downstream target. Each edge carries an id, the entities
↪ involved, mechanism, and effect.
# TASK
You are given one query edge and a full gold pathway, represented as a list of edges. Scan all
↪ edges in the gold pathway to find the best candidate match for the query edge. Apply the
↪ matching rules and emit a single JSON verdict, following the output format.
# INPUTS
- `query_edge`: a single relation record to find in the gold pathway.
- `gold_pathway`: the full list of ground-truth edges for the pathway.
Each edge has the following fields:
```json
{
“id”: “<string>“,
“entity_a”: “source entity name”, “entity_b”: “target entity name”,
“mechanism”: “mechanism label “,
“effect”: “effect label”
}
```
# MATCHING RULES
You need to perform a three sequential steps decision:
1. Entity-pair matching;
2. Effect matching;
3. Mechanism matching.
The output of the first stage is a subset of edges in the gold pathway with a FULL or PARTIAL
↪ match (detailed description below). For step (2) and (3) only use this subset of edges ↪ with FULL OR PARTIAL match. If there is none (all ENTITIES_MISMATCH), return NA for (2) ↪ and (3). Full rules below:
## Entity-pair matching
The goal is to match the pair of entities in the query edge with one pair of entities for an
↪ edge in the gold pathway. The options are: ENTITIES_MATCH; PARTIAL_ENTITIES_MATCH;
↪ ENTITIES_MISMATCH. See the rules for those options below.
### ENTITIES_MATCH
When different names or identifiers that refer to the same biological entity are treated as
↪ equivalent. This includes:
1. Gene symbol vs. protein name (e.g., EGFR / ERBB1).
2. Spelling and casing variants (e.g., p53 / TP53 / P53).
3. Species orthologues mapped to the human canonical entry. ### PARTIAL_ENTITIES_MATCH
When the predicted and gold entities differ along the “protein → protein-family” hierarchy,
↪ the entity match is PARTIAL. This applies when:
1. Prediction names a specific member (e.g., AKT1) and gold names the family (e.g., AKT
↪ family), or vice versa.
### ENTITIES_MISMATCH
This applies when:
1. If prediction and gold name different members of the same family, this is ENTITIES_MISMATCH,
↪ not PARTIAL_ENTITIES_MATCH. Examples:
- AKT1 (predicted) vs. AKT2 (gold)
- PRKCA (predicted) vs. PRKCB (gold)
2. If prediction names a protein subunit and gold names a complex, or vice versa, this is
↪ ENTITIES_MISMATCH, not PARTIAL_ENTITIES_MATCH. A protein and a complex it belongs to are
↪ biologically related but are not generally functionally interchangeable. Example:
- MTOR (predicted) vs. mTORC1 (gold)
3. If there are no edges in the gold pathway with the entities in the query edge. There is no
↪ partial credit for a single-entity match.
4. Directionality is mandatory. A predicted edge (E_a → E_b) never matches a gold edge (E_b
↪ → E_a). Direction must be preserved exactly.
## Effect matching
Do it only if entity pair is ENTITIES_MATCH or PARTIAL_ENTITIES_MATCH, else edge attributes
↪ are judged as NA by default.
The goal is to match the effect in the query edge with the matched edge in the gold pathway. If the effect in the gold pathway is `unknown`, judge it as NA by default. Otherwise, compare
↪ the collapsed three-class effect: `up-regulates`, `down-regulates`, `form complex`. Finer ↪ subtypes (activity, quantity, expression, stabilization) collapse to these three before ↪ comparison
The options are: EFFECT_MATCH; EFFECT_MISMATCH. See the rules for those options below. ### EFFECT_MATCH
This applies when:
1. If the query edge has `down-regulates`, and the gold has `down-regulates`, or
↪ `down-regulates activity`. Same for `up-regulates`.
2. If the query edge has `form complex`, and the gold has `form complex`.
### EFFECT_MISMATCH
When the query edge has a different direction, or type (e.g., query `down-regulates` vs. gold
↪ `up-regulates`, or query `down-regulates` vs. gold `form-complex`)
## Mechanism matching
Do it only if the entity pair is ENTITIES_MATCH or PARTIAL_ENTITIES_MATCH, else the edge
↪ attributes are judged as NA by default.
The goal is to match the mechanism in the query edge with the matched edge in the gold pathway.
↪ If the mechanism in the gold pathway is `null`, judge it as NA by default. Otherwise, the ↪ options are: MECHANISM_MATCH; PARTIAL_MECHANISM_MATCH; MECHANISM_MISMATCH. See the rules ↪ for those options below.
### MECHANISM_MATCH
If the mechanism in the query and matched edge is exactly the same (e.g., `binding`,
↪ `phosphorylation`, etc.)
### PARTIAL_MECHANISM_MATCH
If the query edge has a more- or less-specific mechanism in an up/down mechanism hierarchy
↪ (e.g., gold `post-translational modification` vs. query `phosphorylation`).
### MECHANISM_MISMATCH
If different mechanism family (e.g., query `binding` vs. gold `transcriptional regulation`) # OUTPUT FORMAT
Emit exactly one JSON object with the following fields:
```json
{
“query_edge_id”: “<string>“, “matched_gold_edge_id”: “<string | null>“,
“entities_match”: “ENTITIES_MATCH | PARTIAL_ENTITIES_MATCH | ENTITIES_MISMATCH”,
“effect_match”: “EFFECT_MATCH | EFFECT_MISMATCH | NA”,
“mechanism_match”: “MECHANISM_MATCH | PARTIAL_MECHANISM_MATCH | MECHANISM_MISMATCH | NA”,
“rationale”: “<3-5 sentence justification>“
}
```
If there are multiple candidate matches in the gold pathway, emit the JSON verdict against the
↪ most reasonable one, preferring full matches on partial matches.
FIELD MEANINGS:
- `query_edge_id`: the `id` of the query edge.
- `matched_gold_edge_id`: the `id` of the best-matching gold edge, or `null` if no match was
↪ found.
- `entities_match`, `effect_match`, `mechanism_match`: the results of the matches for the
↪ three-step decision.
- `rationale`: mandatory. Explain the reasoning behind the verdict. This field is used for
↪ human validation.
Judge the following predicted edge against the gold edges provided.
<query_edge>
{query_edge}
</query_edge>
<gold_pathway>
{gold_pathway}
</gold_pathway>
Respond with a single valid JSON object following the output format above. Do not add
↪ explanatory text outside the JSON.
~~~

